# Expanding the Mouse Germline Genes Encoding Adaptive Immune Receptor Repertoire (gAIRR) Reference: Novel V(D)J, Leader, and Constant Region Alleles in 19 Inbred Strains

**DOI:** 10.64898/2026.11.30.770121

**Authors:** Audrey Pei-Hsuan Chen, Pei-Lung Chen

## Abstract

The adaptive immune receptor repertoire (AIRR) is encoded by T cell receptor (TCR) and B cell receptor (BCR) genes that recognize antigens through the process of V(D)J recombination and comprise the foundation of adaptive immunity. Reliable sequencing and annotation of the germline alleles of these genes are fundamental for any immunological research. Nevertheless, AIRR loci pose problems due to their highly repetitive and polymorphic nature, which makes them uncharacterizable via standard short-read sequencing. Thanks to the emergence of long-read genome assemblies, however, discovery of new alleles can be considered a reality. In the current research, we used the gAIRR suite for genome analysis of adaptive immune receptors in the mouse (*Mus musculus*), comparing TR and IG alleles diversity across inbred strains and identifying novel alleles.

We integrated 17 reference genomes from the Mouse Genomes Project, 8 founder strains of the Collaborative Cross, 9 commonly used inbred strains used in publications, and 1 Japanese fancy mouse (JF1/MsJ), comprising 19 strains in total, together with 3 reference assembly versions of C57BL/6J (GRCm38.p6, GRCm39, and T2T-mhaESC). The datasets used in our work were obtained mainly from two international databases: mouse genome assemblies from NCBI as the material, and mouse adaptive immune receptor alleles from IMGT as the reference. We annotated the TR and IG loci of each strain using the gAIRR-annotate (mouse) program, assigned names to new alleles using IgLabel, and created a reference database with core sequences and ±50 bp flank (with recombination signal sequences, RSS).

At the gene level, we compared the annotations of the TR locus between RefSeq (NCBI), GENCODE VM38 (=UCSC mm39), and IMGT, and found that the RefSeq and GENCODE have the same gene numbers (V 178, D 4, J 80). With IMGT as the reference to conduct the analyses at the allele level, we found a lot of novel alleles among 19 *Mus* different strains: in the 18 *Mus musculus* strains, TR loci gained 538 alleles beyond the 540 in IMGT (an increment of 99.63%), while IG loci gained 2,037 alleles beyond the 1,256 in IMGT (an increment of 162.18%). In the 1 *Mus spretus* strain, SPRET/EiJ, it was evaluated separately: because the IMGT mouse alleles are derived from *Mus musculus*, this distinct species inevitably carries more allelic differences than any *Mus musculus* strain, and it contributed a further 165 TR and 194 IG alleles found in no other strain. Besides, novel alleles were found in the L-PART1 and C-REGION regions. Moreover, more novel alleles are found in the wild-derived strains (CAST/EiJ, WSB/EiJ, PWK/PhJ, and JF1/MsJ, and above all the *Mus spretus* strain SPRET/EiJ) than in the classical inbred strains. In addition, we designed targeted probes for the V, D/J, L-PART, and C/UTR regions, which will be cross-checked against gAIRR-call results and validated by wet-lab experiments.

The developed library and reference database of mouse immune receptor alleles allow creating a detailed map of the mouse genetic immune receptor diversity of novel alleles that can help choose strains and design experiments. In the future, such a map of germline immune receptor genes (gAIRR) is intended to be combined with HLA genotypes and data on expressed immune receptor repertoire (exprAIRR) to create a new framework allowing the analysis of the links between genotype and the immune system functioning and decoding different immune receptor associated phenotypes including autoimmune diseases, susceptibility to infections, adverse drug reactions, transplantation, vaccination and prognosis and treatment of cancer.

## Introduction

### The Adaptive Immune Receptor Repertoire

#### Generation and Germline Basis of the AIRR

Adaptive immunity protects the host from an infinite array of pathogenic threats utilizing two types of clonal antigen-specific lymphocytes: B cells, which express the B cell receptor (BCR) and its secreted form, the immunoglobulin (IG) or antibody, and T cells, which express the T cell receptor (TCR). The entire population of antigen receptors that an individual possesses at a particular point in time is called the adaptive immune receptor repertoire (AIRR)^1^. AIRR is characterized by a vast diversity that is achieved somatically through the course of B and T cell differentiation via V(D)J recombination, a targeted DNA rearrangement, in which the segments of variable (V), diversity (D), and joining (J) genes are combined with the segment of constant (C) genes^2,3^. In contrast, additional junctional diversity is created due to exonuclease trimming and template-independent nucleotide at the segment boundaries.

There are two fields in which the AIRR is studied. One way involves sequencing the expressed AIRR (exprAIRR), which involves the process of sequencing the RNA or cDNA from the BCR and TCR to capture the actual functional clones that exist in the body of the individual; this is the method that has been mostly used for research on the repertoire and other applications like antigen reactivity mapping^4^. Secondly, germline AIRR (gAIRR) analysis, on the other hand, directly interrogates the genomic germline DNA sequence, identifying and counting all the alleles of the V, D, J, and C genes. Both are interdependent; the interpretation of an expressed repertoire can only happen when every rearranged read is mapped to its corresponding germline allele, but this allele set is often incomplete, particularly for non-reference haplotypes and non-human species. This study therefore focuses on the germline gene level, with the explicit goal of expanding and validating the germline allele reference for the laboratory mouse so that downstream expressed-repertoire studies rest on a sound foundation in the future.

Since each rearranged gene is formed by combining germline gene fragments, the sequence and genotype of germline V, D, J, and C genes set the limits of the possible repertoire of a given individual. Hence, germline polymorphism of such loci has a direct impact on antigen recognition, vaccine responses, autoimmune and infection susceptibility, and repertoire sequencing analysis, which all rely on proper germline allele assignment of rearranged sequences. A comprehensive and detailed catalog of germline AIRR alleles becomes a necessity^5^ for a proper analysis of the immune repertoire of both humans and model organisms. The recent population-wide studies have demonstrated that the described reference is not complete: there were hundreds of hitherto undiscovered human TCR alleles discovered in pangenome reference individuals^6^, germline diversity was found to be extensive in rhesus macaques^7^, and both variable and joining alpha-chain genes are under natural selection^8^.

#### Genomic Organization of the TR and IG Loci

The T cell Receptor (TR) consists of two chain pairs namely alpha/beta chain and gamma/delta chain, where alpha chain and gamma chain consist only of V and J segments while beta chain and delta chain consist of V, J, and D segments. The immunoglobulin (IG) consists of two heavy chains and two light chains, which are similar to each other; the heavy chain consists of V, D, and J regions, while the light chain (kappa or lambda) consists of V and J regions. Each rearranged chain also has a leader (L) region, which is further subdivided into two segments known as L-PART1 and L-PART2, to direct the new polypeptide through the secretory pathway. Moreover, downstream of the J segment lies the constant (C) region (Figure S1)^9,10^.

#### Gene Segment Composition of the Mouse TR and IG Loci

According to the IMGT/V-QUEST reference directory^11^, the TCR loci include TCRα (118 V, 55 J, 1 C), TCRβ (26 V, 2 D, 14 J, 2 C), TCRγ (7 V, 4 J, 4 C), and TCRδ (15 V, 2 D, 2 J, 1 C); the delta chain segments are physically located within the alpha locus in between the TRAV and TRAJ gene clusters. The D genes are very small in size and difficult to detect among other genes present in the genome; therefore, the presence of the recombination signals in the vicinity of the D genes consisting of 7 bp heptamer was needed for detection of novel alleles (Figure S2 (A)). There are three loci, IGK (140 V, 5 J, 1 C), IGL (12 V, 8 J, 4 C), and IGH (472 V, 52 D, 4 J, 9 C). The constant region of the IGH locus consists of five isotypes of immunoglobulins—IgM, IgD, IgG, IgE, and IgA—with IgG isotypes have several genes that generate nine distinct heavy-chain constant genes by virtue of their distinctive exon organization that consists of CH1 and hinge and CH2–CH4 and CHS and M/M1–M2 membrane exons (Figure S2 (B)). TR and IG constant genes exhibit different exon organizations that are presented^12^.

There is a difference between the structural organization of the constant regions of TR and IG which is a consistent theme in the AIRR annotations. The constant region genes of the TR have four exons where EX1 to EX4-UTR constitutes TRAC and TRDC. While the constant region genes of the beta chain have four to five exons, those of the gamma chains have three exons. The IG constant regions have their exons distributed across different isotype-specific constant regions that harbor multiple CH domains along with hinge regions and distinct membrane or secretory termini (Table S1).

### Germline Allele Discovery in the Mouse

#### The gAIRR Suite and Germline Allele Discovery

The gAIRR Suite is a computational tool, previously developed and released by our lab, designed to profile AIRR genes from genome assemblies^13^. The annotation component of this suite, gAIRR-annotate, identifies and locates the V, D, J, and C gene segments in an assembled genome in comparison to a carefully curated allele database by reporting the genes that match an existing allele and those that do not match any known alleles as candidate novel alleles. Using the gAIRR Suite on human pangenome assemblies, we discovered a large amount of previously unknown TCR germline diversity and found 335 novel human TCR alleles in 47 pangenome reference individuals, showing that even the highly studied human reference genome was far from saturation^6^. The success of the human project, along with the realization of the incompleteness and fragmentation of the mouse germline reference genome in the available databases, prompted its application to the mouse, *Mus musculus*, in this study (Figure 1).

**Figure 1.**
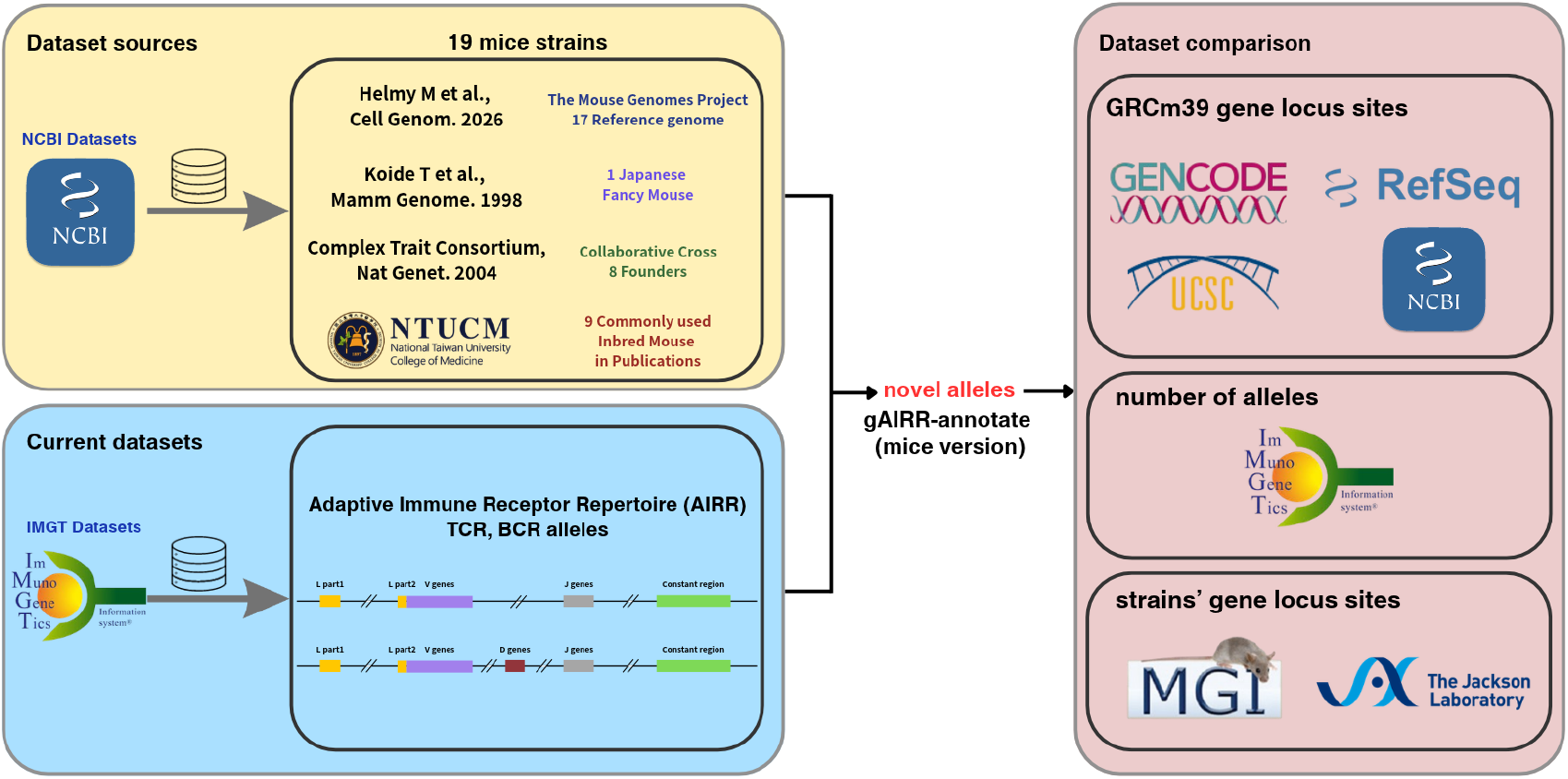
Overview of the mouse AIRR allele discovery pipeline and dataset comparison. This workflow illustrates the complete process of discovery and validation of new mouse adaptive immune receptor (AIRR) alleles, as well as the input and comparative reference datasets used. The genomic assemblies of 19 mouse strains were acquired from NCBI Datasets, consisting of 17 mouse genome references from the Mouse Genomes Project (Wellcome Sanger Institute), 1 Japanese fancy mouse from the RIKEN BioResource Research Center (RIKEN BRC), 8 Collaborative Cross founders from The Jackson Laboratory, and 9 commonly used inbred strains referenced in literature (NTUCM, National Taiwan University, College of Medicine). Simultaneously, the available IMGT AIRR annotations for the TCR and BCR loci (L-PART1, L-PART2 (Leader peptide), V, D, J, and constant region gene segments) were used as the existing reference dataset. Both input and reference datasets were run through gAIRR-annotate (mouse version) to search for unannotated alleles within each assembly, thus obtaining the dataset of novel alleles described in this study. To evaluate the reliability of these calls, the newly found alleles were validated using three different sources independently: the gene locus sites provided by GENCODE, UCSC, RefSeq and NCBI within GRCm39; the allele frequencies from IMGT (the international ImMunoGeneTics information system); and the strain-specific gene locus sites from Mouse Genome Informatics (MGI), available at The Jackson Laboratory. By comparing the data from various sources, the reliability of the alleles found using gAIRR-annotate is ensured, along with identification of more alleles that cannot be found by a single reference method.

#### Mouse Genomic Resources for Germline Allele Discovery

Given the vast increase in genetic information resources in the mouse genome^14,15^, the current research on identifying germline alleles is very appropriate. Unlike in the case where a reference allele in only one strain of mice, namely C57BL/6J is considered^16^, this research utilizes a panel of 19 different strains selected from four different sources of the mouse laboratory (Figure 2 & Table S2).

**Figure 2.**
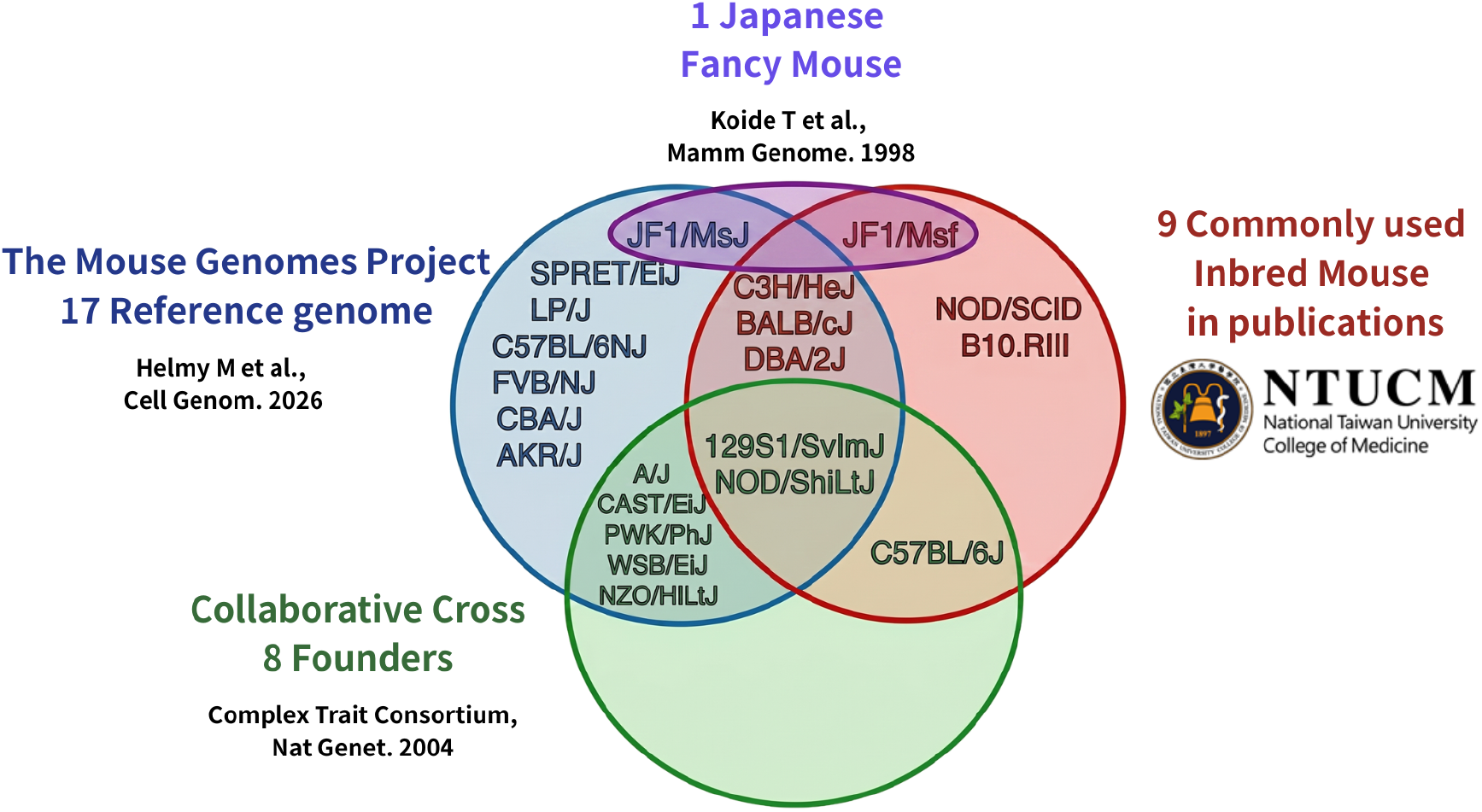
Diagram of the 19 mouse strains used in this study. The 19 mouse strains analyzed in this study were selected from four datasets: 17 Mouse Genomes Project references (Wellcome Sanger Institute), one Japanese fancy mouse from RIKEN BRC, 8 Collaborative Cross founders (The Jackson Laboratory), and 9 commonly used inbred strains from the literature (NTUCM). Overlapping regions indicate strains shared between datasets; for example, C57BL/6J appears in all datasets, 129S1/SvImJ and NOD/ShiLtJ are shared by the Sanger and Jackson datasets, and C3H/HeJ, BALB/cJ, and DBA/2J are shared by the Sanger and NTUCM datasets. JF1/Ms, a Japanese fancy mouse generated by Dr. Tsuyoshi Koide, belongs to *Mus musculus molossinus*. Because strain-name suffixes indicate the holding repository, this strain is distributed as JF1/MsJ by The Jackson Laboratory and JF1/MsF by RIKEN BRC.

Mouse genome assembly history is important background information when discussing this resource^16–20^. Sequencing of different strains led to identification of phenotypic variants and unique variations, and switching from resequencing using long or short read sequences to de novo assembly in different releases provided a higher resolution view of complex regions including AIRR loci^21,22^. Because these gene segments are amongst the most complex parts of the genome with many highly similar duplicate V genes, shorter D segments, and constant exons based on the isotype of the protein.

Four sources for genetic diversity in the panel. First, the Mouse Genomes Project (MGP) (Wellcome Sanger Institute) has created reference-grade assemblies of a number of laboratory and wild-derived strains; the MGP 2018 milestone resulted in 16 different laboratory mouse reference genomes^21^, and the latest assemblies offer telomere-to-telomere assemblies that allow the large and repetitive AIRR loci to be analyzed effectively^23,24^. Moreover, MGP renewed reference genomes to the latest 17 strains, JF1/MsJ was added, which was published in 2025^25^ (Table 1). Secondly, the Collaborative Cross (The Jackson Laboratory) is a large set of recombinant-inbred strains made from 8 founder strains of mice selected to maximize genetic variation using classic inbred strains and three wild-derived strains^26^ (Table 2). The third, 9 commonly used inbred strains were chosen based on their frequency in IMGT and NCBI scientific literatures, and were collected by NTUCM (National Taiwan University College of Medicine) (Table 3). The frequency in IMGT is the most used strains in validating TR and IG alleles^27^ (Tables S3 and S4). Another unique strain is JF1/Ms, which was developed by Dr. Tsuyoshi Koide through breeding of a wild-derived inbred strain from a Japanese fancy mouse with the traditional piebald allele, belonging to the *Mus musculus molossinus* species and is kept as distinct sublines such as JF1/MsJ at The Jackson Laboratory and JF1/Msf at RIKEN BioResource Research Center^28^ (Table 4).

**Table 1.** Assemblies of genomes from 17 mouse genomes project references (Wellcome Sanger Institute) used to find novel alleles.

| **Strain** | **Abbrev.** | **Assembly (version)** | **Species** | **Subspecies** |
|---|---|---|---|---|
| **SPRET/EiJ** | **SPRET** | GCA_001624865.1 | *Mus spretus* |  |
| **WSB/EiJ** | **WSB** | GCA_001624835.1 | *Mus musculus* | domesticus |
| **PWK/PhJ** | **PWK** | GCA_001624775.1 | *Mus musculus* | musculus |
| **CAST/EiJ** | **CAST** | GCA_001624445.1 | *Mus musculus* | castaneus |
| **JF1/MsJ** | **JF1** | GCA_921999095.2 | *Mus musculus* | molossinus |
| **C3H/HeJ** | **C3H** | GCA_001632575.1 | *Mus musculus* |  |
| **BALB/cJ** | **BALB/c** | GCA_001632525.1 | *Mus musculus* |  |
| **LP/J** | **LP** | GCA_001632615.1 | *Mus musculus* |  |
| **C57BL/6NJ** | **B6NJ** | GCA_001632555.1 | *Mus musculus* |  |
| **NZO/HiLtJ** | **NZO** | GCA_001624745.1 | *Mus musculus* |  |
| **NOD/ShiLtJ** | **NOD** | GCA_001624675.1 | *Mus musculus* |  |
| **FVB/NJ** | **FVB** | GCA_001624535.1 | *Mus musculus* |  |
| **DBA/2J** | **DBA** | GCA_001624505.1 | *Mus musculus* |  |
| **CBA/J** | **CBA** | GCA_001624475.1 | *Mus musculus* |  |
| **AKR/J** | **AKR** | GCA_001624295.1 | *Mus musculus* |  |
| **A/J** | **A** | GCA_001624215.1 | *Mus musculus* |  |
| **129S1/SvImJ** | **129S1** | GCA_001624185.1 | *Mus musculus* |  |

The table lists its abbreviation, the GenBank assembly accession number and version, and the species and subspecies designation. Assemblies were retrieved from the NCBI GenBank assembly database (accession numbers beginning with GCA). Most strains are derived from *Mus musculus*, with SPRET/EiJ representing *Mus spretus*; subspecies designations (e.g., *domesticus*, *musculus*, *castaneus*, *molossinus*) are indicated where available.

**Table 2.** Assemblies of genomes from 8 Collaborative Cross founders (The Jackson Laboratory) used to find novel alleles.

| **Strain** | **Abbrev.** | **Assembly (version)** | **Species** | **Subspecies** |
|---|---|---|---|---|
| **WSB/EiJ** | **WSB** | GCA_029233295.1 | *Mus musculus* | domesticus |
| **PWK/PhJ** | **PWK** | GCA_029233695.1 | *Mus musculus* | musculus |
| **CAST/EiJ** | **CAST** | GCA_029237265.1 | *Mus musculus* | castaneus |
| **\*C57BL/6J** | **B6J** | (C57BL/6NJ)GCA_029237415.1 | *Mus musculus* |  |
| **NZO/HiLtJ** | **NZO** | GCA_029233705.1 | *Mus musculus* |  |
| **NOD/ShiLtJ** | **NOD** | GCA_029234005.1 | *Mus musculus* |  |
| **A/J** | **A** | GCA_029255665.1 | *Mus musculus* |  |
| **129S1/SvImJ** | **129S1** | GCA_029255695.1 | *Mus musculus* |  |

\*The results presented here are preliminary estimates obtained using C57BL/6NJ (from Diverse Mouse Genomic Sequencing by The Jackson Laboratory for Genomic Medicine) as a surrogate strain, pending the data for C57BL/6J.
Assembly sequences of genomes for the eight founder strains of the Collaborative Cross (The Jackson Laboratory) that were utilized for finding novel TR and IG alleles. For each strain, the table displays the abbreviations, the GenBank accession number and version of the genome sequence assembly, and the name of the species and its subspecies. Genome sequences assemblies were taken from the GenBank assembly database hosted by the NCBI (accession numbers starting with GCA). All strains are descended from Mus musculus, subspecies designation (domesticus, musculus, castaneus) is provided when possible.

**Table 3.** Assemblies of genomes from 9 commonly used (widely used) mouse inbred strains (NTUCM (College of Medicine, National Taiwan University)) used to find novel alleles.

| **Strain** | **Abbrev.** | **Assembly (version)** | **Scaffolds** |
|---|---|---|---|
| **C57BL/6J** | **B6** | GCA_052575535.1 | 38 |
| **BALB/cJ** | **BALB/c** | GCA_921997145.2 | 209 |
| **129S1/SvImJ** | **129S1** | GCA_052575565.1 | 37 |
| **NOD/SCID** | **NOD** | GCA_031763685.1 | 281 |
| **NOD/ShiLtJ** | **NOD** | GCA_921998325.2 | 167 |
| **DBA/2J** | **DBA** | GCA_921998315.2 | 351 |
| **B10.RIII** | **B10** | GCA_030265425.1 | 41 |
| **C3H/HeJ** | **C3H/He** | GCA_921997125.2 | 170 |
| **\*JF1/Msf** | **JF1** | (JF1/MsJ) GCA_921999095.2 | 1398 |

\*The results presented here are preliminary estimates obtained using JF1/MsJ (from Mouse Genomes Project by EMBL-EBI/Wellcome Sanger Institute) as a surrogate strain, pending the data for JF1/Msf.
Assembly of the nine most frequently employed inbred strains of mice, which were prepared by our laboratory (College of Medicine, National Taiwan University), was performed to detect new alleles of TR and IG loci. These nine inbred strains have been chosen as representative based on their frequency of use in experiments reported in the scientific literature. The table presents an abbreviation of each strain, its GenBank assembly accession and version number, and a total number of scaffolds in the genome assembly. All genome assemblies were downloaded from the NCBI GenBank assembly database (by accession number starting with GCA).

**Table 4.**
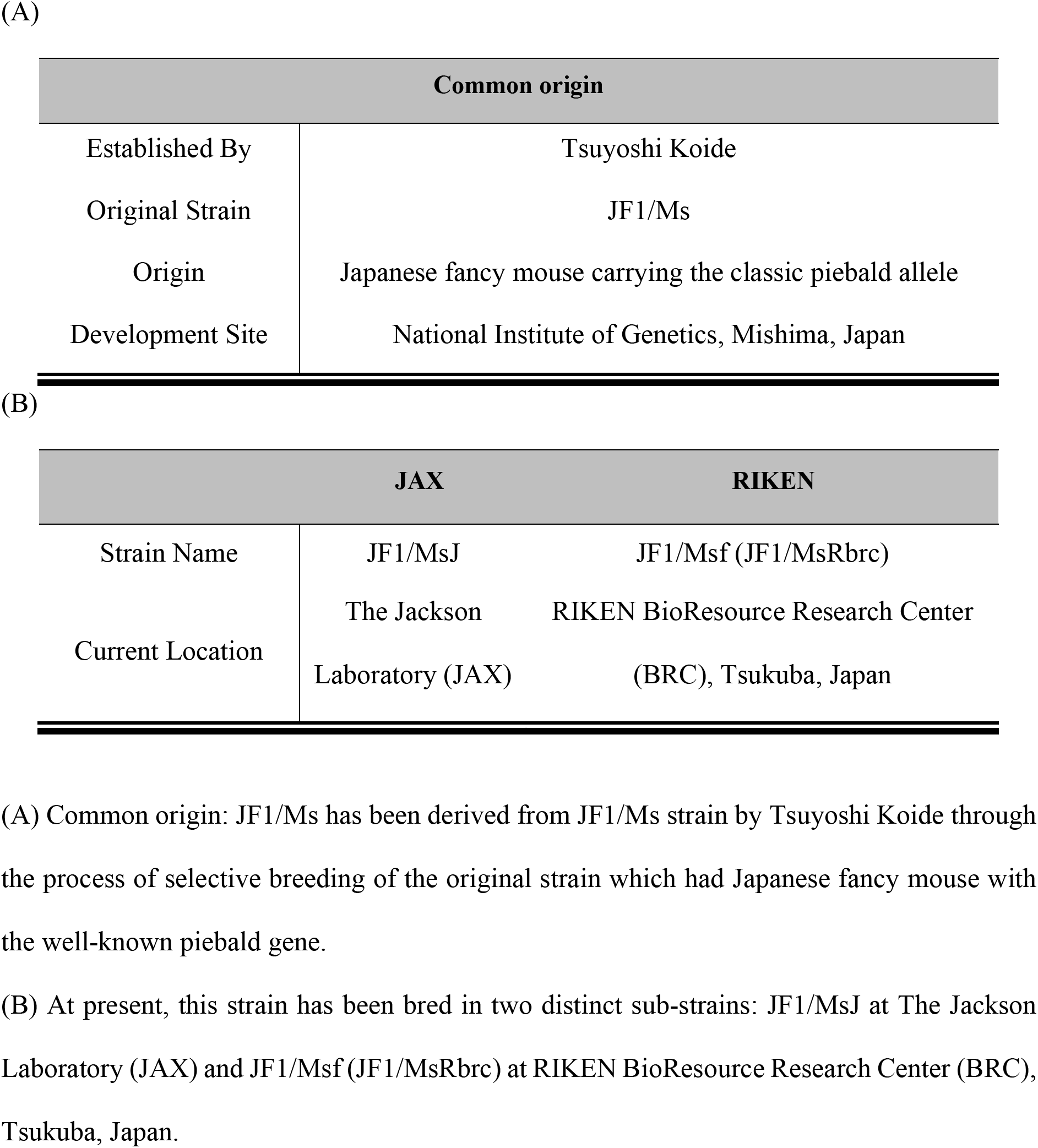
Summarization of the origins and the two laboratories housing JF1/Ms mice.

| (A) |  |  |
| **Common origin** |  |  |
|---|---|---|
| Established By | Tsuyoshi Koide |  |
| Original Strain | JF1/Ms |  |
| Origin | Japanese fancy mouse carrying the classic piebald allele |  |
| Development Site | National Institute of Genetics, Mishima, Japan |  |
| (B) |  |  |
|  | **JAX** | **RIKEN** |
| Strain Name | JF1/MsJ | JF1/Msf (JF1/MsRbrc) |
| Current Location | The Jackson Laboratory (JAX) | RIKEN BioResource Research Center (BRC), Tsukuba, Japan |

(A) Common origin: JF1/Ms has been derived from JF1/Ms strain by Tsuyoshi Koide through the process of selective breeding of the original strain which had Japanese fancy mouse with the well-known piebald gene.
(B) At present, this strain has been bred in two distinct sub-strains: JF1/MsJ at The Jackson Laboratory (JAX) and JF1/Msf (JF1/MsRbrc) at RIKEN BioResource Research Center (BRC), Tsukuba, Japan.

#### IMGT and Reference Annotation Databases

Proper annotation is contingent on the database of references against which the genome sequences are aligned. IMGT offers definitive, curated sets of germline genes and alleles of IG and TR genes of different species, along with IMGT/GENE-DB^29^ reference sequences for alleles and IMGT/V-QUEST tool for delineation of CDRs^11,30–32^. The selected collections are supplemented by important genomic sequences and annotation databases such as NCBI Datasets^33–37^, UCSC Genome Browser^38–44^, GENCODE^45–47^ and RefSeq Gene annotation initiatives^48–51^, and Mouse Genome Informatics (MGI)^52–54^. A problem in practice is that there is substantial variability in the content curated for the germline of strains, and also the annotation of the genes at the mouse TR and IG loci is variable between RefSeq, UCSC, GENCODE, MGI, and IMGT.

One persistent practical problem with this comparison is that various databases use different criteria for defining the limits and reliability of a V, D, or J gene and its alleles and for annotating the leader and constant regions. The IMGT standardization with ranking one, two, and three stars in IMGT/GeneTables was created specifically for this purpose^12,27^. There are now efforts to curate not only existing data but also those that will come from an inferred germline set and build databases that can absorb population-level discoveries^55,56^. All 19 strains in this research were thus a conscious decision that enabled the novel alleles described herein to be designated, compared, and ultimately submitted to reference databases in a standardized manner in the future.

### Research Aim

#### Extending the gAIRR Framework to the Mouse

Mice are the major model organisms in immunology^57^ but their germline AIRR reference database is noticeably more incomplete compared to the human one and existing annotations are scattered over several databases that do not corroborate one another. However, most studies on mouse repertoires make the underlying assumption that the reference database of C57BL/6J mice contains all the necessary germline genes, although the heavy chain repertoires of mice have been shown to be germline-driven and very diverse in different inbred strains^58^. Thus, the initial goal of the current project was to adapt the gAIRR Suite, which has been developed and validated on human germline data^13^, to mouse genome assemblies. To achieve this goal, it was necessary to rebuild the reference material for *Mus musculus* and reconcile the gene definitions offered by IMGT, NCBI, UCSC, GENCODE, and MGI, and develop an adaptation of the annotation pipeline to enable the use of gAIRR-annotate in mouse (Figure 1).

#### Cataloguing Novel AIRR Alleles across 19 Mouse Strains

The second objective is to implement this revised framework for the generation of a comprehensive, genome-wide compendium of novel germline AIRR alleles in 19 strains of mice that include the Mouse Genome Project references, the Collaborative Cross founders, 9 commonly used inbred strains collected by NTUCM, and JF1 Japanese fancy mouse strains (Figure 2). The specific objectives are to enumerate novel V, D, and J alleles, to characterize novel alleles (Figures 1, 3–12, S3–S6, and S11–S14) of the leader (L-PART1) and constant (C-REGION) gene segments at exon resolution, and to contrast the allelic variation between strains and the two receptors (Figures 1, 13, S7–S10, and S15–S22). By comparing these strains to one another on the basis of a common reference system, this research hopes to quantify the germline diversity that is underappreciated by using a single reference, to detect recurrent novel alleles that appear in multiple strains, and to understand the pattern of strain-specific diversity in light of their subspecific background in the laboratory mouse.

#### Multi-Source Validation and Probe Design for Wet-Lab Confirmation

Thirdly, it is necessary to ensure the accuracy and experimental usability of the catalogue. As the catalogue contains candidate novel alleles that are found based on the genome assembly, each call should be confirmed using multiple data sources—gene locus annotation of GENCODE, UCSC, RefSeq, and NCBI on GRCm39; allele frequency data of IMGT; and strain-specific gene locus data of MGI—which will make it possible to confirm the reliability of all novel alleles and to retrieve the information about alleles that may not be available in any reference genome (Figure 1). Next, representative leader and constant region alleles need to be confirmed at the sequence level compared to GRCm39 (Figure S23), and the target region, including leader peptides, should be chosen (Figure 13) to advance to probe design and wet lab testing (Figure S24).

## Results

### Establishing the Mouse AIRR Discovery Framework

#### A Multi-Source Framework for Mouse AIRR Allele Discovery

In our study, we used gAIRR-annotate as a multi-source pipeline^13^ for the identification and validation of novel mouse AIRR alleles (Figure 1). The genomic assembly of 19 different mouse strains consisting of 17 Mouse Genomes Project reference strains (from the Wellcome Sanger Institute), one Japanese fancy mouse strain (RIKEN BRC), 8 Collaborative Cross founder strains (The Jackson Laboratory), and 9 commonly used inbred mouse strains (NTUCM) were downloaded from NCBI Datasets and analyzed using gAIRR-annotate in terms of IMGT TCR and BCR annotations (L-PART1, L-PART2, V, D, J, and constant region segments). Next, the calls for novel alleles were validated based on three independent sources: the gene locus sites available from GENCODE, UCSC, RefSeq, and NCBI on the GRCm39; allele frequencies from IMGT; and strain-specific gene loci from MGI. Some of the strains are present in more than one dataset; hence, we explicitly accounted for the overlap: C57BL/6J is available in all four datasets, whereas 129S1/SvImJ, NOD/ShiLtJ, C3H/HeJ, BALB/cJ, and DBA/2J are present in more than one dataset (Figure 2).

#### Reference-Genome Baseline Reveals Diversity on Alternate Contigs

Annotation of the three reference assemblies of the C57BL/6J mouse contributed to establishing a baseline and gave a structural insight (Figure 14). One novel allele of TCRJ, TRAJ26*01 (n:1), was seen in the GRCm38.p6 genome assembly and was not found in the primary assembly of C57BL/6J (CM000997.2), but in the alternate locus contig GL456019.1 from 129S1/SvImJ. Similarly, in the case of BCRV alleles, the novel BCRD allele *IGHD3-2*01 (n:1)*, which was located at the alternate locus contig GL456017.2 (129S1/SvImJ) and not at the primary assembly, was also discovered. Similarly, among the novel BCRV alleles discovered in GRCm38.p6 assembly, one was found at the primary locus contig of C57BL/6J (*IGKV2-137*01*) while the other five were at the alternate locus contig of 129S1/SvImJ. As shown above, the results show that there are alleles that have been missed due to their being on alternate locus contigs belonging to other strains, which explains why focusing solely on the primary assembly will always underestimate germline variation.

### Genome-Wide Novel Allele Discovery across 19 Strains

#### Genome-Wide Discovery of Novel TR and IG VDJ Alleles

Using the workflow on the panel of 19 strains uncovered a rich landscape of previously unknown germline diversity (Figure 3). Novel V(D)J alleles were found in all strains, but their per-strain numbers varied more than an order of magnitude. For the reference assembly C57BL/6J strains (GRCm38.p6, GRCm39, and T2T_mhaESC_v1.0), which served as the basis of reference and IMGT allele set, only few novel alleles were detected. In contrast, the largest number of new alleles was obtained from the strain SPRET/EiJ, which is the only strain of the *Mus spretus* species and hence the most diverged one, followed by wild strains CAST/EiJ (*M. m. castaneus*), PWK/PhJ (*M. m. musculus*), WSB/EiJ (*M. m. domesticus*), and JF1/MsJ (*M. m. molossinus*)^59^. Since the IMGT mouse reference alleles are derived from *Mus musculus*, SPRET/EiJ, as a separate species, is expected to differ from them at more sites than any of the other 18 *Mus musculus* strains. For the IG loci, the novel alleles were mostly of IGV type, and the strain that had the largest number of such alleles was CAST/EiJ. Gene-type heatmaps revealed that most of the novel TR alleles belong to the TRAV, TRBV, and TRAJ types, whereas the most of the novel IG alleles belonged to IGHV and IGKV genes, and the largest number of such alleles was observed in SPRET/EiJ, DBA/2J, JF1/MsJ, and CAST/EiJ (TR loci), and CAST/EiJ, PWK/PhJ, SPRET/EiJ, and NZO/HiLtJ (IG loci).

**Figure 3.**
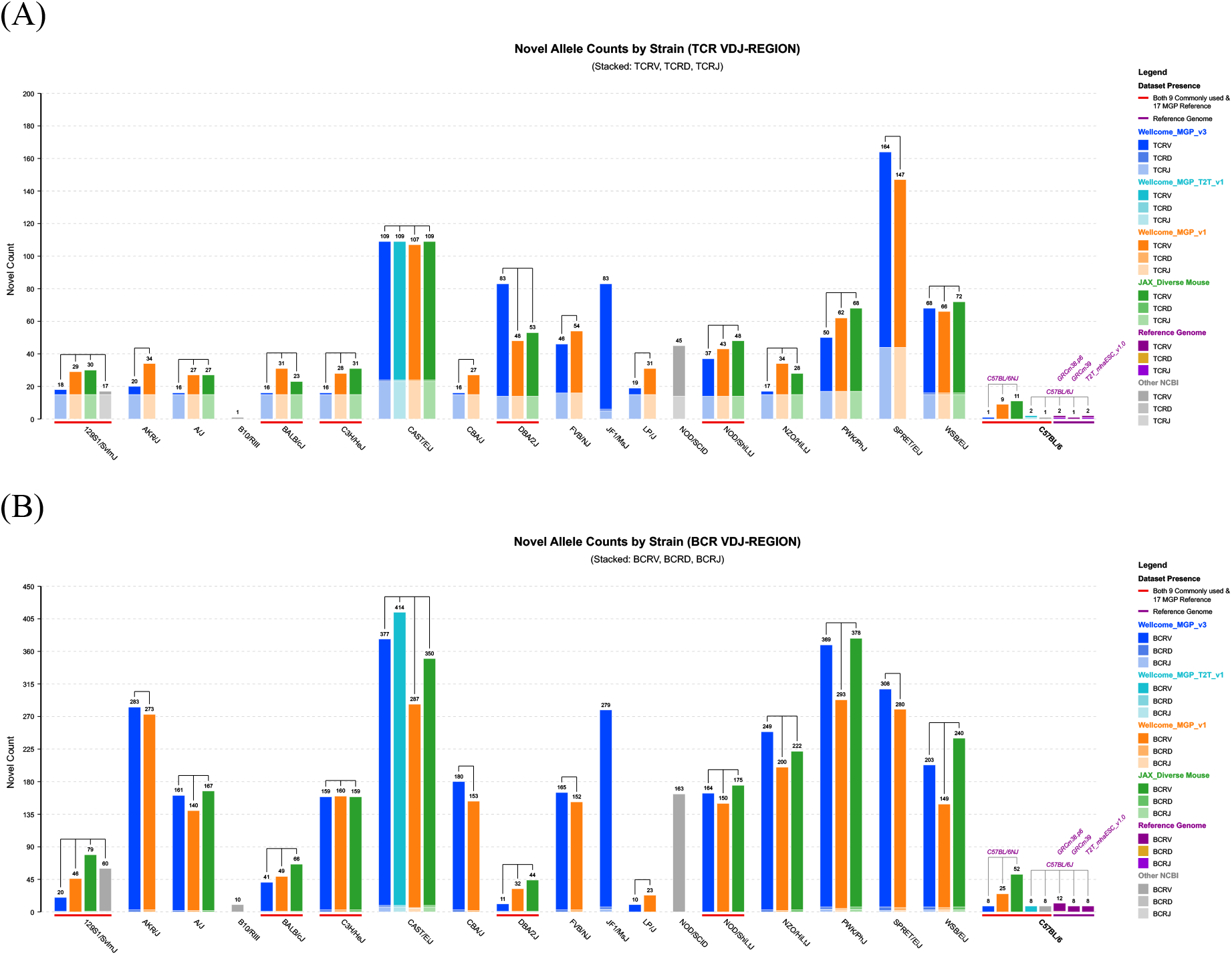
Novel allele counts in mouse strains for TR and IG VDJ regions. (A) Staggered bar plot showing the number of novel TCR alleles found for each strain separated into classes of genes (TCRV, TCRD, and TCRJ). The strains are color coded according to the data source used: the eight common inbred strains (red, orange, and pink), the sixteen reference strains (blue, green, and teal), the three C57BL/6J reference assemblies (purple, yellow, and light purple), and other NCBI data sets (gray); the strains shared by both the common and reference strains are circled in purple. The C57BL/6J reference assemblies (GRCm38.p6, GRCm39, and T2T_mhaESC_v1.0) have very few novel alleles while SPRET/EiJ, the only strain of the species Mus spretus which is distinct from the *Mus musculus* species, has the highest number of novel alleles. Furthermore, the four strains derived from the wild species *Mus musculus* (CAST/EiJ (*M. m. castaneus*), PWK/PhJ (*M. m. musculus*), WSB/EiJ (*M. m. domesticus*), and JF1/MsJ (*M. m. molossinus*) also have high numbers of novel alleles. (B) Novel BCR alleles per strain (BCRV, BCRD, and BCRJ), colored the same as before. The novel BCR alleles found in all the strains analyzed are mainly BCRV, while the strain which has the highest number of novel BCR alleles is CAST/EiJ. Similar to the TCR locus, strains having the highest number of novel BCR alleles are SPRET/EiJ along with CAST/EiJ, PWK/PhJ, WSB/EiJ, and JF1/MsJ.

Cumulatively, these findings had a great impact on the reference (Figure 4). Because SPRET/EiJ belongs to *Mus spretus*, a species distinct from the *Mus musculus* from which the IMGT mouse alleles are derived, alleles found only in SPRET/EiJ were excluded from these totals, which therefore represent the 18 *Mus musculus* strains. With respect to TR loci, the total number of novel alleles discovered was 538 (492 V, 1 D, 45 J), thereby increasing the IMGT number from 540 to 1,078, which is a 99.63% increase. A single novel allele was found for D, given that it is an extremely short sequence. With respect to IG loci, the total number of novel alleles discovered was 2,037 (2,013 V, 12 D, 12 J), thereby increasing the IMGT count from 1,256 to 3,293, a 162.18% increase, most of them resulting from highly variable immunoglobulin V genes. SPRET/EiJ alone contributed a further 165 TR (127 V, 0 D, 38 J) and 194 IG (190 V, 3 D, 1 J) novel alleles not observed in any *Mus musculus* strain.

**Figure 4.**
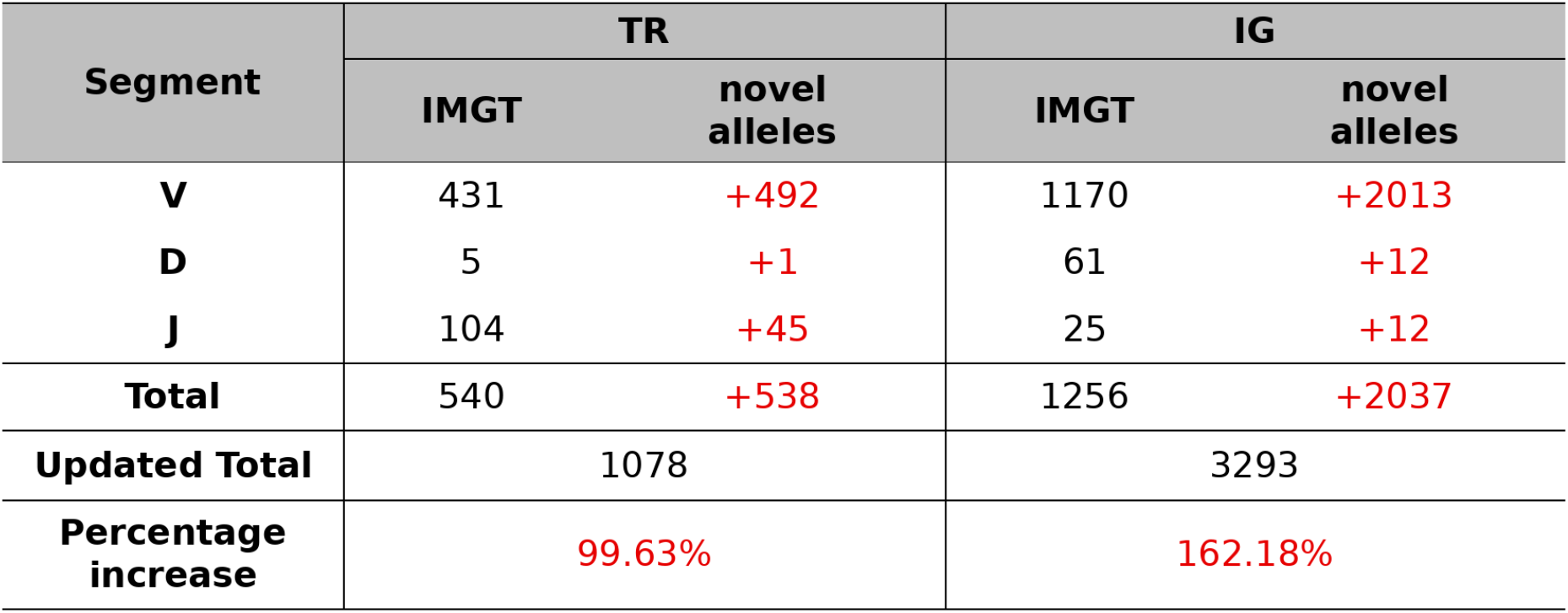
VDJ novel allele counts identified in this study compared to existing IMGT annotations for the TR and IG loci. Novel alleles identified in the study for the 18 *Mus musculus* strains (alleles found only in the *Mus spretus* strain SPRET/EiJ excluded) substantially increased the current IMGT reference allele count for the mouse genome. For the TR loci, a total of 538 novel alleles were identified (492V, 1D, 45J), increasing the current IMGT allele count from 540 to 1,078 alleles—a 99.63% increase. The majority of the novel alleles were from the V segment, with only a single novel allele from the D segment. This is due to the extremely short length of the D segment. For the IG loci, a total of 2,037 novel alleles were identified (2,013V, 12D, 12J), increasing the current IMGT allele count from 1,256 to 3,293 alleles—a 162.18% increase. The majority of the novel alleles were from the V segment for the IG loci, similar to the TR loci. This is due to the high sequence variability of the immunoglobulin V genes in the mouse genome. The results of the study show that the current IMGT annotations substantially underestimate the allelic variation of the mouse genome for the adaptive immune receptor loci.

However, the per-strain distribution of this diversity was highly influenced by data sources and ancestry (Figures 3 and 6, Tables S5 and S6). Color-coding strains based on their data sources, namely the commonly used inbred strains, the reference strains, three C57BL/6J reference assemblies, and other NCBI data sets made it evident that the reference assembly strains were at the lower end of the distribution, while the wild-derived strains had a unique high-diversity strain distribution. In the case of TR loci, both the TRAV and TRBV gene families were dominant contributors to the number of novel alleles in every strain, followed by TRAJ family, which implies that per-strain distribution was mainly influenced by variable genes, and to some extent, joining genes; the short D segment contributed one novel allele alone. The situation with the IG loci was similar, where IGHV and IGKV collectively constituted almost all the novel alleles identified, while IGLV made relatively smaller contributions.

**Figure 5.**
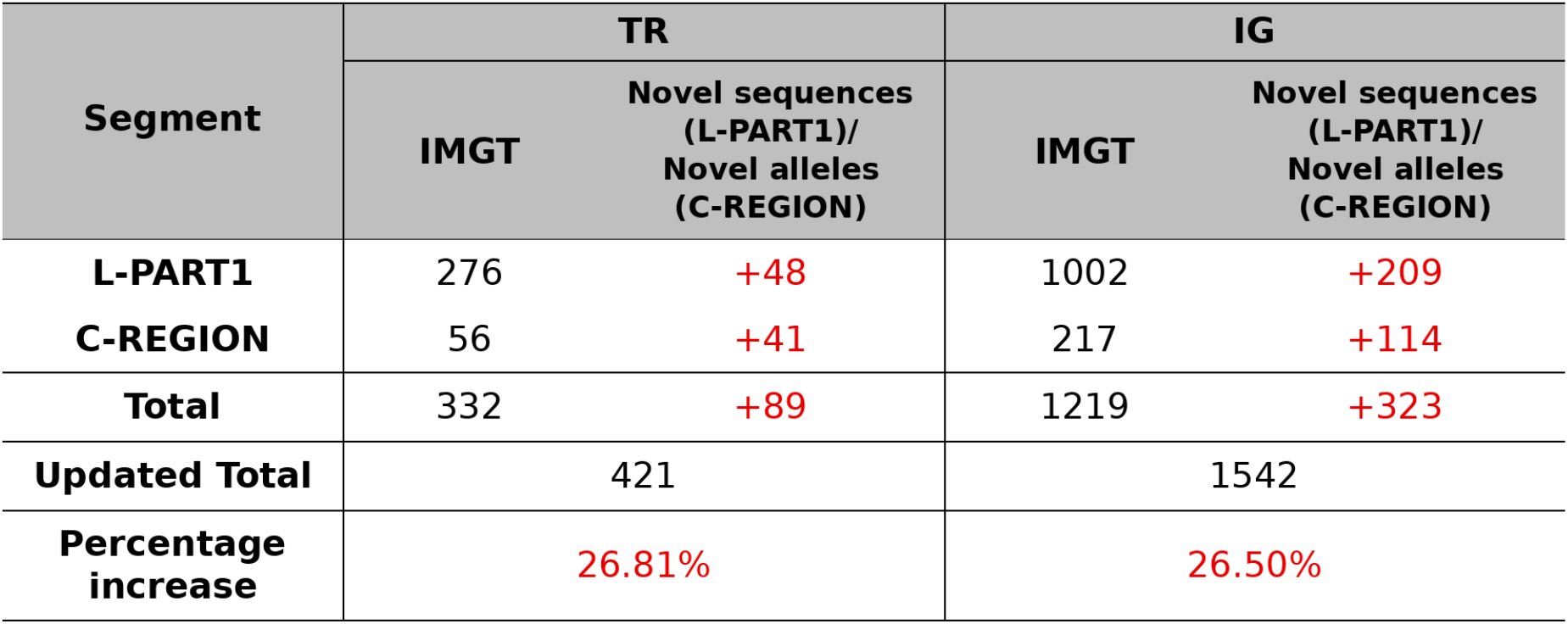
Novel sequences of L-PART1 and novel alleles of C-REGION counts identified in this study compared to existing IMGT annotations for the TR and IG loci. In addition to VDJ novel alleles discovered for the 18 *Mus musculus* strains in the study (alleles found only in the *Mus spretus* strain SPRET/EiJ excluded), novel sequences of the leader peptide (L-PART1) and novel alleles of constant region (C-REGION) segments of the adaptive immune receptor loci were added to the current IMGT reference allele list. To clarify, L-PART1 sequences were not assigned to alleles in this study. Each was compared directly with the L-PART1 sequences annotated in IMGT, and any distinct sequence without an exact match was counted as novel. C-REGION sequences, by contrast, were novel alleles. Among the TR locus sequences, 89 novel sequences (48 L-PART1 sequences and 41 C-REGION alleles) were identified. This increased the number of reference sequences from 332 sequences to 421 (increase 26.81%). Among the IG loci, increasing the total number of reference sequences from 1,219 to 1,542 (increase of 26.50%).

**Figure 6.**
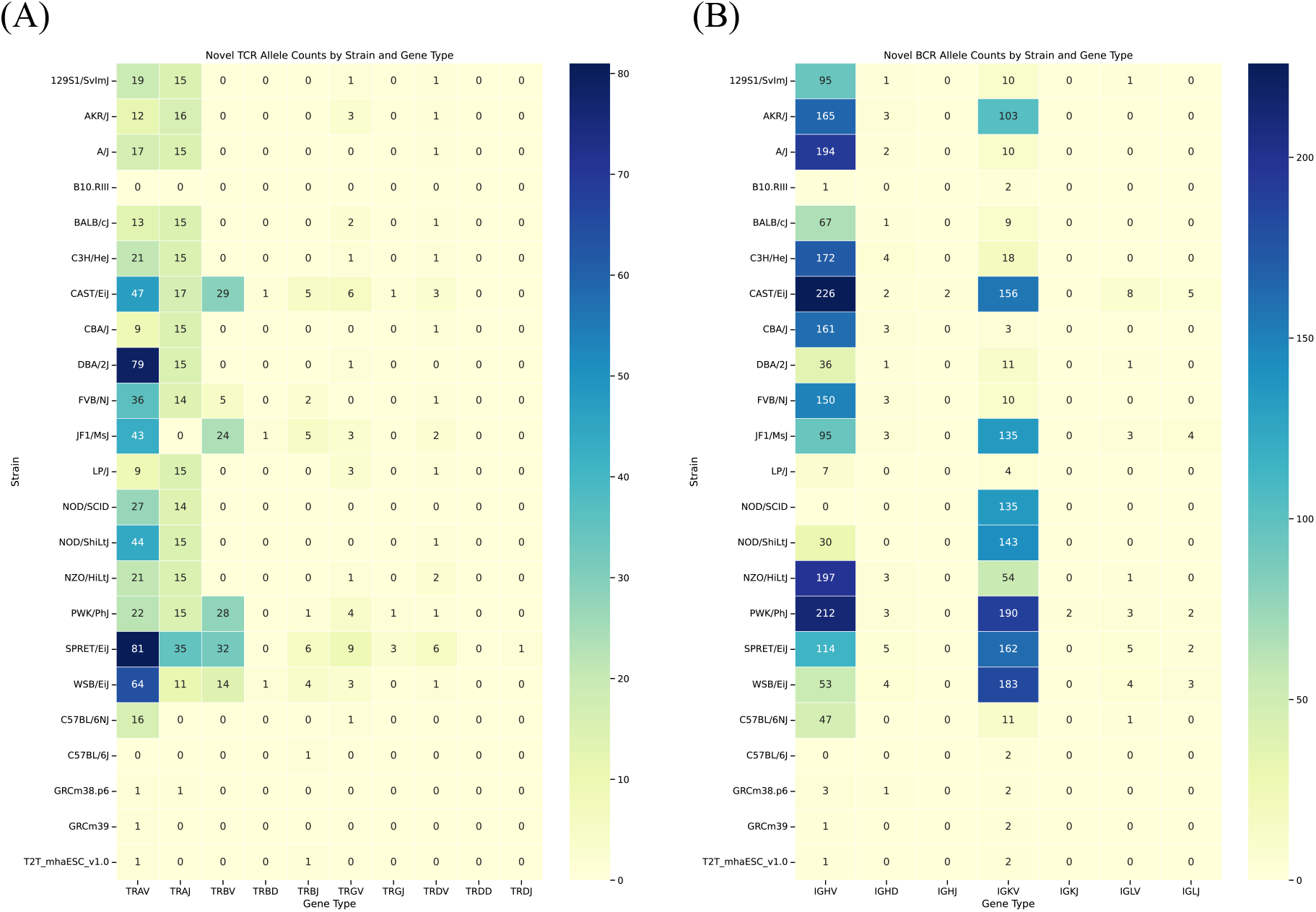
Heatmap of novel allele counts for TR and IG loci by strains and gene type. (A) Gene type-specific novel TR allele counts for 19 mouse strains (TRAV, TRAJ, TRBV, TRBD, TRBJ, TRGV, TRGJ, TRDV, TRDD, TRDJ). The most novel alleles are discovered in TRAV, TRBV, and TRAJ. Furthermore, the highest total numbers in SPRET/EiJ, DBA/2J, JF1/MsJ ,and CAST/EiJ are mostly caused by TRAV or TRBV novel alleles across every gene category. (B) Novel BCR allele counts by gene type (IGHV, IGHD, IGHJ, IGKV, IGKJ, IGLV, IGLJ) among the same strains. For the majority of strains, novel allele discovery is dominated by IGHV and IGKV. The largest counts are shown by CAST/EiJ, PWK/PhJ, SPRET/EiJ, and NZO/HiLtJ, but C57BL/6J reference assemblies once more provide few new alleles.

#### Sequence-Length Distributions Confirm Authentic Gene Segments

To confirm the fact that the identified novel alleles represent indeed fragments of the genes and not their fragments or artifacts, the length distributions of the sequences were analyzed. In the case of the TR loci, V genes (TRAV, TRBV, TRGV, TRDV) contained the longest and most variant sequences (average ∼220-285 bp) with the TRGV locus having the largest range (86-307 bp, n=26); the J genes had a narrow range of lengths (∼37-82 bp); the single novel D allele was 29 bp (Figure S3). Strain-wise analysis revealed that V alleles represented the upper part of the length distribution scale while D and J alleles grouped in short ranges, with the V-alleles being more widely distributed in CAST/EiJ and SPRET/EiJ and more narrowly distributed in reference strains (Figure S4). For the IG loci, the same trend is observed but on a larger scale: V genes contained the longest and most variant sequences (average ∼285-296 bp); IGHV alleles ranged from 105 to 357 bp (n=1,065); IGKV alleles demonstrated bimodal length distribution ranging from 123 to 868 bp (n=714); IGHD alleles were the shortest alleles (average 34 bp, 24-43 bp, n=14) (Figures S5 and S6).

#### Multi-Source Comparison and Allele-Level Validation

The comparison of novel alleles with the gene segment numbers found in databases made it clear why the multi-strain approach was needed (Figure 7). In the case of GRCm39, RefSeq (NCBI) and GENCODE VM38 (UCSC) have the same TCR gene segment numbers (178 V, 4 D, 80 J) compared to MGI (148 V, 4 D, 81 J). In terms of alleles, according to IMGT, there are 166 V, 4 D, and 75 J genes with 431 V, 5 D, and 104 J alleles. The current study provides +492 V, +1 D, and +45 J alleles. The similarity of TCR gene segment numbers across all GRCm39 annotation sources in contrast to much higher allele-level numbers shows limitations of single reference annotation.

**Figure 7.**
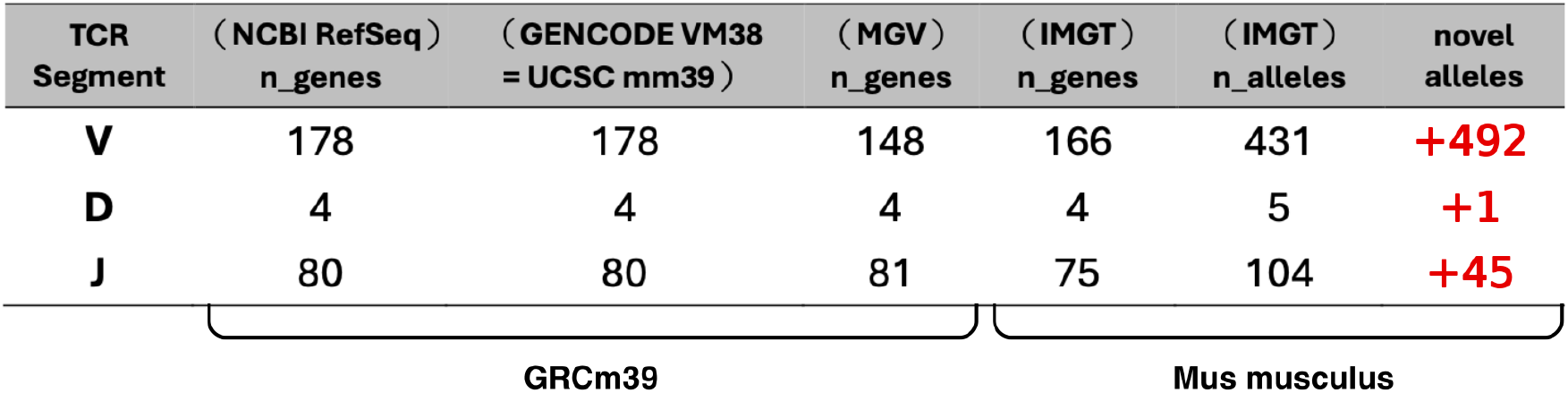
Comparison between the novel alleles revealed in this work and the mouse TCR gene segment counts available in reference databases. When the gene segment counts from various sources were compared, RefSeq (NCBI) and GENCODE VM38 (UCSC) for GRCm39 showed the same gene segment counts (178V, 4D, 80J), however Mouse Genome Informatics/Jackson Laboratory (MGV) showed somewhat lower counts of V gene segments (148V, 4D, 81J). At the Mus musculus allele level, IMGT annotates 166V, 4D, and 75J genes, corresponding to 431V, 5D, and 104J alleles. Novel alleles found in this work that add +492V, +1D, and +45J. The limits of single-reference-based annotations in capturing the entire TCR allelic repertoire are highlighted by the consistent gene counts across GRCm39 annotation sources, which contrast with the significantly larger allele-level diversity shown by multi-strain genomic research.

Alleles were validated individually at nucleotide level by IMGT/V-QUEST tool. One of the novel alleles (*new202603|TRAV3-1*03_GHP5*) was found to align with its nearest germ line allele, TRAV3-1*03, at 99.26% similarity (268/270 nt), with the substitution resolved by IMGT unique numbering throughout the framework and complementarity determining regions (Figure 8). One very interesting example is *TRAJ26* (Figure S11), which IMGT has only one allele name, *TRAJ26*01*, even though there are three different sequences, which include the reference of representative strain (C57BL/6J, IMGT000082) and two other sequences from literature (129/SvJ, AE007512; B10.D2-H2dm1, M64239) that each differ from the consensus by one nucleotide. The novel allele described above using the alternate contig GL456019.1 from the GRCm38.p6 genome assembly (129S1/SvImJ) had the exact single nucleotide difference as mentioned above, proving that the variant classified as part of *TRAJ26*01* is indeed an allele.

**Figure 8.**
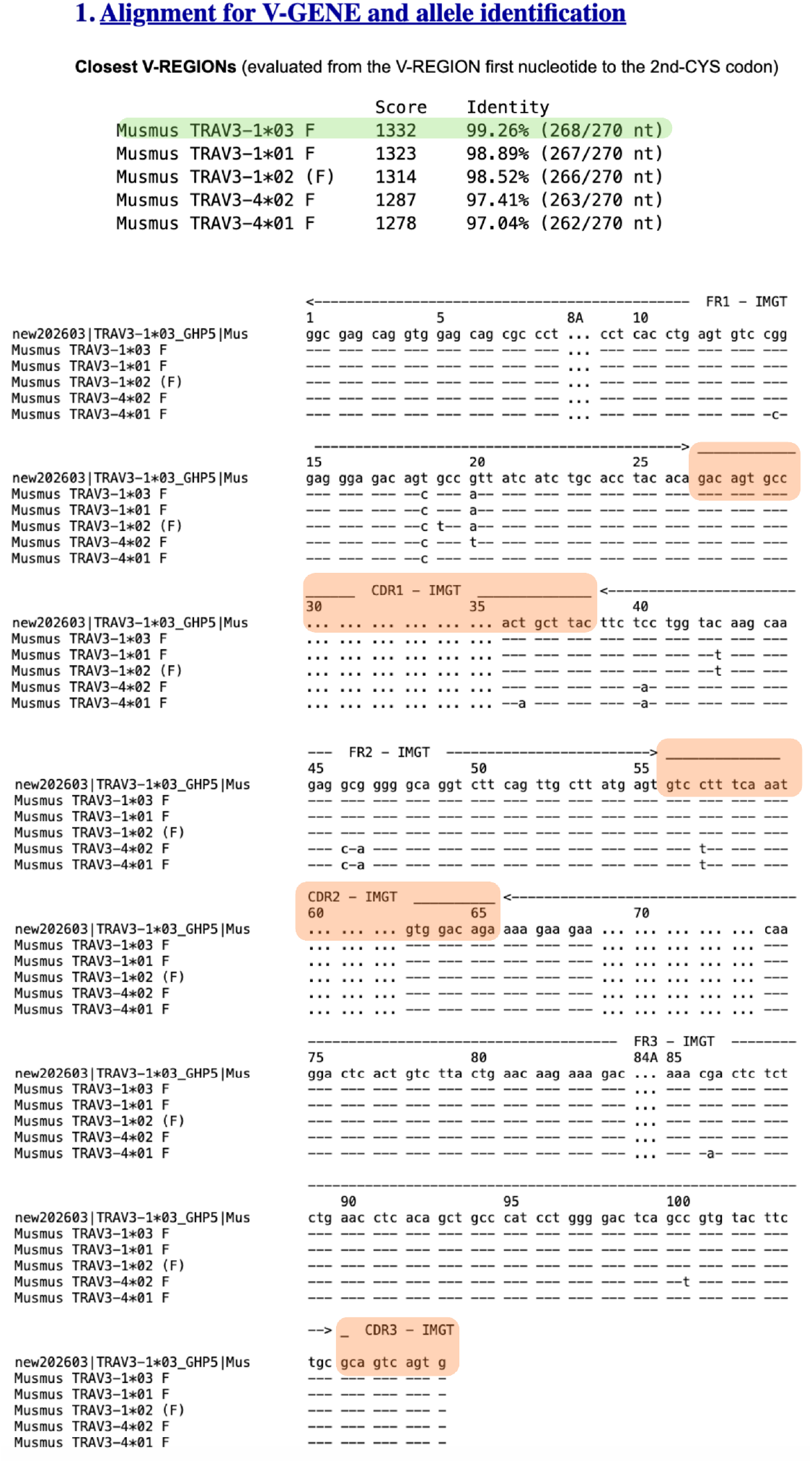
Alignment for V-GENE and allele identification of a novel TR V-REGION. IMGT alignment of a novel allele (*new202603|TRAV3-1*03_GHP5|Mus*) with respect to the most similar V-REGION(s) based on the comparison between nucleotides to the 2nd-CYS codon of the V-REGION. The most similar V-REGION(s) are sorted in descending order based on their alignment score and percent nucleotide identity (here *TRAV3-1*03 F* being the most similar at 99.26%, 268/270 nt). The sequence of the nucleotides is shown using the IMGT unique numbering along with the framework and complementarity-determining regions (FR1, CDR1, FR2, CDR2, FR3, and CDR3-IMGT). (platform: IMGT/V-Quest)

#### TRAJ34 as a Case Study of Recurrent Novel Alleles

To exemplify variation of a single gene among the different strains, the *TRAJ34* gene was analyzed for all the nine commonly used inbred strains (Figure 15). Alignment results revealed that strains B10.RIII, JF1/MsJ and C57BL/6J had *TRAJ34*02* variant of the gene as predicted by IMGT, while the remaining six strains (129S1/SvImJ, BALB/cJ, C3H/HeJ, DBA/2J, NOD/SCID, and NOD/ShiLtJ) had a novel *TRAJ34*01* allele differing from the IMGT reference by single-nucleotide substitutions at conserved positions. The presentation of the *TRAJ34* locus in the context of genes flanking the locus (*TRAJ30*-*TRAJ40*) in the B10.RIII (*TRAJ34*02*, chr14) and NOD/SCID (*TRAJ34*01/novel*, chr14_1) strains revealed that the novel allele was correctly assigned to the chromosome. This presence/absence pattern, where one allele occurs in the reference strain and another allele is present across many other strains, is what we expect from a biallelic polymorphism absent from the single-strain reference.

#### Distinguishing Gene Duplication from Assembly Fragmentation

To interpret the per strain count, we had to distinguish between real gene duplications and assembly fragmentations as they may cause an increase in the number of alleles. Two different alleles of *TRAV12D-1*03* (novel-0 and novel-1) in the CAST/EiJ strain were located on chromosome 14 (scaffold CM004007.1) at chr14:44,255,098-44,255,265 and chr14:44,262,086–44,262,253 and approximately 7 kb apart within the same TRAV gene cluster, thus confirming a true tandem gene duplication (Figure S12). On the other hand, in 129S1/SvImJ, the novel *TRAV7-5*01(n:1)* allele showed up at three locations on chromosome 14 (CM003947.1) It was observed that the sequence is not really found in three real copies but in three redundant contigs of the fragmented assembly rather than in three real genomic copies (Figure S13). In addition, the solution for these issues involved the conversion of names of chromosomes to their respective GenBank scaffold numbers along with the identification of alternate locus contigs belonging to different strains, for example, GL456026.2 (129S1/SvImJ), JH584266.1 (NOD/ShiLtJ), and JH584316.1 (CAST/Ei) so that proper interpretation of hits from scaffolds would be interpreted properly (Figure S14). The difference is very important to the accurate counting interpretation of the strain-level diversity counts.

#### Recurrent Novel Alleles Provide Cross-Strain Validation

Assigning ranks based on the numbers of strains in which they were independently found was a good validation internally, considering that it is highly improbable for an allele found in many assemblies to be erroneous (Figures 11 and 12). From the various TR gene clusters, the most widespread allelic form was *TRAJ16*01/novel-0*, which was present in 16 strains, followed by *TRAJ43*01/novel-0* in 15 strains and another six TRAJ alleles, namely *TRAJ61*01*, *TRAJ44*01*, *TRAJ35*02*, *TRAJ34*01*, *TRAJ3*01*, and *TRAJ21*01/novel-0*), each in 14 strains; the list was dominated by TRAJ (J-gene) novel alleles, with only a few V-region alleles. In the IG loci, the one with the widest distribution was *IGKV2-137*01/novel-0*, found in 18 strains, then followed by I*GKV14-118-1*01/novel-0* and *IGHD3-2*01/novel-0*, both found in 15 strains; in contrast to the TR alleles, light chain IGKV alleles were predominant in the IG loci. The presence of the same novel alleles across most strains, with the reference having the other form, proves that they are common germline alleles.

**Figure 9.**
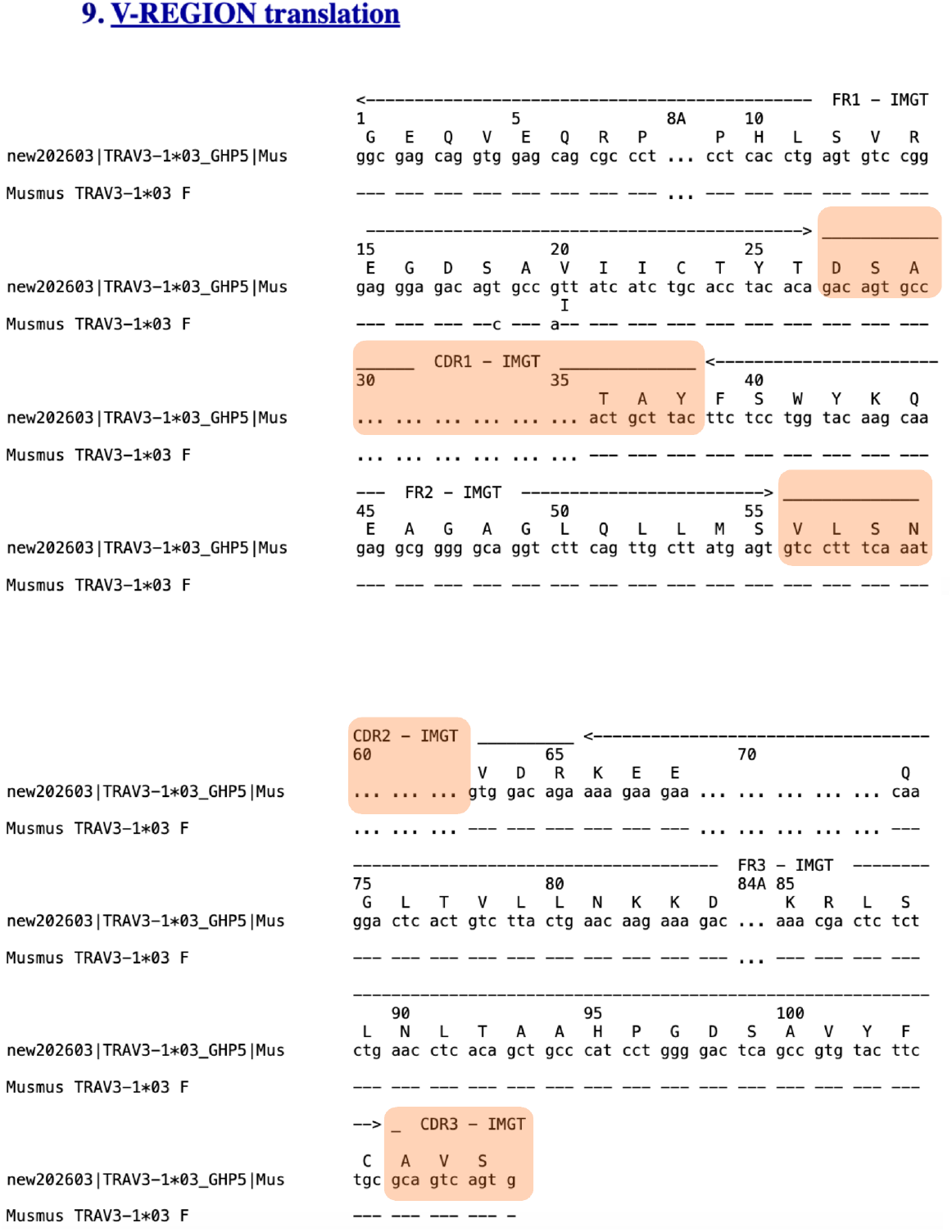
V-REGION translation of a novel TR V-REGION allele. IMGT V-REGION translation of the novel allele (new202603|TRAV3-1*03_GHP5|Mus) with respect to its nearest allele in the germline (Mus musculus TRAV3-1*03 F). The nucleotide sequence is shown based on the IMGT unique numbering system along with the translation of each codon into an amino acid residue above and divided into the framework and complementarity-determining regions (FR1, CDR1, FR2, CDR2, FR3, and CDR3-IMGT). (platform: IMGT/V-Quest)

**Figure 10.**
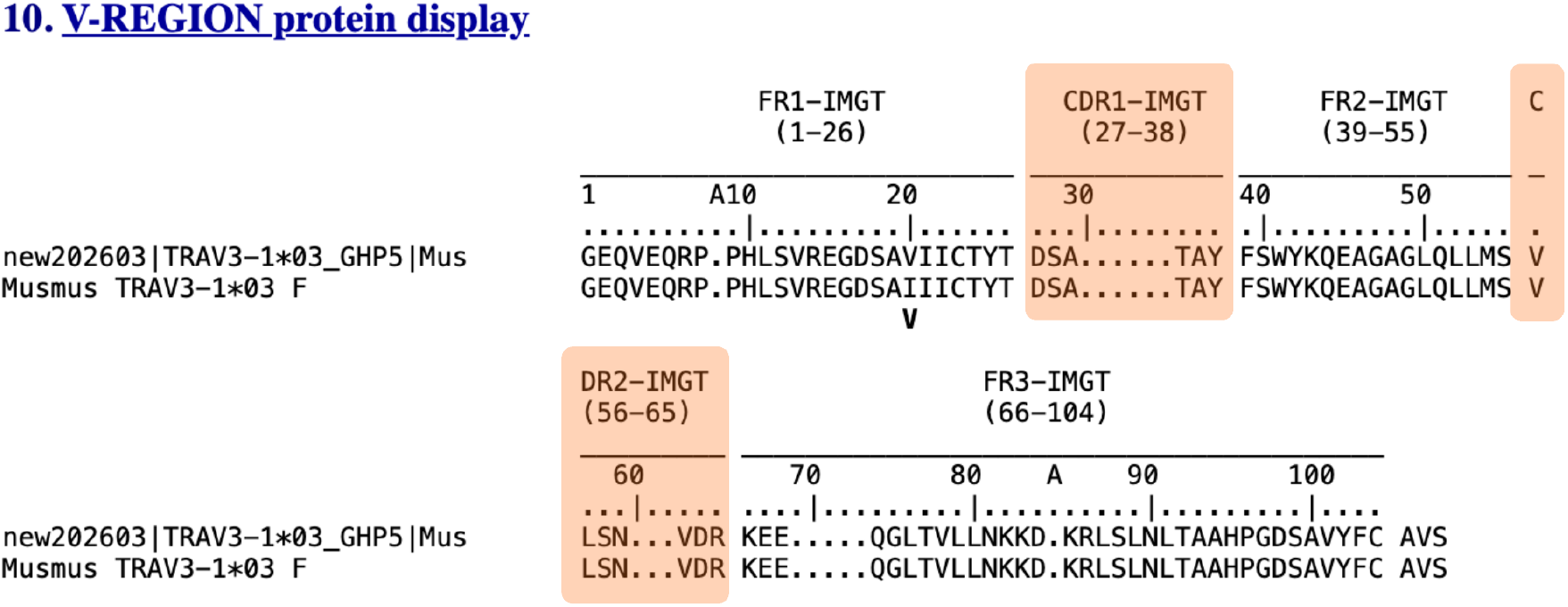
V-REGION protein display of a novel TR V-REGION allele. IMGT V-REGION protein sequence of the novel allele (new202603|TRAV3-1*03_GHP5|Mus) aligned against its most similar germline allele (Musmus TRAV3-1*03 F). The amino acid sequence is presented based on the IMGT unique numbering scheme, divided into framework and complementarity-determining regions (FR1-IMGT [1–26], CDR1-IMGT [27–38], FR2-IMGT [39–55], CDR2-IMGT [56–65] and FR3-IMGT [66–104]). (platform: IMGT/V-Quest)

**Figure 11.**
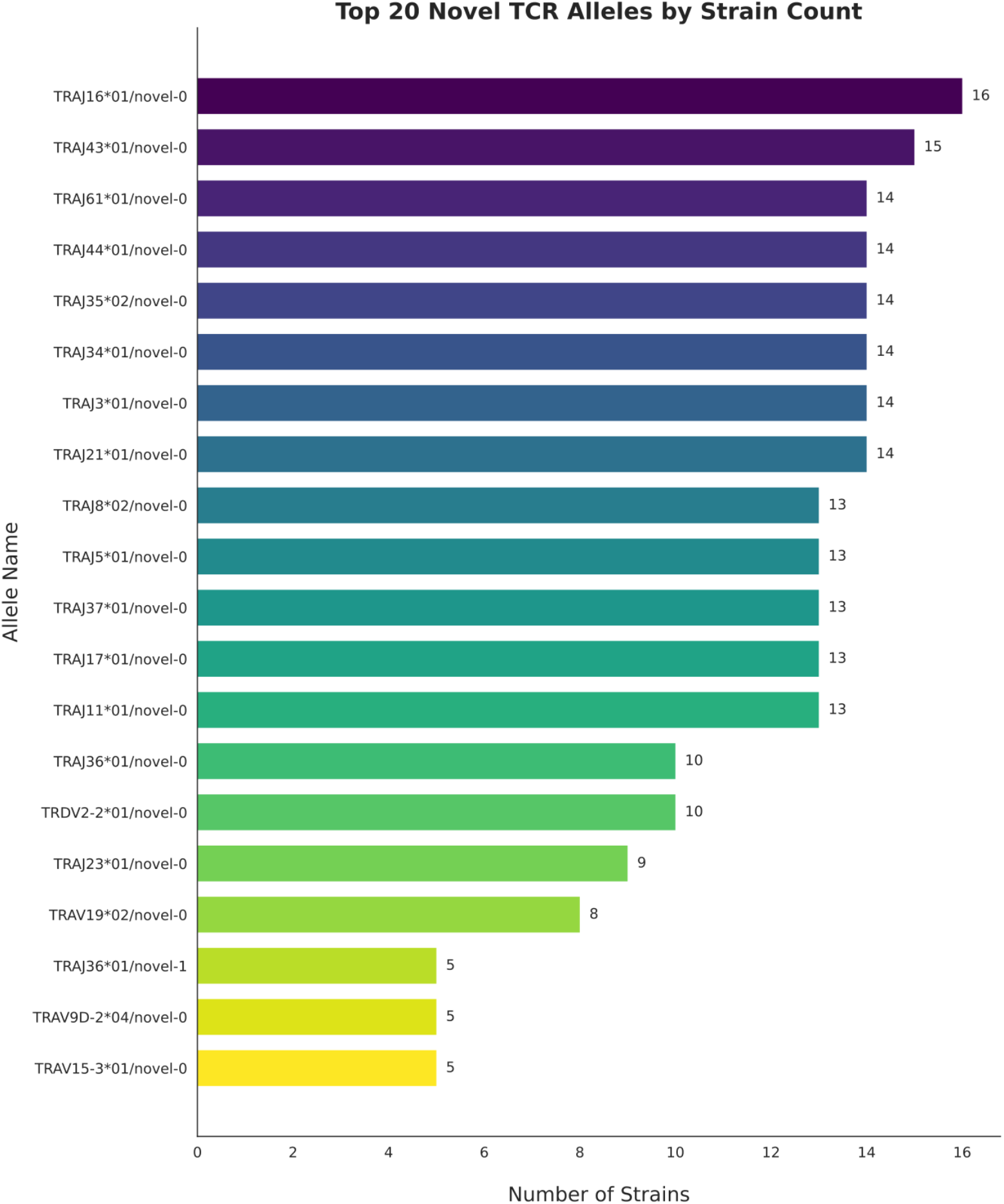
The top 20 novel TR alleles based on their number of independent discoveries in various strains. The top 20 most prevalent novel TR alleles sorted by the number of unique mouse strains for which each allele was discovered (x-axis, "Number of Strains"). Since the same novel allele is detected in multiple assemblies, the number of strains in which an allele was detected is cross-strain validation of the allele rather than a private strain discovery. The most prevalent allele is *TRAJ16*01/novel-0* with 16 unique strains; *TRAJ43*01/novel-0* with 15 strains; and six other TRAJ alleles each with 14 strains (*TRAJ61*01*, *TRAJ44*01*, *TRAJ35*02*, *TRAJ34*01*, *TRAJ3*01* and *TRAJ21*01/novel-0*). The list is composed of predominantly TRAJ (J-gene) novel alleles with only a few V-region alleles. For example, *TRDV2-2*01*, *TRAV19*02*, *TRAV9D-2*04*, *TRAV15-3*01/novel-0* and a second allele of *TRAJ36/novel-1* on the list.

**Figure 12.**
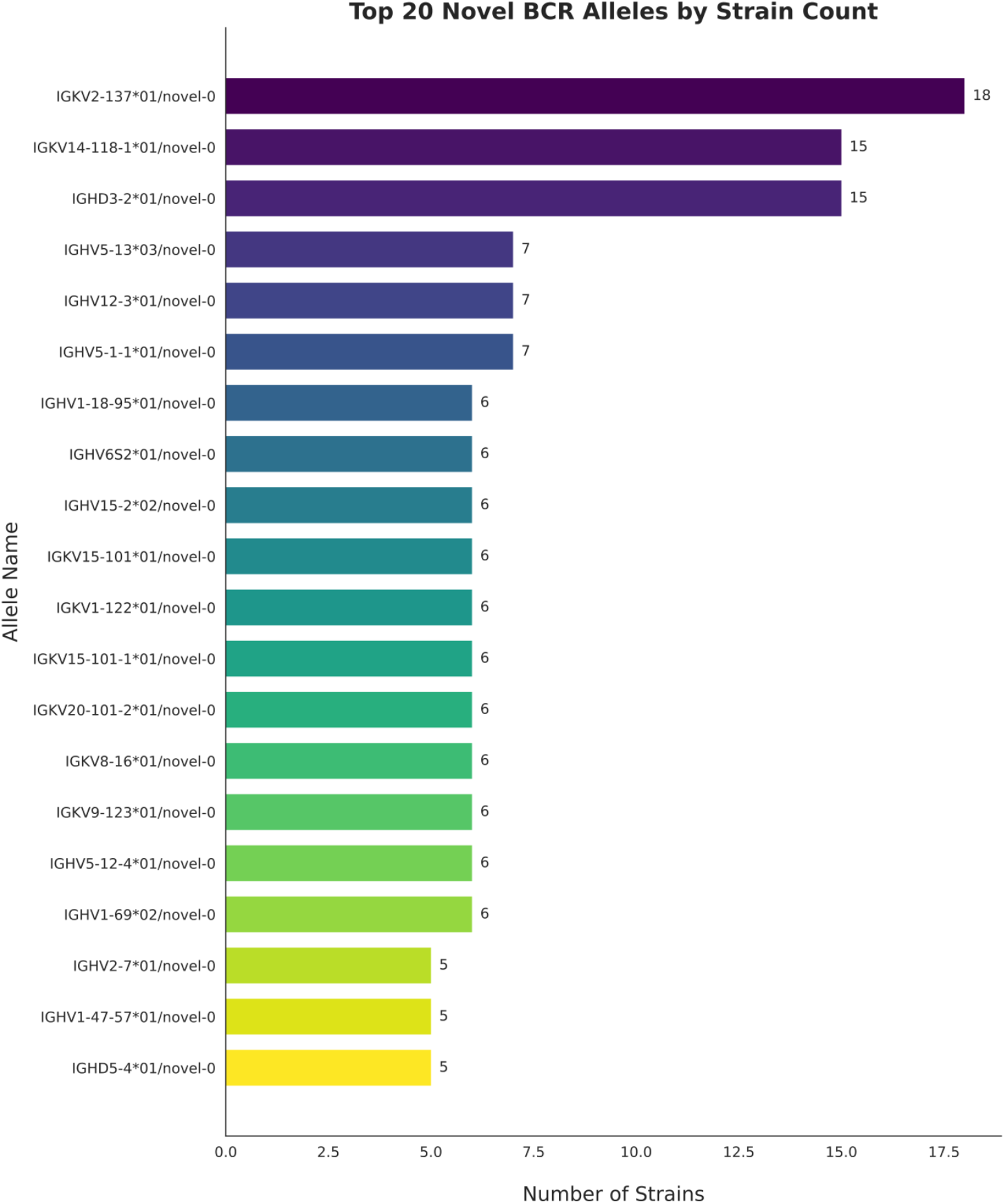
The top 20 novel IG alleles based on their number of independent discoveries in various strains. The top 20 novel IG alleles that were most found in multiple assemblies, with bar plots ordered by the number of mouse strains that yielded a particular allele (x-axis, "Number of Strains"). Since the same novel allele can be found independently in several assemblies, the strain number is an indicator of cross-strain validation of the allele rather than a strain-specific allele discovery. The highest cross-strain validation is observed for the *IGKV2-137*01/novel-0* allele that was detected in 18 different strains, followed by the *IGKV14-118-1*01/novel-0* and *IGHD3-2*01/novel-0* alleles (15 strains each). Unlike the TR list, the list of the most widely distributed IG alleles is mostly composed of light chain IGKV (Kappa V gene) novel alleles, with some heavy chain IGHV alleles (such as *IGHV5-13*03*, *IGHV12-3*01*, *IGHV5-1-1*01/novel-0*) and two IGHD alleles (*IGHD3-2*01* and *IGHD5-4*01/novel-0*) included in the list.

**Figure 13.**
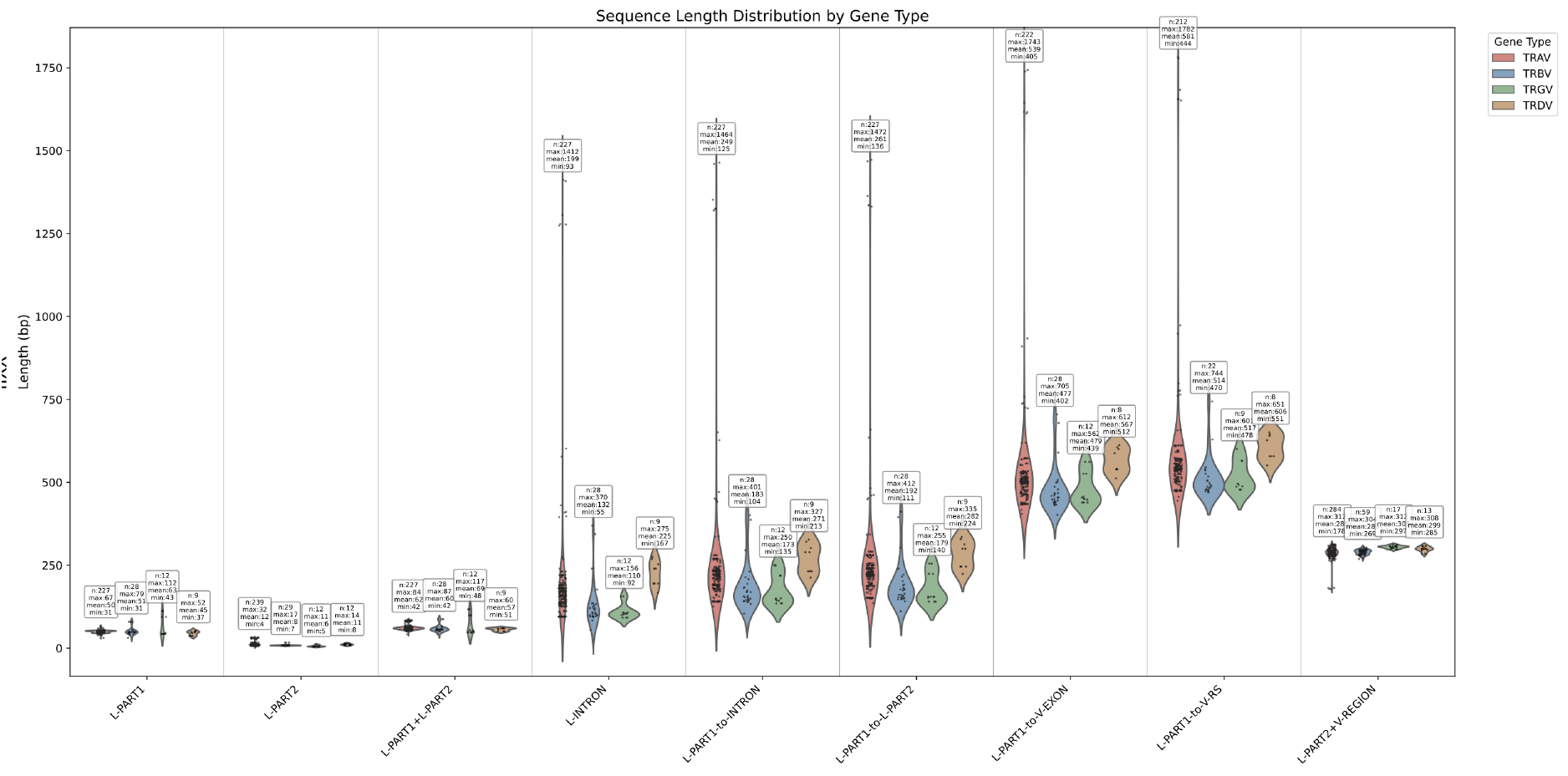
Comparison between target leader regions and choice of L-PART1-to-intron region for downstream analyses and probes. In order to select the most suitable target region for further analysis and probe construction, the leader regions and gene regions surrounding these loci were compared among the 19 mouse strains. From this comparison, it became clear that the region from L-PART1 to the neighboring intron (L-PART1-to-intron) is the ideal region for downstream analysis and probe construction because it strikes an appropriate balance of both sequence conservation and coverage among mouse strains while incorporating the newly discovered alleles.

**Figure 14.**
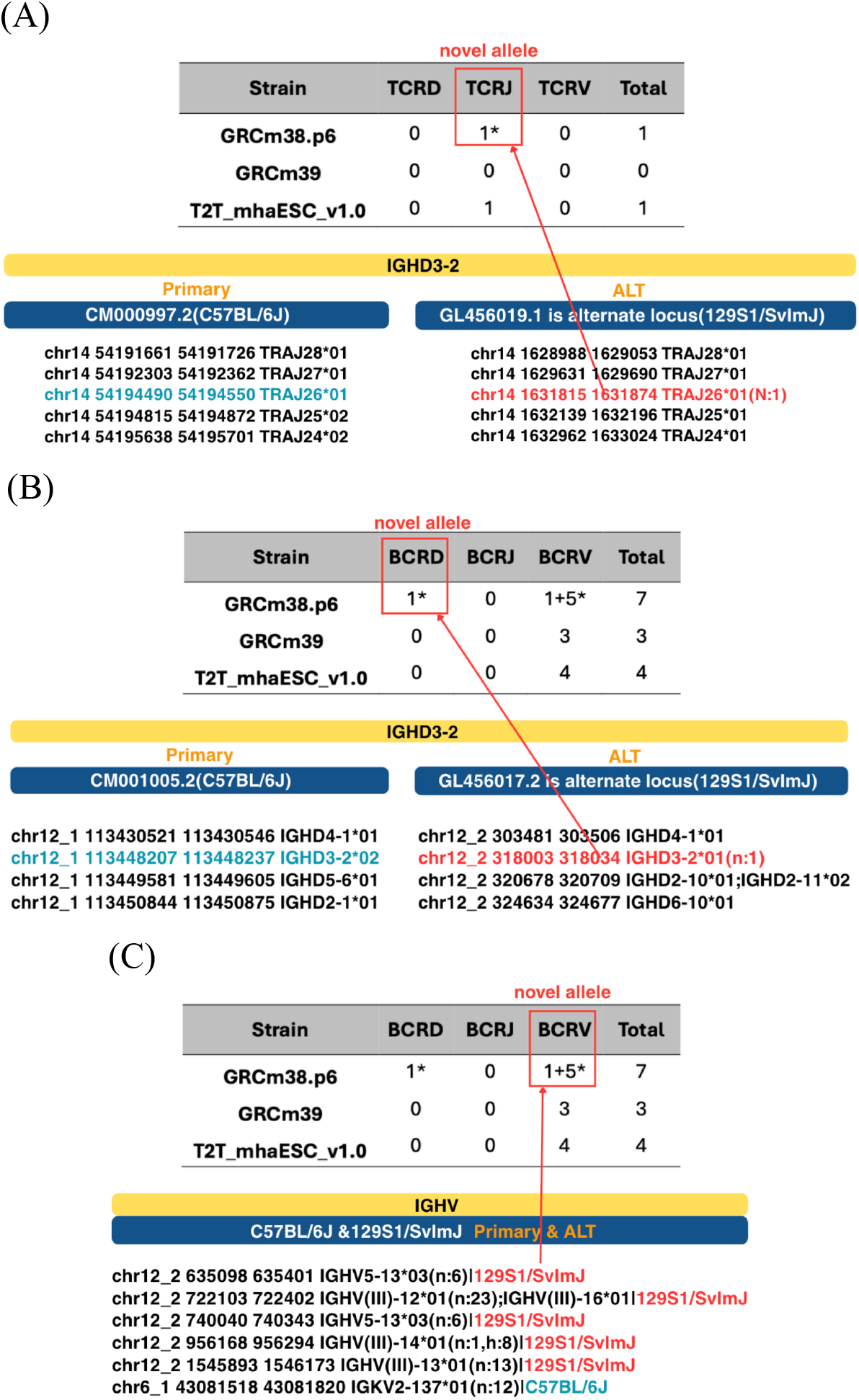
Novel allele discovery in GRCm38.p6 reference genome assemblies across TCR and BCR loci. (A) Number of novel TCRJ alleles in three reference assemblies. There is one novel TCRJ allele in the GRCm38.p6 assembly and another in the T2T_mhaESC_v1.0 assembly. The novel allele in GRCm38.p6 (*TRAJ26*01*, N:1) was originated from the ALT contig GL456019.1 (129S1/SvImJ alternate locus), not the primary C57BL/6J assembly (CM000997.2). (B) Three reference assemblies’ worth of novel BCRD allele numbers. One novel BCRD allele is present in GRCm38.p6. Similarly, rather than the primary assembly (CM001005.2), the novel *IGHD3-2*01* (N:1) was linked to the ALT contig GL456017.2 (129S1/SvImJ alternative locus). (C) The main and ALT contigs of the IGHV locus are the source of novel BCRV alleles in GRCm38.p6 (1+5*). The 129S1/SvImJ ALT contig is the source of five unique alleles (*IGHV5-13*03*, *IGHV(III)-12*01*, *IGHV5-13*03*, *IGHV(III)-14*01*, and *IGHV(III)-13*01*), whereas the C57BL/6J main contig is the source of one (*IGKV2-137*01*).

**Figure 15.**
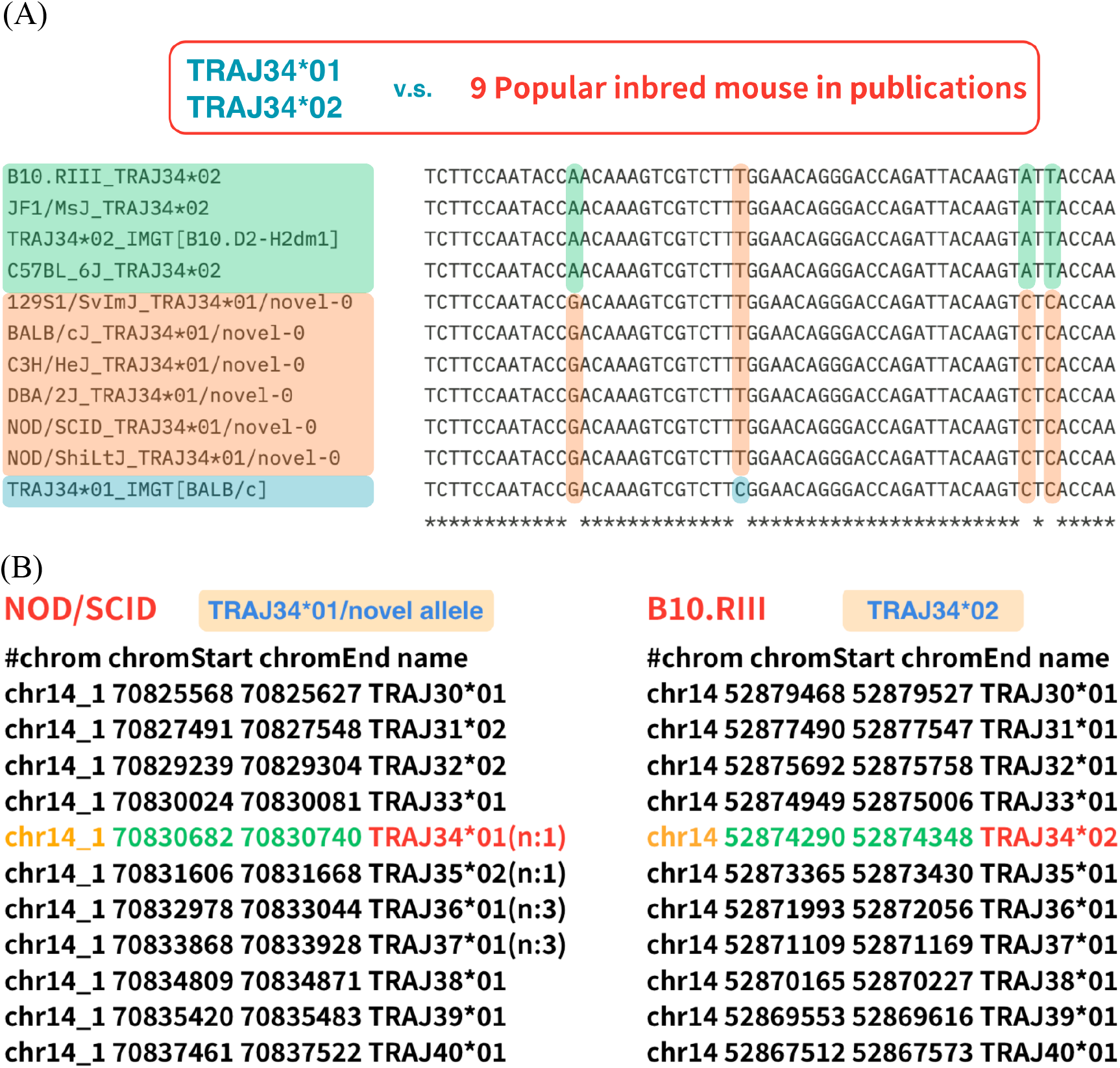
***TRAJ34* allele identification in 9 commonly used inbred mouse strains.** (A) Sequence alignment of *TRAJ34* alleles in each strain shows that B10.RIII, JF1/MsJ and C57BL/6J possess the *TRAJ34*02* allele (green), as expected from the reference sequence in IMGT. The other six strains (129S1/SvImJ, BALB/cJ, C3H/HeJ, DBA/2J, NOD/SCID, NOD/ShiLtJ) carry a novel *TRAJ34*01* allele (orange), which differs from the IMGT reference allele (blue) by SNPs at conserved positions. (B) Displaying of *TRAJ34* locus in B10.RIII (carrying *TRAJ34*02*, chr14) and NOD/SCID (carrying *TRAJ34*01/novel* allele, chr14_1). The position of the novel allele inside the *TRAJ* gene context (*TRAJ30–40*) verified its accurate chromosomal location.

### Novel Alleles of the Leader and Constant Regions

#### Novel Alleles of the Leader (L-PART1) Region

Allelic variability was extensive beyond the V(D)J segments. As to the leader segment, the target selection was important as the comparison of the leader segments and their surrounding sequences in 19 strains revealed that the L-PART1 to intron region is optimal in terms of sequence conservation, cross-strain representation, and presence of new alleles (Figure 13). Allele counts per strain of the new TR leader alleles (Figure S15) and IG leader alleles (Figure S17) demonstrated that the addition of leader intron resulted in much greater allele counts compared to L-PART1 alone, due to the increased sequence variability of the intron, and that the leader region alleles were most abundant in wild-derived strains, especially SPRET/EiJ, together with PWK/PhJ, WSB/EiJ, CAST/EiJ, and JF1/MsJ. This was illustrated by the length distribution: the TR L-PART1 exons were relatively short and narrow (mean lengths 43-72 bp), while the TR L-PART1+INTRON sequences were highly variable and numerous (Figure S16); this pattern was similar for the IG leader region where the IGHV L-PART1+INTRON had a long right tail beyond 900 bp (Figure S18). The numbers of these alleles tabulated (Tables S7–S10) revealed that the maximum numbers of TRAV alleles were in SPRET/EiJ (60), followed by DBA/2J (58), WSB/EiJ (47), and JF1/MsJ (44) for the TR L-PART1+INTRON and that in the case of the IG L-PART1+INTRON, maximum numbers were in PWK/PhJ (274), AKR/J (223), NZO/HiLtJ (200), SPRET/EiJ (191), and JF1/MsJ (182), with the IGLV segment contributing very few alleles (0–2 per strain).

The differences themselves between the L-PART1 exon and the L-PART1 to intron sequence were telling. While the leader exons were relatively small and closely bunched – L-PART1 sequences from the TR loci averaged 50 bp (n = 65, range 43-53), while the L-PART1 sequences from TRGV had the most dispersion (mean 72 bp, with an upper limit of 112 bp) – the introduction of the intron increased both the quantity and the size greatly, as exemplified by the 977 L-PART1+INTRON sequences from TRAV that had an average size of 275 bp, with a right tail that went up to above 1,400 bp (Figure S16). The behavior of the IG leader region was similar, with L-PART1 sequences from IGHV clustering around 46-49 bp, while the average size of the L-PART1+INTRON sequences was 143 bp (n = 2,368) and 240 bp (n = 2,716) for IGHV and IGKV, respectively (Figure S18).

#### Exon-Level Resolution of Novel Constant Region Alleles

Due to constant region variability that is restricted to individual exons, new C-REGION alleles were detected at the level of exons (Figures S7–S10). Regarding the TR alleles, the majority of new alleles originated from EX1 (31 out of 58) and EX3 (21) with little involvement from other exons; this was largely due to several strains with SPRET/EiJ showing the greatest number (17 in total; EX1 = 7, EX3 = 6), AKR/J (11), PWK/PhJ (10), and CAST/EiJ (10) (Figure S19, Table S11). Given the evolutionary conservation of TR exon loci, the novel alleles were found to be mostly linked with the TRGC region and were predominantly identified in wild-derived or diverse strains. Regarding IG exon loci, however, the distribution of the novel exon level alleles was more even across IG regions, with light chain C-REGION exon (129 out of 494 total) being the most represented exon type and with heavy chain exon CH2 (81), H- CH2 (58), CH3-CHS (55), and CH3 (47); CAST/EiJ contributed the most (120), followed by PWK/PhJ (86), WSB/EiJ (63), SPRET/EiJ (55), A/J (39), and NZO/HiLtJ (27) (Figure S20, Table S12). The length distribution of the newly identified constant region sequences agreed with their exon structure: in the case of TR locus genes, the largest and most varied number of sequences was identified for TRGC (n = 38, average length 306 bp, ranging from 116 bp to 543 bp), whereas only one 208-bp sequence was identified for TRAC (Figure S21); concerning IG loci, the largest number and most varied length distribution was observed for IGHC (n = 105, average length 347 bp, ranging from 105 bp to 492 bp), corresponding to its multiple exons, while the IGKC and IGLC formed a cluster (Figure S22). Regarding both VDJ and non-VDJ regions, the leader and constant portions of the 18 *Mus musculus* strains contributed additional 89 TR alleles (48 L-PART1, 41 C-REGION; +26.81%) and 323 IG alleles (209 L-PART1, 114 C-REGION; +26.50%), with a further 33 TR (16 L-PART1, 17 C-REGION) and 27 IG (4 L-PART1, 23 C-REGION) alleles found only in SPRET/EiJ, 1 *Mus spretus* strains.

#### Validation against GRCm39 and Probe Design

Validation of representative leaders and constant regions was performed relative to the GRCm39 genome (Figure S23). Regarding the Tcrg locus, the leader sequence of Trgv1 (the missing part of the sequence is a leader intron) and the constant region of Trgc3 were verified, as well as the difference between genomic and cDNA-based alleles was established: *TRAC*01* (M64239, genomic DNA) mapped as two exon sequences divided by introns, and *TRAC*02* (X67127, cDNA) mapped as a continuous intronless sequence. Lastly, prior to designing the probe based on each of the alleles, the novel alleles of TR constant region in several different strains were aligned to their respective IMGT reference sequences with a consensus-identity track showing that the novel alleles did indeed localize in the same region of the constant gene (Figure S24). Indeed, this was proven for TRAC with reference sequences M64239 (*TRAC*01*) and X67127/M16118 (*TRAC*02*) along with the presence of novel alleles in the strains 129S1/SvImJ, A/J, BALB/cJ, C3H/HeJ, C57BL/6NJ, CAST/EiJ, DBA/2J, FVB/NJ, PWK/PhJ, and SPRET/EiJ, and similarly for TRDC with reference sequences L36135 and AE007512 (*TRDC*01*) along with the presence of novel alleles in the strains 129S1/SvImJ, CAST/EiJ, SPRET/EiJ, and WSB/EiJ. Confirming co-localization in this way ensures that the targeted probes will capture the intended constant gene segment in the subsequent wet-lab cross-check.

## Discussion

In this study, we have taken the gAIRR Suite from human germline to mouse^13^ and employed it to build the first comprehensive, multi-source database of novel germline AIRR alleles in 19 mouse strains. Here, "novel" implies alleles that are not present in the IMGT Database. Other groups in the world have already used AIRR-seq inference or long-read sequencing to find many alleles that IMGT does not include, in BALB/c, wild-derived strains and others. Most of these are deposited in the AIRR Community’s OGRDB^60^. We use IMGT as our baseline because it is the most widely accepted reference database, with consistent nomenclature, so our definition is reproducible. As a next step, we may cross-check our alleles against OGRDB and other datasets to identify which ones are truly reported for the first time. In doing so, we combined the manually curated IMGT allele set with the genomic data from NCBI and all of the major genome browsers to produce a framework where every call is cross-validated with gene-locus annotations from GENCODE, UCSC, RefSeq, and NCBI on GRCm39 assembly, IMGT allele frequencies, and the strain-specific variants in MGI (Figure 1). This framework generated a total of 538 novel TR alleles and 2,037 novel IG VDJ alleles in the 18 *Mus musculus* strains, nearly doubling the IMGT reference set for TR and more than doubling it for IG (Figure 4), plus 165 TR and 194 IG alleles found only in the *Mus spretus* strain SPRET/EiJ, as well as several hundreds of novel leader and constant region alleles (Figure 5). This shows how insufficient is the single-strain mouse reference for representation of the germline allele set in the whole species.

The biological finding that stands out is that germline AIRR diversity is strongly shaped by subspecific ancestry. The wild-derived strains (SPRET/EiJ [*Mus spretus*], CAST/EiJ [*M. m. castaneus*], PWK/PhJ [*M. m. musculus*], WSB/EiJ [*M. m. domesticus*], and the Japanese fancy mouse JF1/MsJ [*M. m. molossinus*]) accounted for the vast majority of new alleles found in both the TR and IG loci, while classical strains and the C57BL/6-derived reference assemblies produced few (Figures 3 and 6). Because SPRET/EiJ belongs to *Mus spretus* rather than *Mus musculus*, from which the IMGT mouse reference alleles are derived, it necessarily differs from the reference at more sites than any of the other 18 strains; much of its contribution therefore reflects divergence between species rather than diversity within *Mus musculus*, which is why alleles unique to SPRET/EiJ are reported separately from the *Mus musculus* totals (Figures 4 and 5). The gradient is consistent with the new ancestry model of laboratory mice, where classical strains originate from one subspecies of Mus musculus, and the rest of the diversity comes from wild-derived strains^59,61–65^. The correlation of germline AIRR diversity with genome-wide ancestry suggests that the catalog represents true evolutionary variability and not technical error, and agrees with previous findings that the mouse antibody heavy chain repertoire is germline-driven and highly divergent between strains^58^.

Another thing of note is that the immunoglobulin loci are characterized by significantly higher levels of novel diversity compared to TCR loci in accordance with their increased size, higher frequency of segmental duplications, and increased haplotype complexity^66^, in addition to the already established annotation challenges of the IGH locus^67^. Bimodal length distribution of the novel IGKV alleles indicates co-existence of functional and highly divergent alleles (Figure S5). Exon-level analysis of the novel alleles from the constant region revealed that variation is not limited to the variable genes but includes the conserved constant exons that define the isotype of each locus, with the TR loci varying mainly in the TRGC segment while the IG loci vary in the heavy chain CH2, Hinge, and CHS, and light-chain C-REGION exons (Figures S19 and S20). These constant region variations may have important effects on antibody effector function and require additional investigation.

The key point to remember here is that the structure of the assembly should first be understood properly before counting the number of alleles can be considered reliable. In the case of CAST/EiJ *TRAV12D-1*, a true 7-kb tandem duplication, and 129S1/SvImJ *TRAV7-5*, three copies of which resulted from duplicated fragments of an incomplete assembly, the same count of alleles can mean very different things biologically (Figures S12 and S13). The identification of new alleles within alternate-locus contigs is yet another example; *TRAJ26*01* and *IGHD3-2*01* novel alleles found on 129S1/SvImJ contigs of GRCm38.p6 reference assembly serve as illustration (Figure 14).—shows that even the reference genome contains diversity that can only be found through a multi-strain, contig-based approach. These points illustrate the importance of having highly accurate telomere-to-telomere assembliesfor AIRR annotation^68–70^, and that the allele databases should include information about their assembly along with the call, just as we did in our work here.

The allele numbers reported (Figure 4) (538 TR and 2,037 IG) refer to unique allele sequences in the 18 *Mus musculus* strains; including the 165 TR and 194 IG alleles found only in SPRET/EiJ, the totals are 703 TR and 2,231 IG. Supplementary Tables S5 and S6 instead list each allele once per strain in which it occurs, giving 1,079 TR and 2,976 IG entries. The higher totals reflect alleles shared across strains. For example, the novel *TRAJ34*01* site was recovered in six strains (129S1/SvImJ, BALB/cJ, C3H/HeJ, DBA/2J, NOD/ShiLtJ and NOD/SCID), each at strain-specific coordinates on chromosome 14, and is therefore listed six times.

The analysis of recurrence across different strains also represents another orthogonal validation approach. The alleles present in the largest number of strains, such as *TRAJ16*01/novel-0* in 16 strains and *IGKV2-137*01/novel-0* in 18 strains (Figures 11 and 12), are common biallelic polymorphisms, where the reference contains the alternative sequence, as the *TRAJ34* example demonstrates (Figure 15). The inconsistencies we have found between RefSeq, UCSC, GENCODE, MGI, and IMGT (Figure 7) reflect a wider issue: the nomenclature of the immunoglobulin and T cell receptor genes is problematic in the genomics age^71,72^, and there are ongoing community efforts to curate the germline sets and develop databases for the population-scale discovery^55,56,60,73^. The use of IMGT unique numbering and definition of the gene units and IMGT/V-QUEST tool for CDR determination has enabled the novel alleles naming and comparisons, but due to the existing inconsistencies, an automatic catalog of alleles should be complemented by reconciliation rules and, as shown by the example of *TRAJ26* (Figure S11), by the understanding that some variants grouped under a certain IMGT allele designation represent actually separate alleles.

A few restrictions should be noted. First, the catalog is computed: all the novel alleles have been identified based on genome assemblies and while they are validated against three different annotation databases and their agreement between assemblies, they need to be independently confirmed before being included in a curated germline set. With that in mind, we identified the L-PART1-to-intron area as the optimal probe target (Figure 13), we tested the leader and constant region alleles against the GRCm39 assembly (Figure S23), and we showed that the novel constant region alleles map to their respective reference alleles before designing the probes (Figure S24). Accuracy of annotations is constrained by the quality of assemblies, and the use of proxy assemblies for strains (such as JF1/MsJ in place of JF1/Msf, and C57BL/6NJ in place of C57BL/6J) makes some of the numbers preliminary, pending the availability of the final assemblies. Second, this analysis covers the germline component of the repertoire; integration with data on expressed repertoires is necessary to understand function.

In this regard, it is useful to compare these findings in the mouse with those of a parallel endeavor in other species. Humans have also been found to harbor hundreds of novel TR alleles, using the same gAIRR Suite^6,13^, despite years of intensive research, moreover, rhesus macaques exhibit similarly rich germline diversity, with the alpha chains showing signatures of natural selection^7,8^. With regards to this consistent finding within different organisms, namely that high quality, haplotype-resolved assemblies will consistently reveal hidden diversity at the germline level not visible through a single reference, it follows that germline allelic discovery is an assembly-dependent process of continuous development. Though it has its weaknesses, this study adds considerably to the germline AIRR repertoire of reference in laboratory mice and also offers a sustainable approach to continually updating that germline reference with new assemblies. This is since a full complement of alleles serves as the basis for the accurate analysis of an expressed repertoire, meaning that the strain-specific catalogue described herein adds significant value to mouse immune repertoire studies.

In addition to the direct application, there are other useful implications of the catalogue. When choosing a mouse strain for a particular study, the strain-specific allele catalogues (Figures 3–6, 13, S3–S10, and S15–S22, Tables S5–S12) reveal what specific novel V(D)J, leader peptide, and constant region alleles are present in the strain, which is especially important when an experiment involves a certain antigen receptor specificity. The alleles that have been verified in various strains (Figures 11 and 12) may be considered for or compared by inclusion in curated reference sets like those held by IMGT, OGRDB, and VDJbase^60,73^ in the future, since their inclusion will increase the quality of annotations of expressed repertoire in laboratories working with these strains. L-PART1-to-intron for probe use (Figure 13) is an excellent tool for experimental validation of this inclusion in the future as well. Overall, by showing that even a well-curated reference can fail to capture common germline alleles, this paper strengthens the argument already established in human and non-human primate studies^6,7^ In other words, a pangenome approach, where the germline genome is repeatedly revised based on new high-quality genomic assemblies that come out, rather than being locked down to any particular strain.

## Methods

### Genome Assemblies and Reference Materials

#### Selection of Reference Genomes and Mouse Strains

For this study, a set of 19 mouse strains (18 *Mus musculus* strains and the *Mus spretus* strain SPRET/EiJ) was selected to ensure maximal germline diversity (Figure 2). The genomes of the samples were obtained from the NCBI Datasets and came from four different sources: 17 Mouse Genomes Project genomes of the Wellcome Sanger Institute (Table 1) , 8 Collaborative Cross founders of The Jackson Laboratory (Table 2), 9 commonly used inbred mouse strains collected by NTUCM (Table 3), and 1 Japanese fancy mouse (JF1) from RIKEN BioResource Research Center (Table 4). The strains common between different sources are mentioned separately; for instance, C57BL/6J is present in all data sets, 129S1/SvImJ and NOD/ShiLtJ are common for the Sanger and Jackson data sets, and C3H/HeJ, BALB/cJ, and DBA/2J are common for the Sanger and NTUCM datasets. The two C57BL/6J reference assemblies GRCm38.p6 and GRCm39, as well as the telomere to telomere assembly T2T_mhaESC_v1.0, were incorporated in the study as control assemblies to measure strain-specific diversification. The assembly accession number, the number of scaffolds, the assembly project, sequencing platform, and the species/subspecies were collected from the NCBI GenBank assembly database for each strain^34^ (Table S2). All Table S2 assemblies have been analyzed except for Wellcome_MGP_v2, which was excluded as a scaffold-level assembly and replaced by its chromosome-level assembly, Wellcome_MGP_v3. In the case where final data were not available, provisional data were obtained using the surrogate strains of JF1/MsJ for JF1/Msf and C57BL/6.

Assembly diversity in the set of panels was explicitly addressed, since true biological diversity as well as assembly structure itself can influence allele counts. While some strains have been assembled into primary assemblies at the chromosome level, others were available only in form of alternate locus sets or scaffold assemblies, and the conventions for naming the contigs differed between the projects that contributed them. For each strain, the locus of interest was first identified through alignment of the curate allele references to the assembly, and the chromosome/scaffold/alternate locus ID was noted (Figure S14). In cases where a particular strain was represented by multiple assembly versions, each of these versions were annotated separately for verification of reproducibility as well as detection of assembly-specific anomalies. This accounting was necessary since the same locus may be found in a main contig in one assembly, but in an alternate locus contig in another assembly. Failure to account for such provenance would lead to inflation or deflation of the number of alleles (Figure S13).

#### Acquisition of IMGT Germline Reference Materials

Curated germline reference sequences for *Mus musculus* were retrieved from the database IMGT/GENE-DB. For Mus musculus and the molecular component TR (as well as IG, individually), within the IMGT/GENE-DB interface, the allele reference sequences in the FASTA format with both functional (F), open-reading frame (ORF) and pseudogene (P) as well as their corresponding nucleotide sequences were downloaded. The number of alleles and the strains in which they occur was counted using the information provided by IMGT/GENE-DB (version of the program 3.1.43, 13 October 2025) (Tables S3 and S4). Since the gAIRR Suite was initially set up using human reference material^13^, each component was switched to its *Mus musculus* while maintaining the IMGT as references. This known list of alleles acted as the benchmark against which novel candidates could be found.

#### Acquisition of NCBI, Genome-Browser, and MGI References

Apart from IMGT allele sets, reference sequences and gene annotations were obtained at the locus level and the gene level, respectively. Nucleotide sequences concerning TR loci, as well as their IG loci counterparts, were determined through searching in the NCBI Nucleotide database and Genome Data Viewer where a suitable genomic region for each locus was determined and downloaded in GenBank flat file format. Coordinates for genes-loci on GRCm39 were determined by searching on GENCODE, UCSC, RefSeq, and NCBI databases, while coordinates for genes-loci specific to strains were determined by Mouse Genome Informatics (MGI) located at The Jackson Laboratory. Genomic references offered coordinates of loci and order of genes within loci, which enabled us to assign each annotated sequence to the locus and chain.

#### Adapting gAIRR Materials from Human to Mouse

In the context of the gAIRR Suite porting to mouse^13^, it was necessary to proceed with the gradual substitution of all the elements that were unique for the human organism. This included the following elements that had to be substituted with the corresponding elements of Mus musculus based on IMGT and the references mentioned above: the database of V, D, J and C alleles, the leader (L-PART1 and L-PART2) and exon models of the constant region. Care was required when dealing with the loci whose structure was different from the structure of the loci in humans, e.g., the nesting of the TRD segments within the TRA locus. The final number of the gene segments in mouse TR and IG loci (Figure S2) and exon structure of their constant region genes (Table S1) were curated according to IMGT/GeneTables.

### Novel Allele Discovery and Annotation

#### The gAIRR-annotate Discovery Pipeline

The gAIRR-annotate (mouse version) tool^13^ was run for each of the 19 strains’ assemblies on the adapted mouse allele database to identify the germline AIRR genes (Figure 1). In this procedure, the gAIRR-annotate tool aligned the reference sequence of the allele database against the strain assembly and identified the genomic loci of each V, D, J, or C gene and selected the most matching sequence from the locus. If a sequence matched any of the known alleles from the IMGT allele database completely, then it was taken as the known allele, while a sequence differing from all the known alleles in its core region was considered the candidate-novel allele. The extremely short D gene loci were searched using the 7-bp heptamer sequences surrounding the D genes. The chromosome/scaffold ID, genomic coordinates, gene/allele name, and difference from the nearest known allele for each of the genes were output.

Counting was performed at different resolutions to allow biologically relevant comparison. Each of the newly identified V, D, and J alleles within a certain strain was counted separately and divided into the segment classes allowing to determine the contribution of each segment class and compare the sum with IMGT counts and identify the increase both absolutely and relatively. Leader-region alleles were counted separately in two ways: L-PART1 exon and L-PART1-to-intron region because there was a substantial increase in sequence diversity when the intron was included. Alleles of the constant regions were counted at the level of individual gene-exon pairs rather than genes to account for any variations specific only for one exon. Because SPRET/EiJ belongs to *Mus spretus*, whereas the IMGT mouse reference alleles are derived from *Mus musculus*, novel alleles observed only in SPRET/EiJ were tallied separately and excluded from the totals compared with IMGT; alleles shared between SPRET/EiJ and at least one *Mus musculus* strain were retained.

#### Naming of Novel Alleles and Cross-Strain Comparison

Systematic names were given to the candidate novel alleles, whereby the closest existing allele acted as the base name and a suffix derived from the sequence helped identify the variant such that an identical novel allele obtained from different strains would have an identical name (e.g. *new202603|TRAV3-1*03_GHP5*). Flanking sequence windows were identified for all the alleles based on their genomic location, and the sequences were then clustered by grouping the identical or similar sequences in strains. In the case of shared alleles, the frequency of strains having the specific novel allele was determined to give recurring variants (Figure 11 and Figure 12).

#### Multi-Source Validation of Novel Alleles

In order to confirm that the identified alleles were true genomic sequences and not mere artifacts from either annotations or genome assemblies, validation of each candidate novel allele was done through reference to three distinct independent data sources (Figure 1); the genomic locus of genes from GENCODE, UCSC, RefSeq and NCBI from GRCm39, the allele frequency database maintained by IMGT and the locus of the gene from individual strains from MGI. The genomic locus was further validated using the information on how chromosome names mapped to the GenBank scaffold accession numbers (Figure S14). Furthermore, duplication in a scaffold (Figure S12) and the same *TRAV7-5*01* novel allele in 3 sites were important issues that needed to be checked (Figure S13).

#### Sequence-Length and Comparative Database Analysis

Novel alleles were counted for each strain and each type of gene, and the distribution of their sequence lengths was studied for both genes by type and by strain, to make sure they matched those of genuine gene fragments (Figures S3–S6). Each strain was characterized according to its respective dataset to be able to distinguish any potential dataset-related differences from biological differences (Figures 3 and 6). The number of novel alleles found in this study was compared to the numbers of gene fragments and alleles provided by the reference annotation databases (Figures 4, 5, and 7).

#### Annotation of the Leader, Constant Region, and CDR Sequences

In addition to the V(D)J cluster, the leader and constant regions were annotated explicitly. In particular, the L-PART1 part of each V gene, and the extended region between L-PART1 and intron, were annotated based on IMGT definitions of leader; by comparison of the potential target regions in 19 strains, the region between L-PART1 and intron was recognized as the optimal region for further studies and construction of probes (Figure 13). Annotation of the constant region genes was carried out exon-by-exon: to TR loci - to EX0, EX1, EX2, EX2A, EX2B, or EX3 (as needed) (Figure S9); to IG loci – to the isotype-specific exons (CH1–CH3, CH3-CHS, CH4-CHS, CHX, Hinge (H), and membrane M/M1-M2 exons) in addition to the single exon of the C-REGION of light chains (Figure S10). The complementarity determining regions (CDRs) were defined using IMGT/V-QUEST software, which yielded the nucleotide and translated sequences for CDR1–CDR3 as well as the protein-level annotations in the context of the IMGT unique numbering system (Figure 8). This was particularly helpful since mutations in novel variable alleles commonly occurred within the germline-derived CDR1 and CDR2 loops, which play a role in antigen interaction. Assigning each of the alleles at the protein level linked the genetic database to a specific function and provided the per-allele CDRs needed for repertoire analysis.

#### Validation against GRCm39 and Preparation for Probe Design

Candidate leader peptide and constant region alleles were validated relative to GRCm39 by remapping the sequence to the assembly and examining the exon-intron structure and flanking coordinates for the sequence; determining whether the alleles were derived from genomic DNA (and thus split exons) or from cDNA (intronless) (Figure S23). Prior to any further work on an allele, novel constant region alleles from multiple strains were aligned to the IMGT reference sequences, with a consensus identity track showing that the novel alleles mapped to the same region of the constant gene before probe design (Figure S24).

## Resource availability

The *Mus musculus* genome assemblies analyzed in this study are publicly available from NCBI Datasets (https://www.ncbi.nlm.nih.gov/datasets/genome/?taxon=10090). The reference TR and IG allele sequences were obtained from IMGT/GENE-DB (https://www.imgt.org/genedb/). The analyses were performed using a version of the gAIRR Suite (originally developed for *Homo sapiens*; https://github.com/maojanlin/gAIRRsuite) that we adapted for *Mus musculus*. The adapted version of the gAIRR Suite for *Mus musculus* will be made publicly available in the future.

## Acknowledgments

This study was supported by National Science and Technology Council (NSTC-SIPA-115-B11504) and (114-2314-B-002-208-MY3). We thank the Mouse Genomes Project (Wellcome Sanger Institute), the RIKEN BioResource Research Center, and The Jackson Laboratory for making the mouse genome assemblies publicly available through NCBI Datasets, and IMGT®, the international ImMunoGeneTics information system®, for its reference databases and tools. We would like to thank National Core Facility for Biopharmaceuticals (NCFB, NSTC 115-2740-B-492-001) and National Center for High-performance Computing (NCHC) of National Institutes of Applied Research (NIAR) of Taiwan for providing computational and storage resources.

## Author contributions

AP-HC and P-LC conceived and designed the study. AP-HC performed the allele discovery and validation analyses. Y-HY and M-JL assisted AP-HC with the gAIRR analyses. Y-HH designed the probes. S-KL and I-HC performed the mouse wet-lab experiments. I-SY and JSH assisted with discussions. AP-HC interpreted the analysis results with P-LC’s guidance. AP-HC wrote the manuscript with input from all authors. All authors read and approved the final manuscript.

## Supplemental information

Figures S1–S24 and Tables S1–S12 are provided in the Supplementary Information file.

