## Supplementary Information for "Expanding the Mouse Germline Genes Encoding Adaptive Immune Receptor Repertoire (gAIRR) Reference: Novel V(D)J, Leader, and Constant Region Alleles in 19 Inbred Strains"


**This file includes:**

Figures S1–S24

Tables S1–S12

### Supplementary Figures

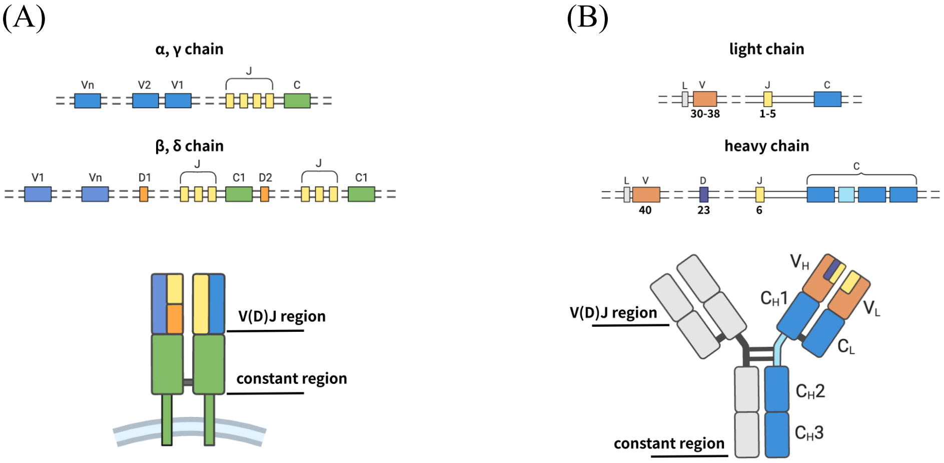



**Figure S1: Protein structure and gene locus organization for TR and IG.**

(A) Germline gene segment organization of TCR chains (α/γ and β/δ). V, J, and C segments are present in each locus; D segments are also present in the β and δ chains.

(B) Germline gene segment architecture of BCR chains (light and heavy). Both receptors have constant domains that mediate effector activities and V(D)J-recombined variable regions that comprise the antigen-binding site. The $C_H1$, $C_H2$, and $C_H3$ domains make up the antibody heavy chain constant region. (we designed this figure by Biorender)

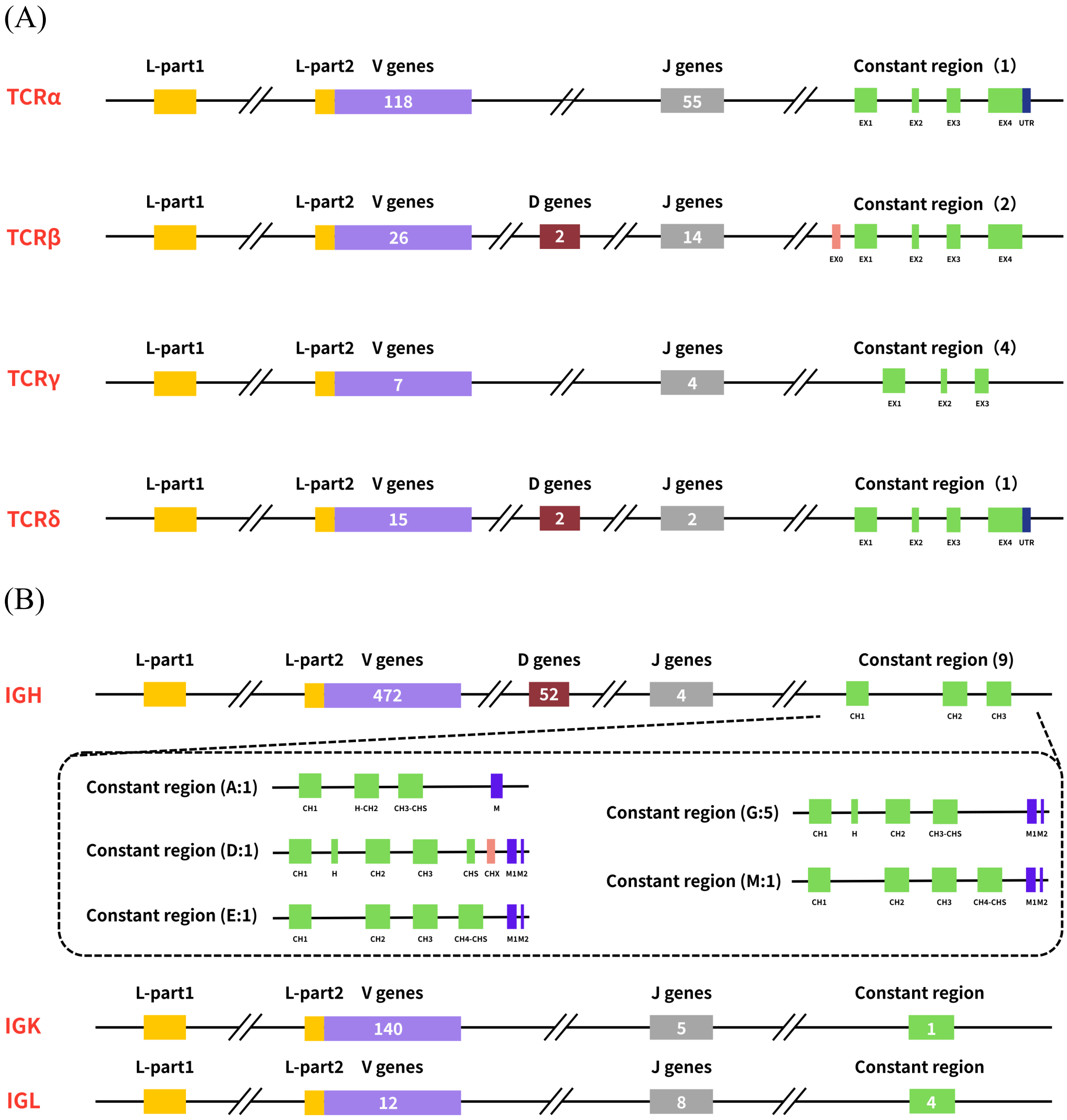


**Figure S2. Gene segment composition of *Mus musculus* TR and IG loci （based on the IMGT/V-QUEST reference directory release 202625-4 (18 June 2026)）.**

(A) Organization of the four TCR loci in *Mus musculus* and the composition of their gene segments. Each TCR locus consists of the gene segments encoding the leader peptides (L-PART1, L-PART2), variable (V), joining (J), and constant regions (C); however, the diversity (D) gene segments are found only in the TCRβ and TCRδ loci. As the diversity gene segments are extremely small, they are often hard to differentiate from the neighboring genomic sequences, so the 7-bp recombination signal sequences located on both sides of D genes were employed to detect novel D alleles using gAIRR-annotate. The total number of annotated gene segments is as follows: TCRα (118V, 55J, 1C), TCRβ (26V, 2D, 14J, 2C), TCRγ (7V, 4J, 4C), and TCRδ (15V, 2D, 2J, 1C).

(B) Organization and structure of the three IG loci of the mouse Mus musculus. First comes the leader gene (L-PART1 and L-PART2) and then follow the genes encoding the antigen-binding region and constant regions. IG light chain loci, IGK and IGL, consist of V and J gene segments and C genes, whereas the IG heavy chain locus, IGH, also contains D gene segments, involved in V(D)J rearrangement and contributing significantly to antibody diversity. As shown in the inset, the IGH constant region consists of five different immunoglobulin isotypes—IgM (M), IgD (D), IgG (G), IgE (E), and IgA (A); the isotype of IgG has five different genes, resulting in nine constant-region genes in total; the isotypes are represented by their specific exon structures (CH1, hinge, CH2-CH4, CHS, and M/M1-M2 membrane regions). The total number of annotated gene segments in the three Ig loci is IGK (140V, 5J, 1C), IGL (12V, 8J, 4C), and IGH (472V, 52D, 4J, 9C).

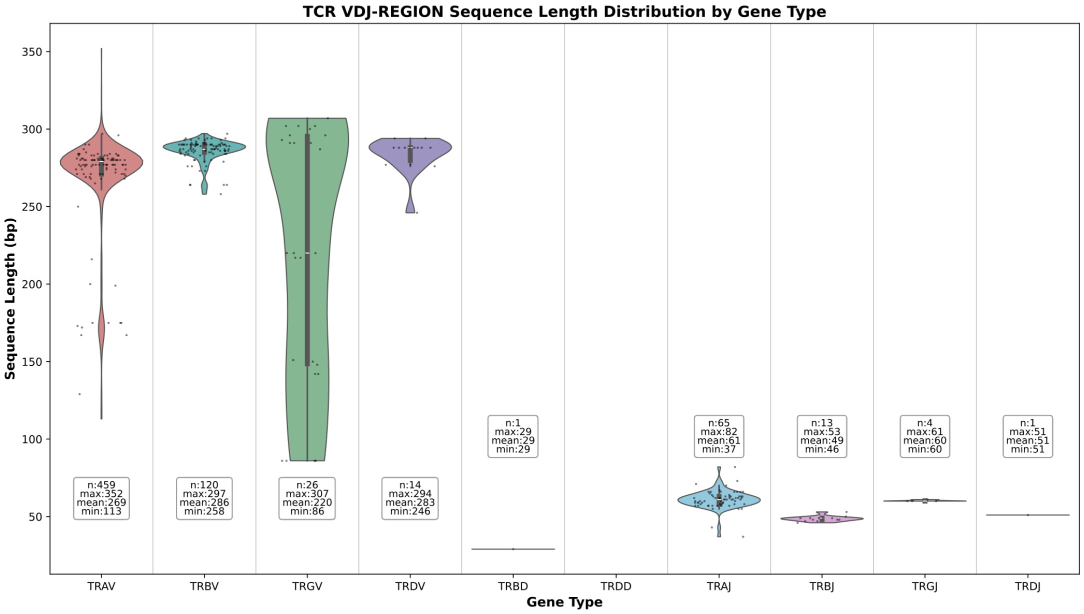


**Figure S3. Distribution of novel TR VDJ-REGION allele sequence lengths by gene type.**

Sequence lengths according to gene types are illustrated using violin plots. The largest sequence lengths (average length of ~220 – 285 bp) and variation in size occur in the V genes (TRAV, TRBV, TRGV, TRDV) and particularly in TRGV (length range of 86 – 307 bp, n=26). The J genes (TRAJ, TRBJ, TRGJ, and TRDJ) display minimal variation, with sizes ranging from ~37 – 82 bp. As expected for the shorter size of D genes, there was only one novel D allele identified (TRBD, 29 bp).

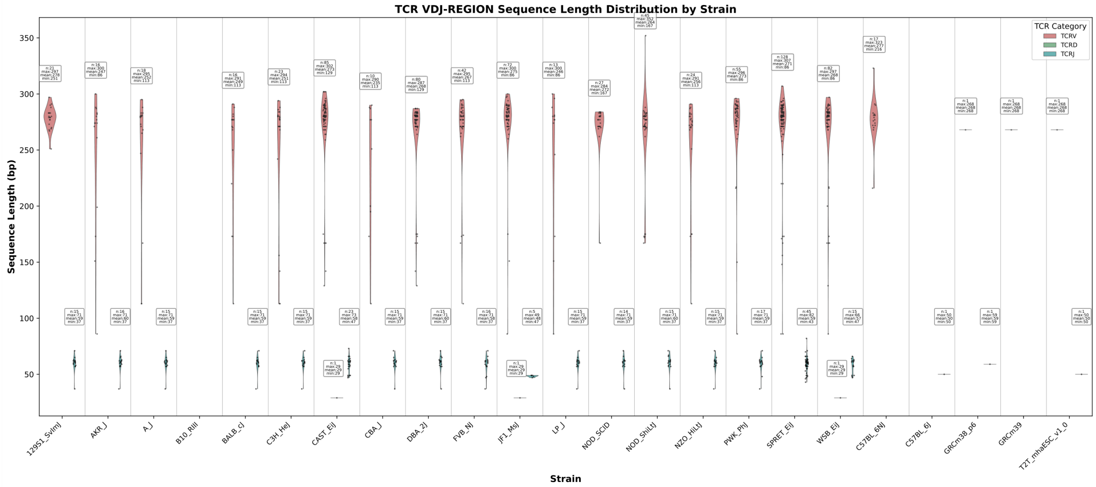


**Figure S4. Distribution of novel TR VDJ-REGION allele sequence lengths by strains.**

Violin plots depicting the distribution of novel TR allele sequence length for each strain, color-coded according to the TCR subtype (TCRV: pink, TCRD: light green, TCRJ: blue green). V alleles appear in all strains at the higher end of the length spectrum (~150 – 350 bp), while J and D alleles form tight groups at the shorter end of the spectrum (~50 – 100 bp). The most concentrated representation of long V alleles occurs in the CAST/EiJ strain, which is expected based on the high number of novel alleles in this strain (Figure 6), and similarly, SPRET/EiJ, the only *Mus spretus* strain, shows a wide distribution of V alleles. On the other hand, strains with low numbers of novel alleles, like the C57BL/6J reference strains, have a very narrow distribution pattern.

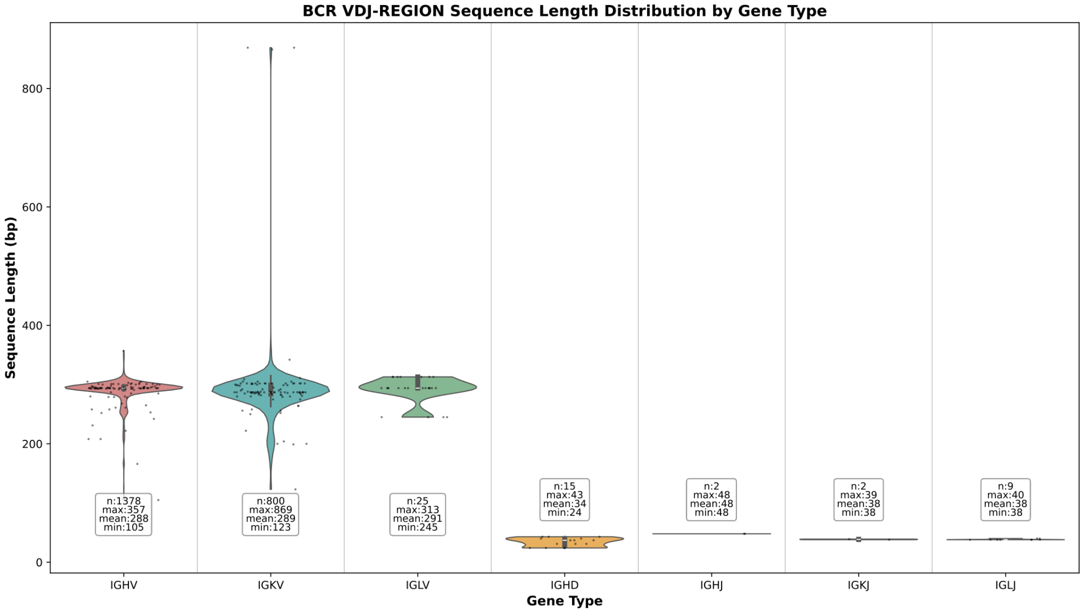


**Figure S5. Distribution of novel IG VDJ-REGION allele sequence lengths by gene type.**

Gene type sequence length distribution, represented as violin plots. The largest sequences and the ones that are the most widely distributed (mean 285 – 296 bp) can be seen in the V genes (IGHV, IGKV, and IGLV). The largest range is observed for the IGHV (105 –357 bp, n=1,065), while for the IGKV there is a pronounced bimodal distribution (123 – 868 bp, n=714), suggesting the existence of both functional and highly diverged alleles. In accordance with the short size of the D segment, IGHD alleles have the smallest mean sequence length (34 bp, range 24 – 43 bp, n=14).

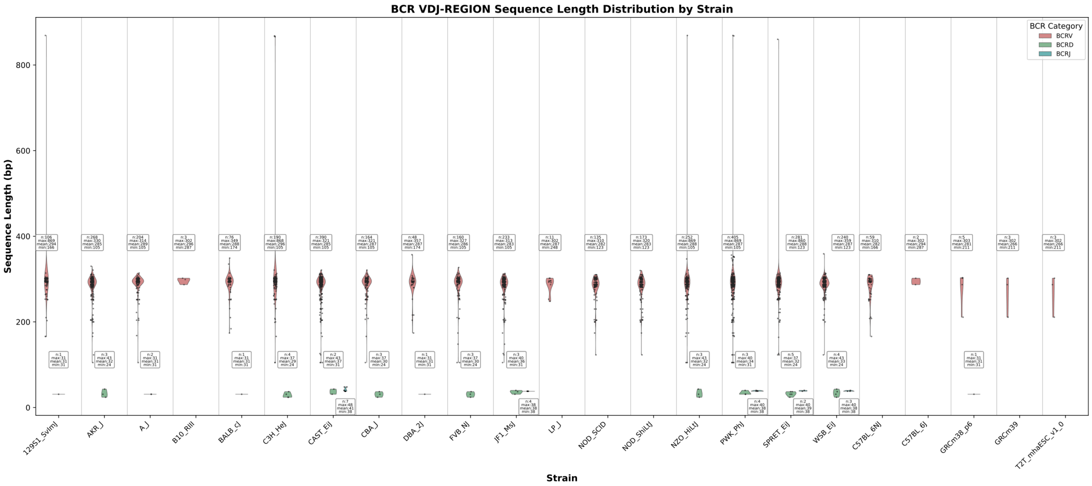


**Figure S6. Distribution of novel IG VDJ-REGION allele sequence lengths by strains.**

Violin plots showing the distribution of the length of novel IG allele sequences in each strain, grouped by BCR type (BCRV: pink, BCRD: light green, BCRJ: blue green). In all strains, V gene alleles are more common at higher lengths (~200 to 400 bp), while D and J gene alleles form dense clusters of shorter lengths at the lower end of the length scale. PWK/PhJ and SPRET/EiJ (*Mus spretus*) strains exhibit the greatest variability in length of V gene alleles, suggesting greater diversity in novel alleles, while strains with fewer novel alleles, such as C57BL/6J, B10.RIII, and LP/J, have small length distributions. However, the low number of D alleles does not prevent these alleles from forming distinct clusters at <50 bp compared to J alleles.

(A)

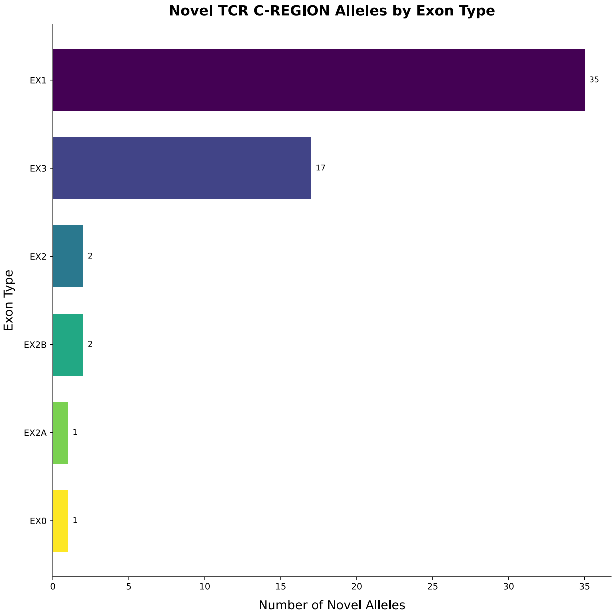


(B)

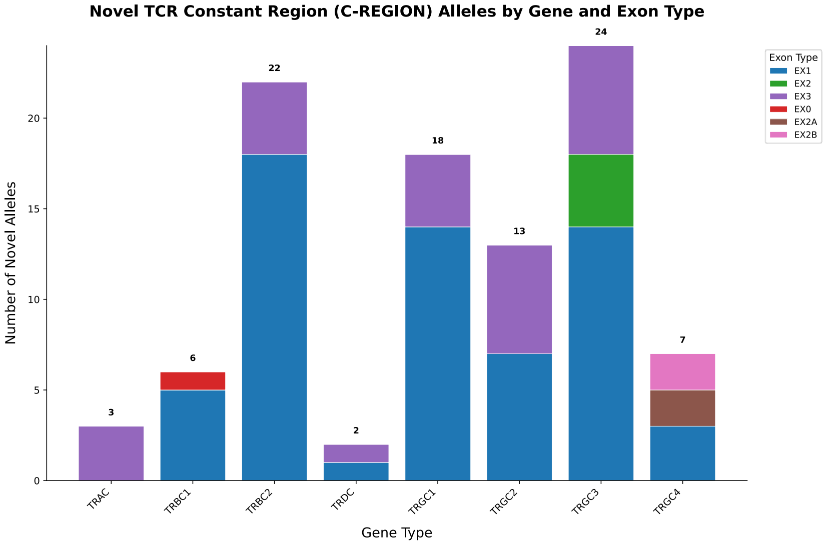


**Figure S7. Distribution of novel constant-region (C-REGION) alleles across the TR constant genes by exon type.**

Novel alleles found within the constant-region (C-REGION) of the TR loci, illustrated for each of the constant genes (TRAC, TRBC1, TRBC2, TRDC, and TRGC1-TRGC4) and divided into their respective exons (EX0, EX1, EX2, EX2A, EX2B, and EX3).

(A)

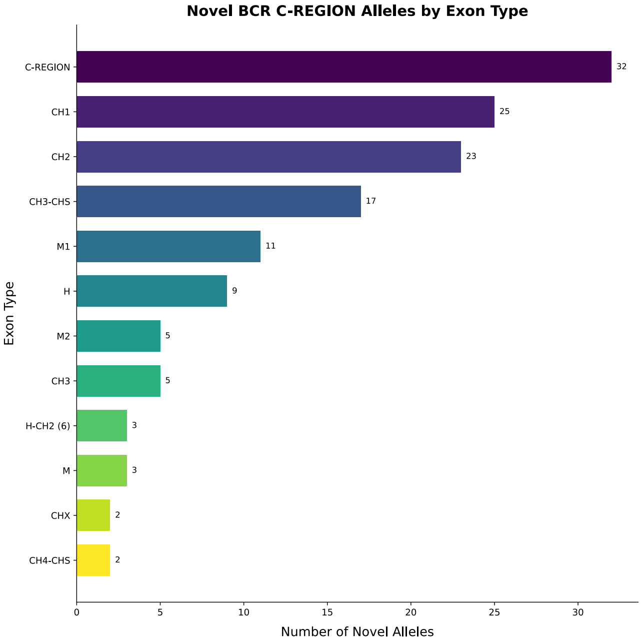


(B)

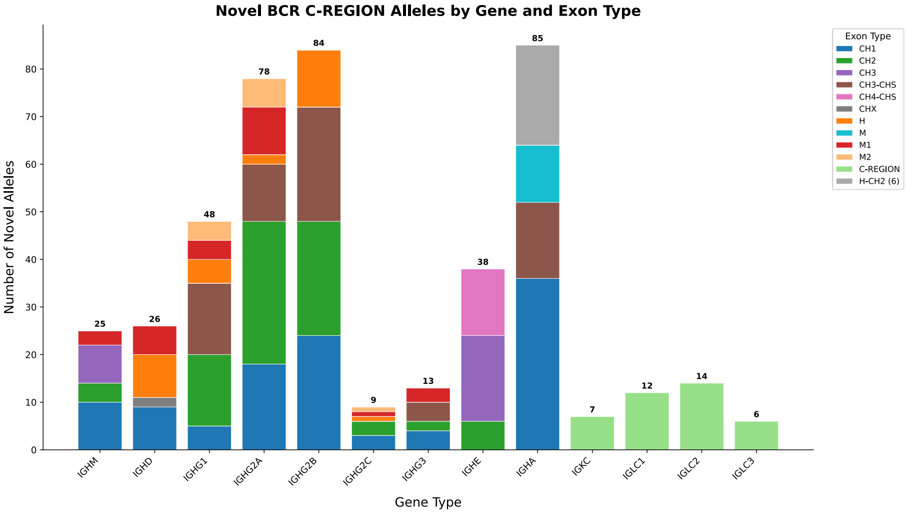


**Figure S8. Distribution of novel constant-region (C-REGION) alleles across the IG constant genes by exon type.**

(A) New alleles identified in the constant region (C-REGION) of the IG loci, showing the number of these new alleles in each of the constant genes from heavy and light chains (IGHM, IGHD, IGHG1, IGHG2A, IGHG2B, IGHG2C, IGHG3, IGHE, IGHA, IGKC, and IGLC1-3), and separated according to their corresponding exons (CH1, CH2, CH3, CH3-CHS, CH4-CHS, CHX, hinge (H), and M1-M2).

(B) Individual contribution to each constant gene exon by each strain for the novel IG C-REGION alleles that have been assigned to individual gene-exon.

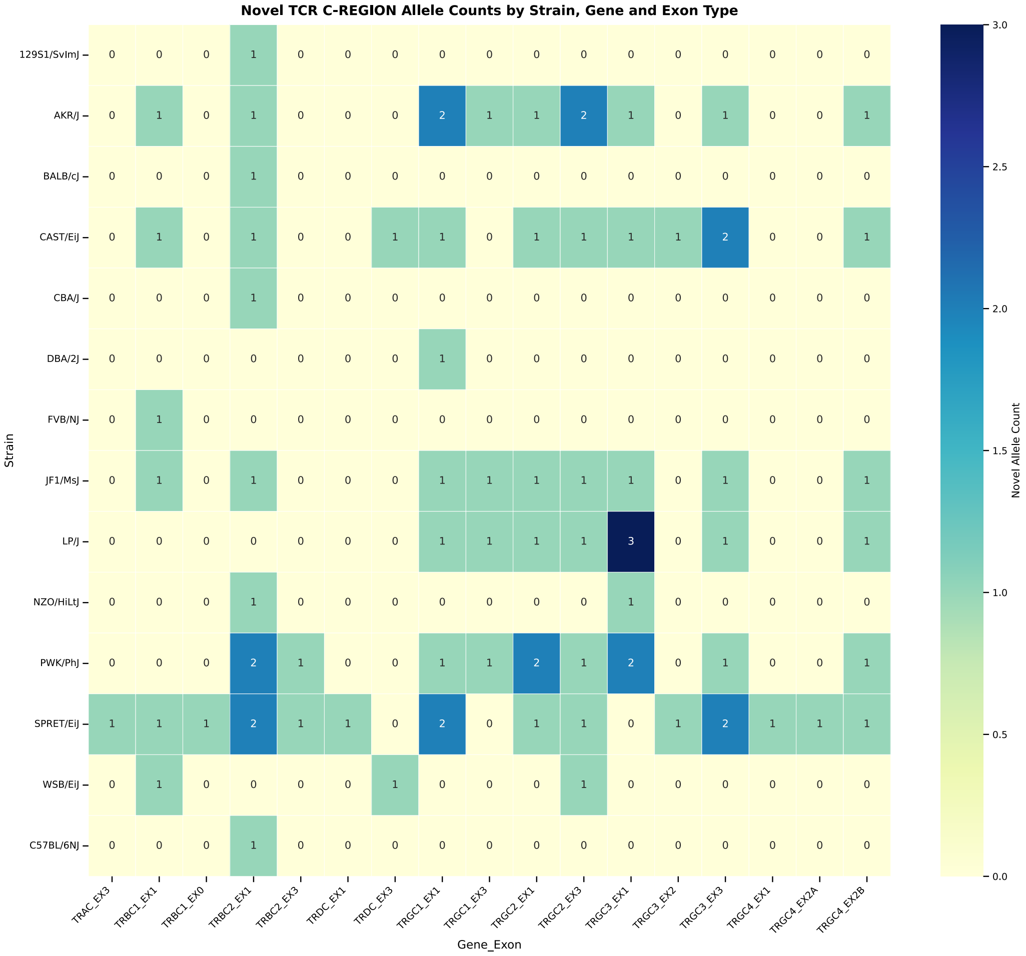


**Figure S9. Heatmap of strain distribution of novel TR constant-region (C-REGION) alleles by gene exon.**

Finding the novel TR C-REGION alleles on a per-strain, classified at the level of individual gene-exon pairs (TRAC_EX3, TRBC1_EX0/EX1, TRBC2_EX1/EX3, TRDC_EX1/EX3, and the TRGC1-TRGC4 exons). The heatmap illustrates the number of novel alleles per constant-gene exon in each mouse strain, thereby pinpointing the exact exon of the TR constant genes harboring novel alleles.

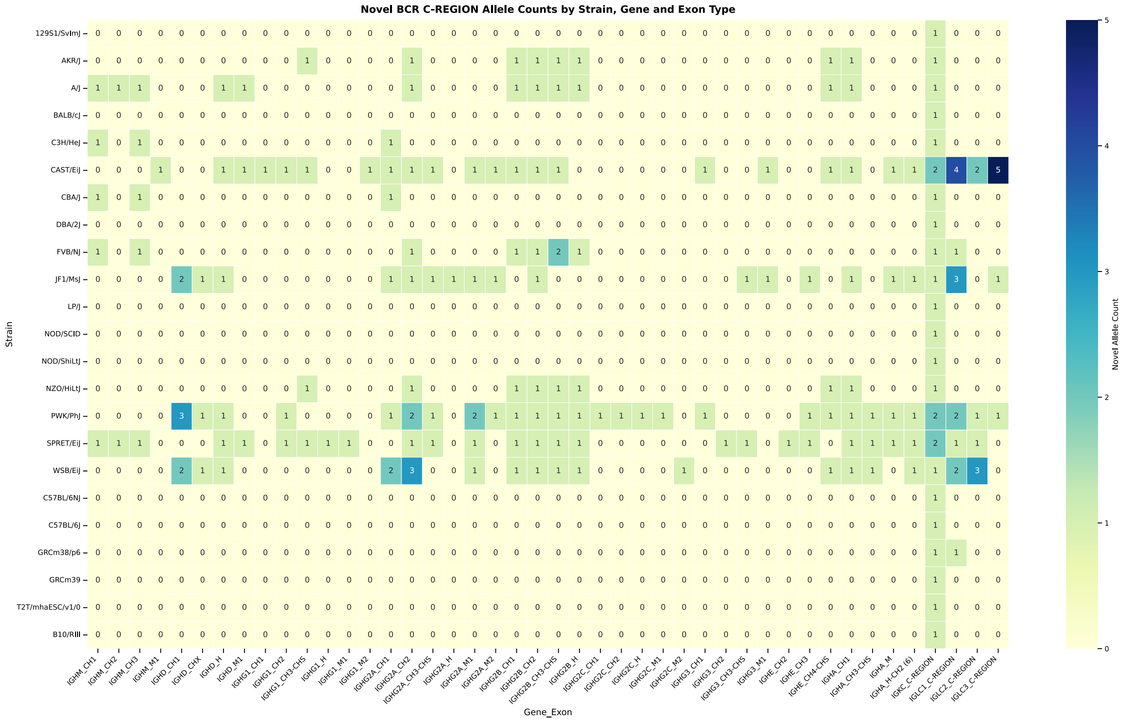


**Figure S10. Heatmap of strain distribution of novel IG constant-region (C-REGION) alleles by gene exon.**

Identification of the novel IG C-REGION alleles in each strain of mice on a gene-exon level (heavy chain exons of IGHM, IGHD, IGHG1, IGHG2A, IGHG2B, IGHG2C, IGHG3, IGHE and IGHA including CH1, CH2, CH3-CHS, hinge (H), and membrane (M) exons along with single C-REGION exon of light chain genes IGKC, IGLC1, IGLC2, and IGLC3). The heatmap shows the frequency of the novel alleles in each constant gene exon in each strain of mice, which will help identify the precise exon of the IG constant genes carrying novel alleles.

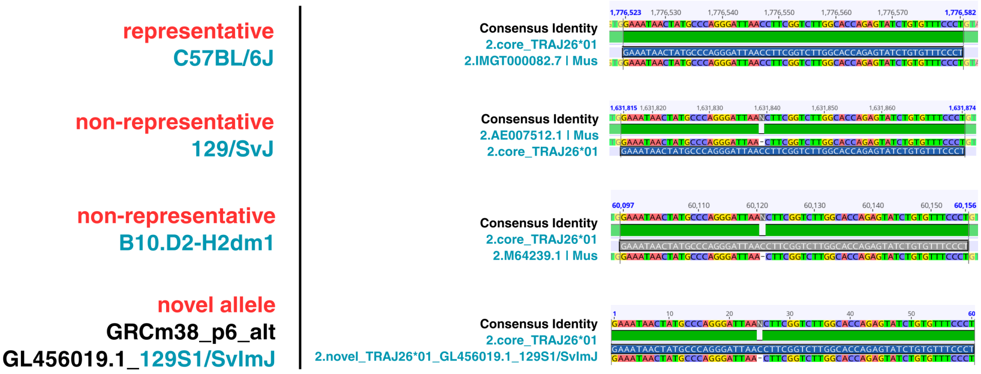


**Figure S11. Identification and validation of a novel *TRAJ26* allele against IMGT/GENE-DB reference and match literature sequences.**

In the top panel, the IMGT/GENE-DB annotation for the allele *TRAJ26*01* is presented, in which the same allele name is used for the IMGT/LIGM-DB reference sequence of the representative strain (C57BL/6J, IMGT000082) and also for the IMGT/LIGM-DB literature sequences of the two non-representative strains (129/SvJ, AE007512; B10.D2-H2dm1, M64239), along with the J-REGION coordinates in all three sequences. In the bottom panel, the J-REGIONs of all three sequences are aligned with respect to the consensus core_*TRAJ26*01*: The sequence of the representative strain C57BL/6J is a perfect match with the consensus, but both non-representative strains (129/SvJ and B10.D2-H2dm1) are different from the consensus by only one nucleotide change. The novel allele identified in this study (GRCm38_p6_alt, GL456019.1 from 129S1/SvImJ) is also a one-base-pair difference sequence and therefore identical to the non-representative strain sequences. It becomes clear from this that even though IMGT includes both the representative and non-representative sequences under a single allele (*TRAJ26*01*), the one-base-pair variant in the non-representative strains is an allele of its own right.

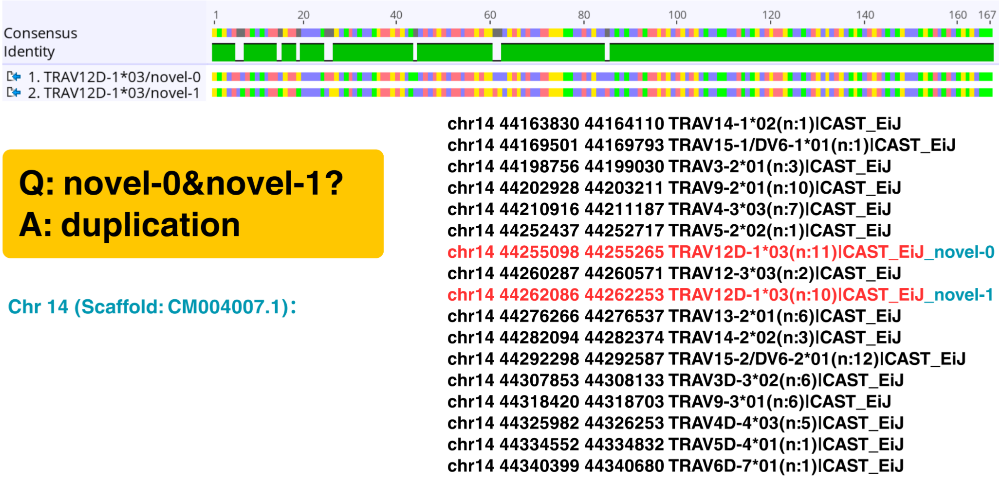


**Figure S12. Two novel *TRAV12D-1*03* alleles in CAST/EiJ arise from a gene duplication.**

Based on the 17 reference strain genome assemblies from the Mouse Genomes Project, two unique alleles of *TRAV12D-1*03* (novel-0 and novel-1) were found in the CAST/EiJ assembly. As shown in the lower figure, the ordered *TRAV* gene annotations in chromosome 14 (scaffold CM004007.1) reveal that novel-0 (chr14:44,255,098-44,255,265) and novel-1 (chr14:44,262,086-44,262,253) occur at two different loci, approximately 7 kb apart in the same *TRAV* region.

**Q: novel-0 in 3 sites ?**
**A: different contigs**

**Chr 14 (Scaffold: CM003947.1):**

```
chr14 46861379 46861656 TRAV7-5*01(n:1)|129S1_SvImJ
chr14 46883634 46883931 TRAV14-1*02(n:17)|129S1_SvImJ
chr14 46932524 46932803 TRAV12D-3*01(n:11,h:24)|129S1_SvImJ
chr14 46955075 46955352 TRAV14D-3/DV8*05(n:16,h:24)|129S1_SvImJ
chr14 47111186 47111463 TRAV7-5*01(n:1)|129S1_SvImJ
chr14 47140427 47140724 TRAV14-1*02(n:17)|129S1_SvImJ
chr14 47173523 47173803 TRAV5-2*01(n:0,h:11)|129S1_SvImJ
chr14 47188480 47188757 TRAV12-3*01(n:12)|129S1_SvImJ
chr14 47190955 47191234 TRAV12D-3*01(n:11,h:24)|129S1_SvImJ
chr14 47415937 47416188 TRAV6-5*03(n:2)|129S1_SvImJ
chr14 47435367 47435644 TRAV7-5*01(n:1)|129S1_SvImJ
chr14 47456383 47456680 TRAV14-1*02(n:17)|129S1_SvImJ
chr14 47499734 47500014 TRAV5-2*01(n:0,h:11)|129S1_SvImJ
chr14 47506045 47506324 TRAV12D-3*01(n:11,h:24)|129S1_SvImJ
```

**Figure S13. A single novel *TRAV7-5*01* allele in 129S1/SvImJ maps to three sites that reflect distinct assembly contigs.**

Using the 17 reference strains available in the Mouse Genomes Project, the novel allele *TRAV7-5*01 (n:1)* was identified at three distinct locations on chromosome 14 (scaffold CM003947.1) in the 129S1/SvImJ genome: chr14:46,861,379–46,861,656, chr14:47,111,186–47,111,463 and chr14:47,435,367–47,435,644. As opposed to duplication, these three identical loci do not represent three real genomic copies of the gene but rather three (redundant/overlapping) contigs in the fragmented assembly, which means that there are duplicates of the same genomic position. It is an example of how sequencing errors may lead to an incorrect estimation of the number of copies of a novel allele and should be differentiated from a real gene duplication.

**chromosome vs. scaffolds**

| | | |
|---|---|---|
| chr1 | CM004215.1 | chr1 |
| chr10 | CM004224.1 | chr10 |
| chr11 | CM004225.1 | chr11 |
| chr12 | CM004226.1 | chr12 |
| chr13 | CM004227.1 | chr13 |
| chr14 | CM004228.1 | chr14 |
| chr15 | CM004229.1 | chr15 |
| chr16 | CM004230.1 | chr16 |
| chr17 | CM004231.1 | chr17 |
| chr18 | CM004232.1 | chr18 |
| chr19 | CM004233.1 | chr19 |
| chr2 | CM004216.1 | chr2 |
| chr3 | CM004217.1 | chr3 |
| chr4 | CM004218.1 | chr4 |
| chr5 | CM004219.1 | chr5 |
| chr6 | CM004220.1 | chr6 |
| chr7 | CM004221.1 | chr7 |
| chr8 | CM004222.1 | chr8 |
| chr9 | CM004223.1 | chr9 |
| chrM | CM004277.1 | n/a |
| chrUn_LVXM01045949v1 | LVXM01045949.1 | scaffold33510 |
| chrUn_LVXM01045950v1 | LVXM01045950.1 | C933953 |
| chrUn_LVXM01045951v1 | LVXM01045951.1 | scaffold9190 |
| chrUn_LVXM01045952v1 | LVXM01045952.1 | scaffold22787 |
| chrUn_LVXM01045953v1 | LVXM01045953.1 | scaffold30710 |
| chrUn_LVXM01045954v1 | LVXM01045954.1 | scaffold30712 |
| chrUn_LVXM01045955v1 | LVXM01045955.1 | scaffold30715 |
| chrUn_LVXM01045956v1 | LVXM01045956.1 | scaffold14928.1 |
| chrUn_LVXM01045957v1 | LVXM01045957.1 | C926123 |
| chrUn_LVXM01045958v1 | LVXM01045958.1 | scaffold31833 |

**assemblies from different strains**

**0 GL456026.2 Mus musculus chromosome 6 genomic contig, GRC reference assembly alternate locus group 129S1/SvImJ**
**2757619384 636141 0**
**0 JH584266.1 Mus musculus chromosome 17 genomic contig, GRC reference assembly alternate locus group NOD/ShiLtJ**
**2812173987 4910976 2**
**0 GL456349.1 Mus musculus chromosome 12 genomic contig, GRC reference assembly alternate locus group RIII**
**2817084963 83612 0**
**0 GL456068.1 Mus musculus chromosome 12 genomic contig, GRC reference assembly alternate locus group BALB/c**
**2774541521 59641 6**
**0 JH584316.1 Mus musculus chromosome 11 genomic contig, GRC reference assembly alternate locus group CAST/Ei**
**2774601162 247497 0**
**0 JH584270.1 Mus musculus chromosome 15 genomic contig, GRC reference assembly alternate locus group 129S7/SvEvBrd-Hprt-b-m2**
**2818869072 89177 0**

**Figure S14. Mapping of chromosome names to scaffold identifiers and recognition of alternate locus contigs derived from different strains.**

The frame ("chromosome vs. scaffolds") contains the map of the relation between chromosome names and their GenBank scaffold accession numbers (such as chr1: CM004215.1; chr14: CM004228.1; chrM: CM004277.1), as well as unplaced scaffolds (chrUn) represented by accession and scaffold names (LVXM01045949-LVXM0104595, allowing genomic hits reported on scaffolds to be resolved to their corresponding chromosomes. In the right panel ("assemblies from different strains"), one can see that some of these sequences are the genomic contigs of the GRC reference assembly alternate-locus-group, taken from different mouse strains, for example, GL456026.2 (chromosome 6, 129S1/SvImJ), JH584266.1 (chromosome 17, NOD/ShiLtJ), GL456349.1 (chromosome 12, RIII), GL456068.1, (chromosome 12, BALB/c), JH584316.1(chromosome 11, CAST/Ei), JH584270.1(chromosome 15, 129S7/SvEvBrd-Hprt-b-m2), each with its accession number and coordinates.

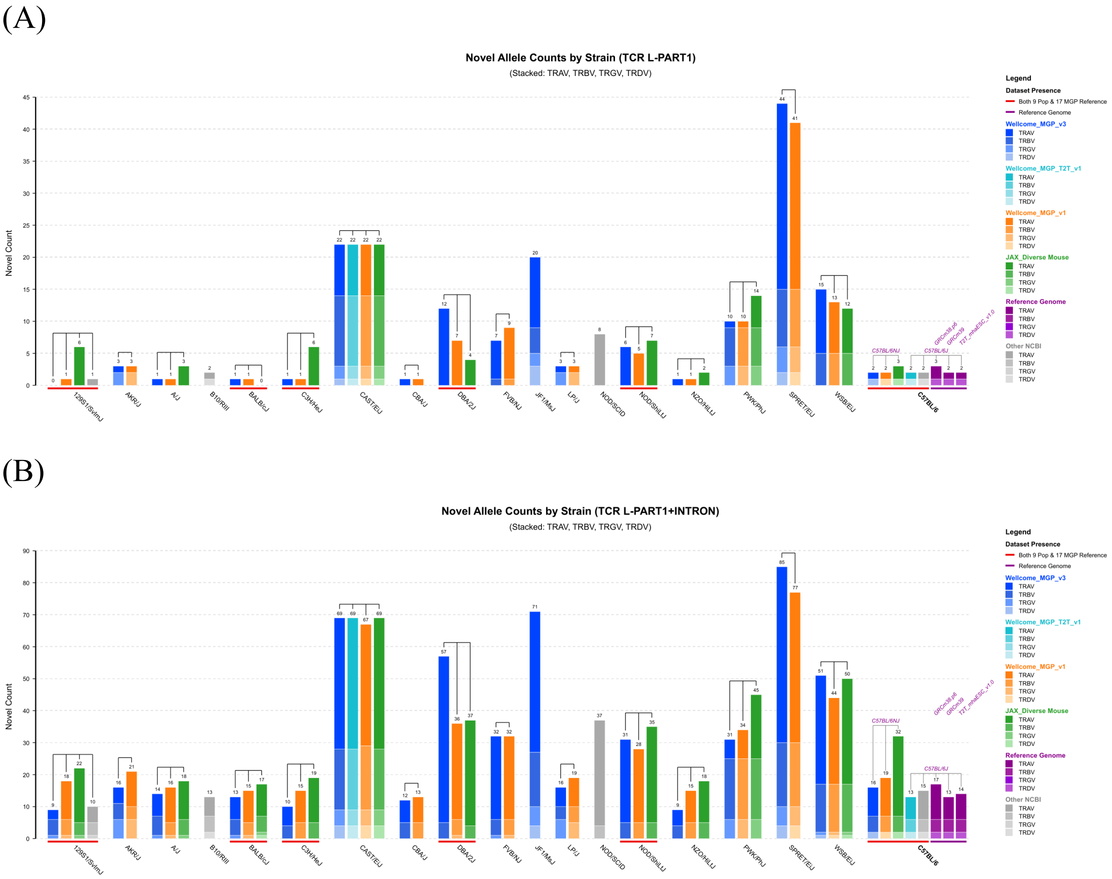


**Figure S15. Novel allele counts in mouse strains for TR leader peptides regions.**

(A) Novel TR leader-peptide (L-PART1) alleles found for each strain separated into V-gene classes (TRAV, TRBV, TRGV, and TRDV). The strains are color coded according to the data source used: the eight common inbred strains (red, orange, and pink), the sixteen reference strains (blue, green, and teal), the three C57BL/6J reference assemblies (purple, yellow, and light purple), and other NCBI data sets (gray); the strains shared by both the common and reference strains are circled in purple.

(B) Novel TR leader-peptide (L-PART1+INTRON) alleles per strain (TRAV, TRBV, TRGV, and TRDV), colored the same as before. The presence of the intron greatly enhances the number of novel alleles when compared to L-PART1 alone, because of the increase in sequence diversity present in the leader intron region. In both figures, the wild-derived strains—especially the *Mus spretus* strain SPRET/EiJ, along with PWK/PhJ, WSB/EiJ, CAST/EiJ and JF1/MsJ—have the highest number of novel leader-region alleles, while the classical inbred strains and the genome references have relatively few.

(A)

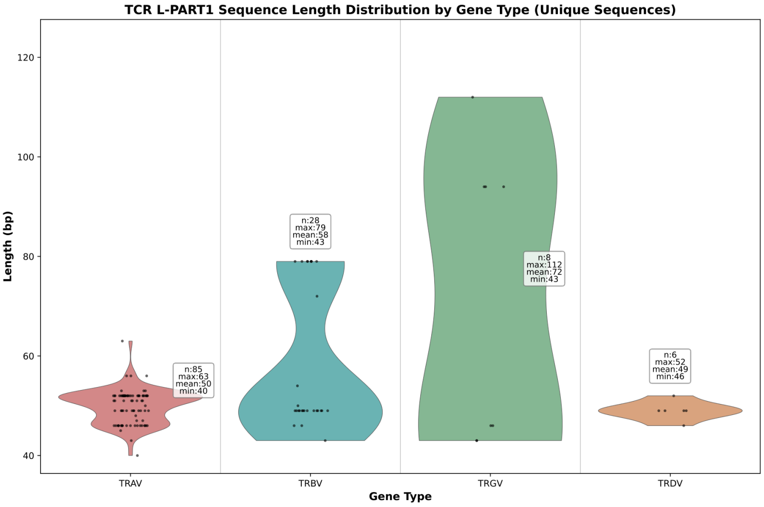


(B)

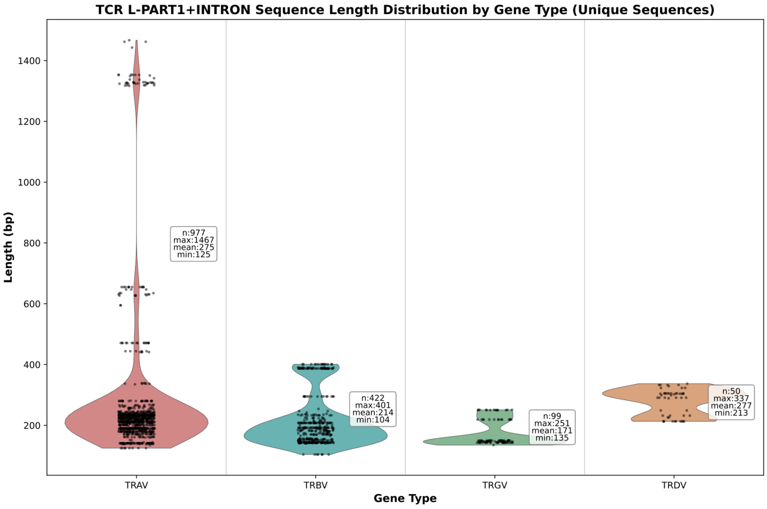


**Figure S16. Distribution of novel TR leader peptides regions allele sequence lengths by gene type.**

(A) TR L-PART1 (only first leader exon). Leader exon sequences have short lengths and narrow distributions, with average lengths between 43 and 72 bp (TRAV: n = 65, mean 50, range 43–53; TRBV: n = 20, mean 59, range 43–79; TRGV: n = 6, mean 72, range 43–112; TRDV: n = 5, mean 49, range 46–52). TRGV shows the broadest spread and the longest L-PART1 sequences.

(B) TR L-PART1+INTRON (first leader exon including the intervening intron). The inclusion of the intron leads to a marked increase in both the number of different sequences and their lengths, and wider distributions (TRAV: n = 977, mean 275, range 125–1467; TRBV: n = 422, mean 214, range 104–401; TRGV: n = 99, mean 171, range 135–251; TRDV: n = 50, mean 277, range 213–337). The sequence TRAV has a pronounced tail on the right hand side that extends past 1400 bp.

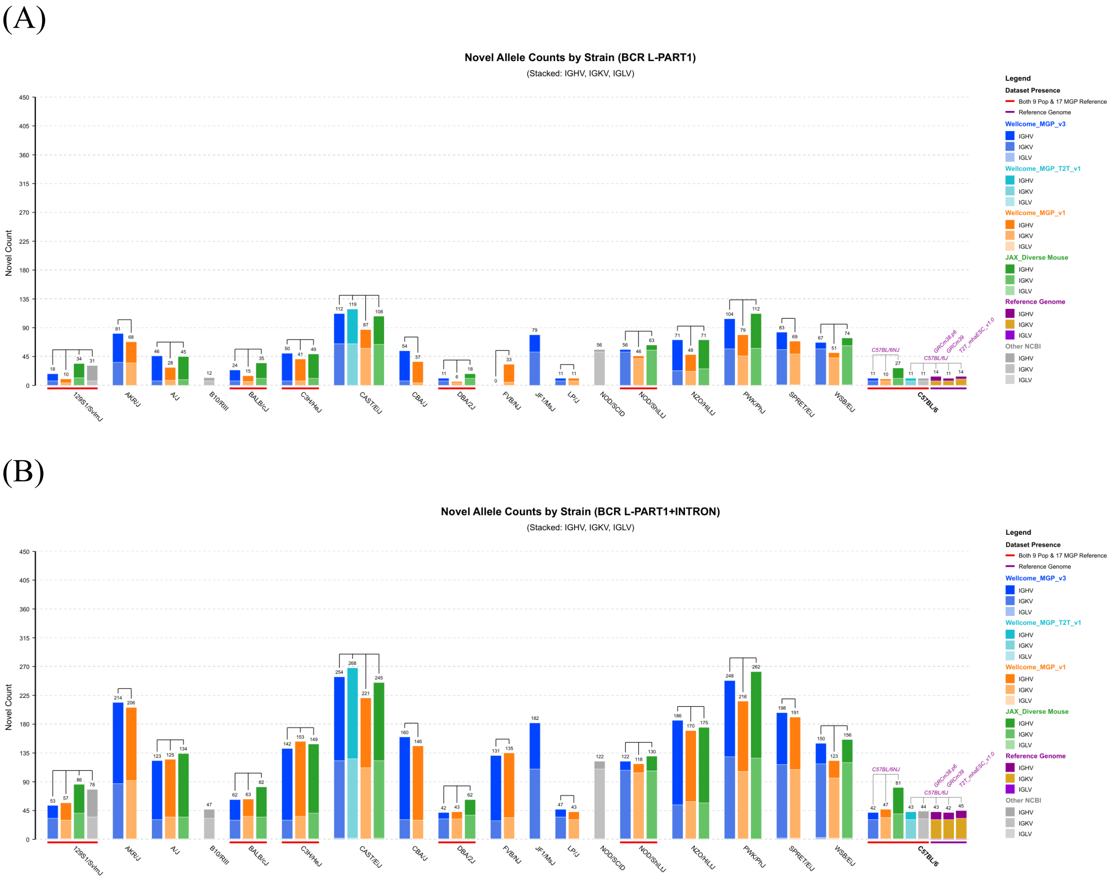


**Figure S17. Novel allele counts in mouse strains for IG leader peptides regions.**

(A) Novel IG leader-peptide (L-PART1) alleles identified for each strain and categorized by V-gene class (IGHV, IGKV and IGLV). Strains are color-coded based on the source of their data: Eight common inbred strains (red, orange and pink), sixteen reference strains (blue, green and teal), three C57BL/6J reference assemblies (purple, yellow and light purple) and other NCBI data (grey). Common strains and reference strains that appear in both categories are circled in purple.

(B) Novel IG leader-peptide (L-PART1+INTRON) alleles per strain (IGHV, IGKV and IGLV) in the same colors as in (A). The inclusion of the intron causes an alteration in the allele counts in relation to L-PART1, due to the extra diversity present in the leader intron.

(A)

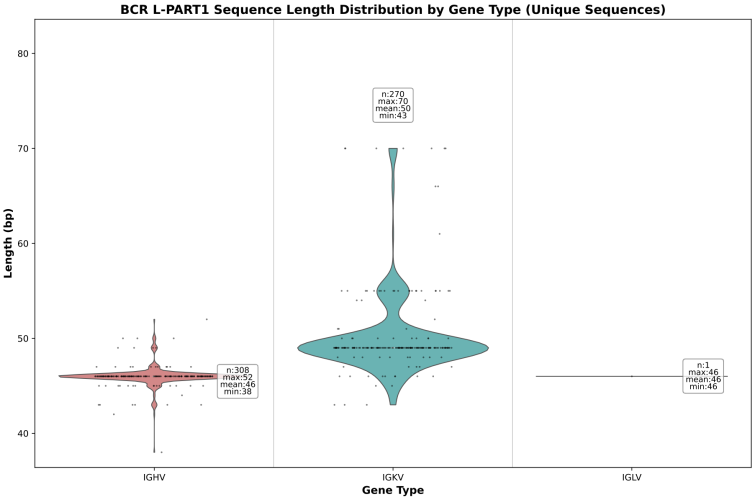


(B)

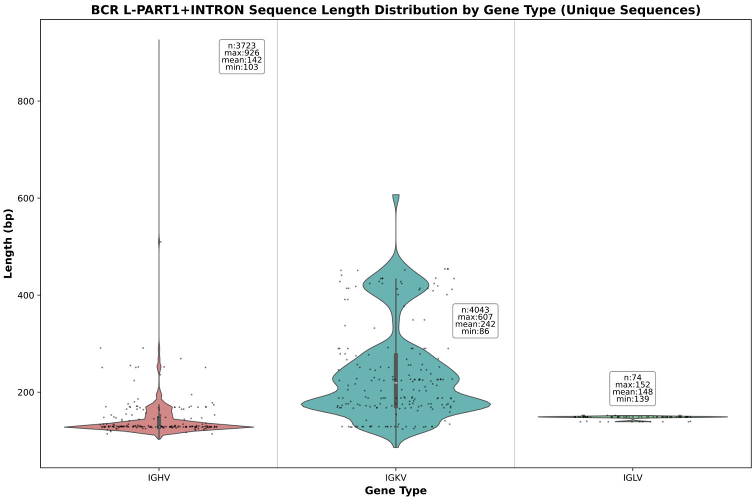


**Figure S18. Distribution of novel IG leader peptides regions allele sequence lengths by gene type.**

(A) IG L-PART1 (only the first leader exon). The leader-exon sequences are very small and clustered within about 46 to 49 bp (IGHV: n = 260, average 46, range 38-52; IGKV: n = 260, average 49, range 43-70; IGLV: n = 1, 46 bp). The largest variation and the largest L-PART1 is observed in IGKV, while IGLV had one unique leader.

(B) IG L-PART1+INTRON (consists of the first exon and the intervening intron). The inclusion of the intron makes the number of unique sequences as well as their sizes much larger, with broader distribution ranges (IGHV: n=2368, average size 143, size range 103-926; IGKV: n=2716, average size 240, size range 86-607; IGLV: n=47, average size 148, size range 139-152). In the case of IGHV, there is a long right tail which extends beyond 900 bp, reflecting substantial variation in intron length captured within the leader region.

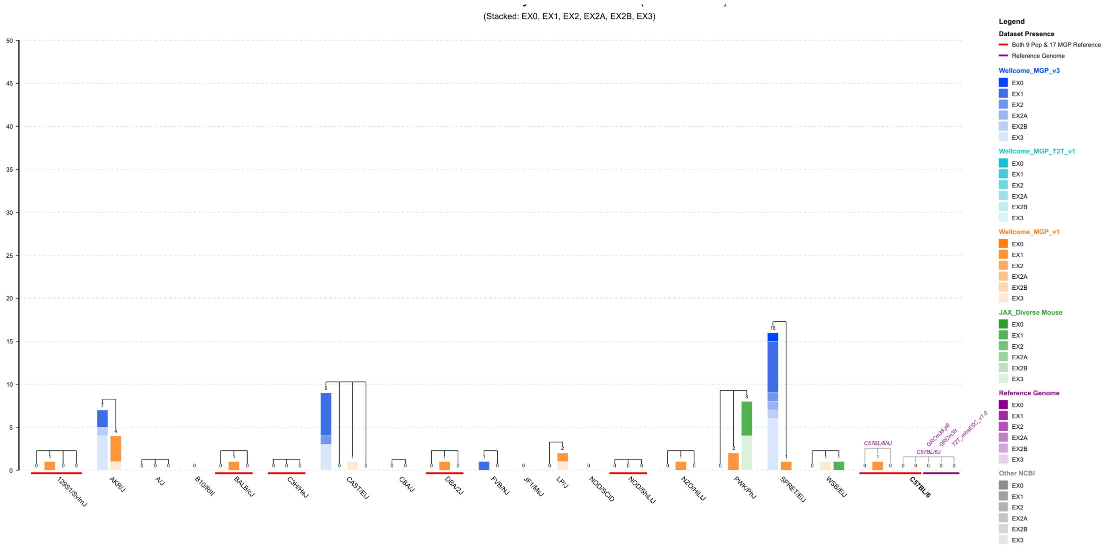


**Figure S19. Number of novel alleles in the mouse strain for TR constant region at the exon level.**

Number of novel TR constant region (C-REGION) alleles per strain (Y axis) by constant gene exon (EX0, EX1, EX2, EX2A, EX2B, EX3). Strains are color coded by data set (eight common inbred strains: red, orange, pink; sixteen reference strains: blue, green, teal; three C57BL/6J reference assemblies: purple, yellow, light purple; other NCBI data sets: grey), while strains without bars have zero novel alleles. For the exons, novel alleles come almost exclusively from EX1 (31 of 58) and EX3 (21) with little contribution from the others (≤2). The EX1/EX3 pattern is largely driven by a few strains: the strain contributing the most is the *Mus spretus* strain SPRET/EiJ (17 total; EX1=7, EX3=6), followed by AKR/J (11; EX1=5, EX3=5), PWK/PhJ (10; EX1=6, EX3=4) and CAST/EiJ (10; EX1=5, EX3=4). All the other strains have at most 2 novel alleles, and the classical inbred strains, the C57BL/6J reference assemblies and the other NCBI data sets have almost none.

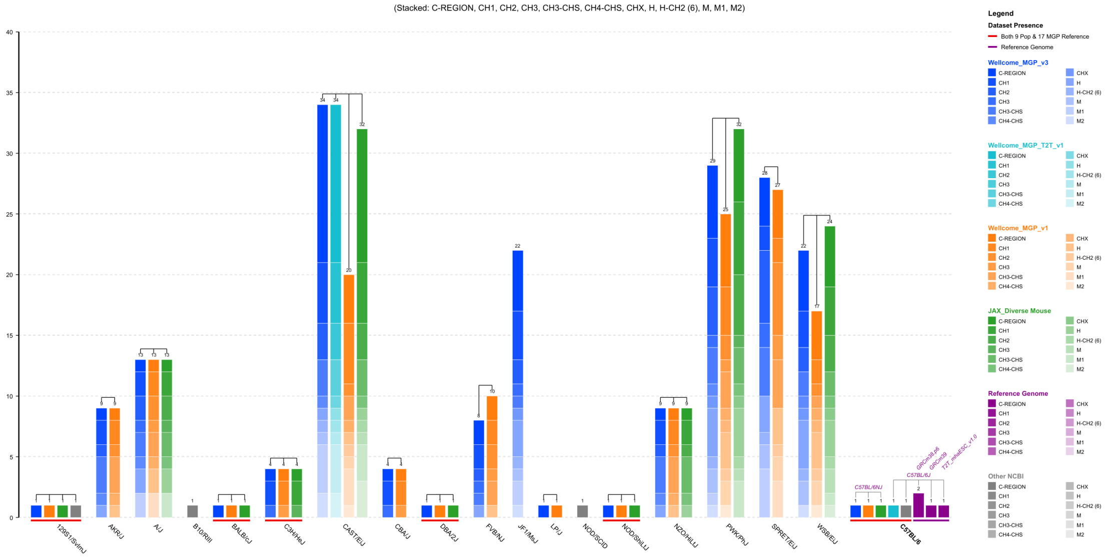


**Figure S20. Number of novel alleles in the mouse strain for IG constant region at the exon level.**

Number of novel IG constant-region (C-REGION) alleles per strain (y-axis), categorized according to constant-gene exon (C-REGION, CH1, CH2, CH3, CH3-CHS, CH4-CHS, CHX, H, H-CH2 (6), M, M1, M2). Strains are colored based on data source (eight common inbred strains: red, orange, pink; sixteen reference strains: blue, green, teal; three C57BL/6J reference assemblies: purple, yellow, light purple; other NCBI datasets: grey), and strains that have no bar yielded no novel alleles. The novel alleles at the exon level are quite evenly distributed across exons, as opposed to a few: the largest group is light chain C-REGION (129 out of 494 total; the single exon of IGKC and IGLC), whereas for the heavy chain, the most affected is CH2 (81), followed by H-CH2 (6) (58), CH3-CHS (55) and CH3 (47), and the rest contribute less (≤34 each). This pattern is largely due to the presence of a few strains: CAST/EiJ has contributed the most (120), followed by PWK/PhJ (86), WSB/EiJ (63) and the *Mus spretus* strain SPRET/EiJ (55), and then A/J (39) and NZO/HiLtJ (27); all others contribute ≤22 each, and the C57BL/6J reference assemblies and other NCBI datasets almost none (≤4 each, mostly light-chain C-REGION).

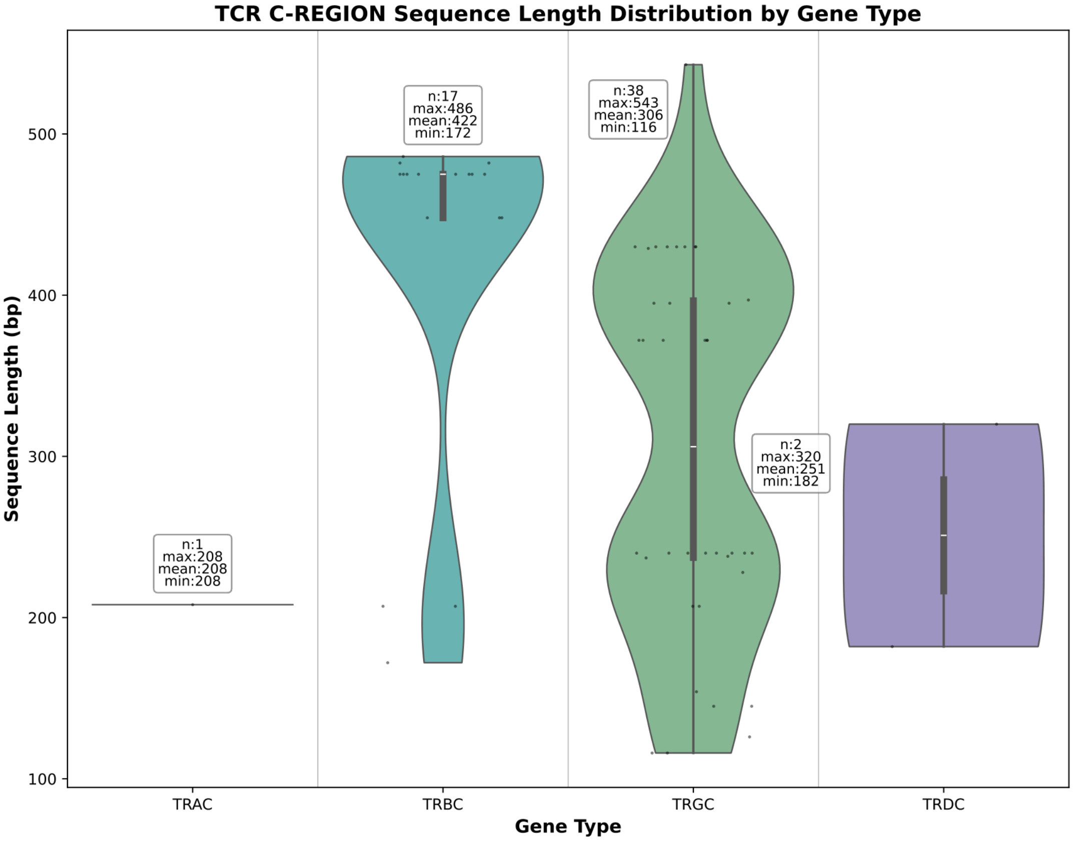


**Figure S21. Distribution of novel TR C-REGION allele sequence lengths by gene type.**

The length distribution (in base pairs [bp]; y-axis) of unique novel TR constant-region sequences categorized by constant-gene class (TRAC, TRBC, TRGC, and TRDC; x-axis), where unique sequences are marked as points on the graph while the distribution for each constant-gene class includes the number of sequences (n), the maximum, average and minimum length of these sequences. The differences in these distributions are significant, as shown by the following data: TRAC contains one sequence only ($n = 1$, length 208 bp); TRBC sequences are rather long and concentrated ($n = 17$, average 422, range 172–486); TRGC has the highest number of sequences with the widest distribution ($n = 38$, average 306, range 116–543); and TRDC consists of two sequences only ($n = 2$, average 251, range 182–320). Therefore, TRGC provides the largest number and range of novel TR constant region alleles.

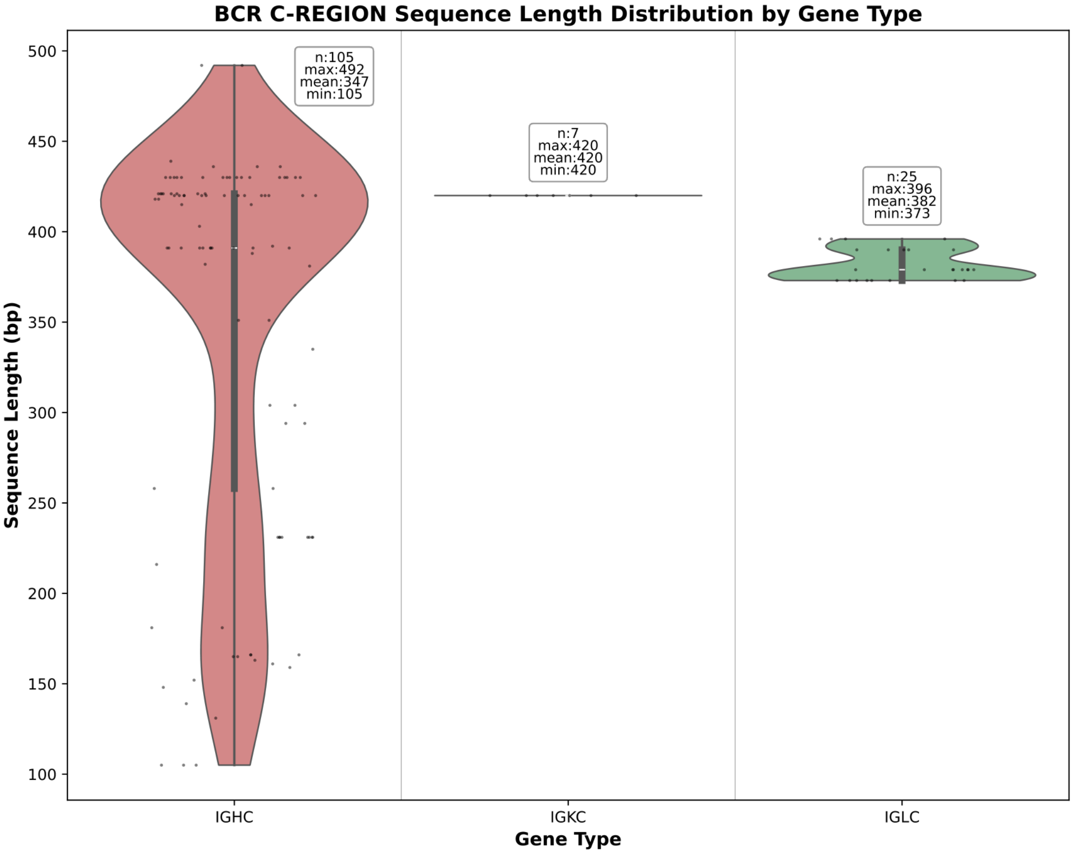


**Figure S22. Distribution of novel IG C-REGION allele sequence lengths by gene type.**

The length distribution (in bp; y-axis) of unique novel sequences of the IG constant region, classified into three types (IGHC, IGKC and IGLC; x-axis), with each individual unique sequence plotted as a jittered point and the summary box for each class indicating the number of sequences (n), maximum, mean and minimum lengths. Length distributions of the constant regions of the heavy and light chain genes are clearly very different, with IGHC having by far the greatest number of sequences and the widest multimodal distribution (n = 105, mean = 347 bp, range = 105-492 bp), consistent with the presence of several exons contributing to the constant region of heavy chains; IGKC is represented by a few sequences of essentially equal length (n = 7, all 420 bp); and IGLC has relatively few sequences which form a tight cluster (n = 25, mean = 382 bp, range = 373-396 bp).

(A)

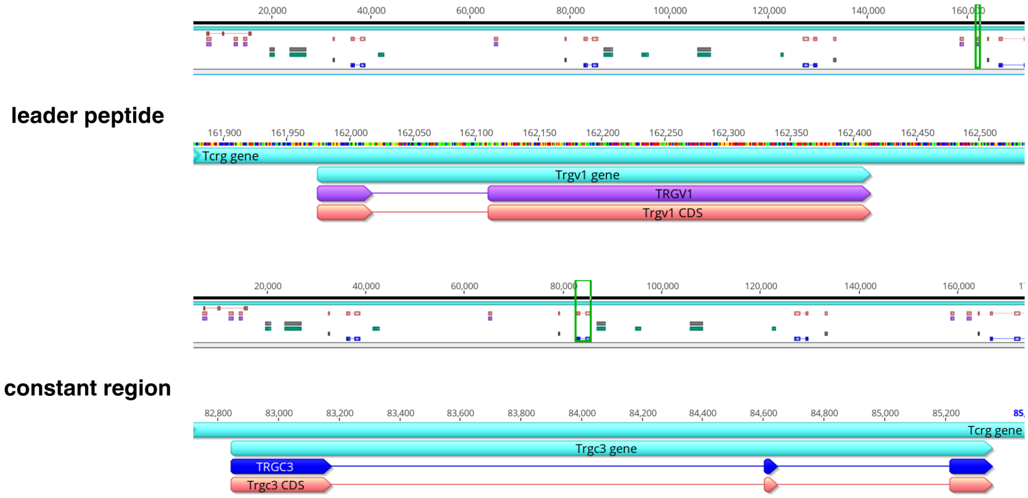


(B)

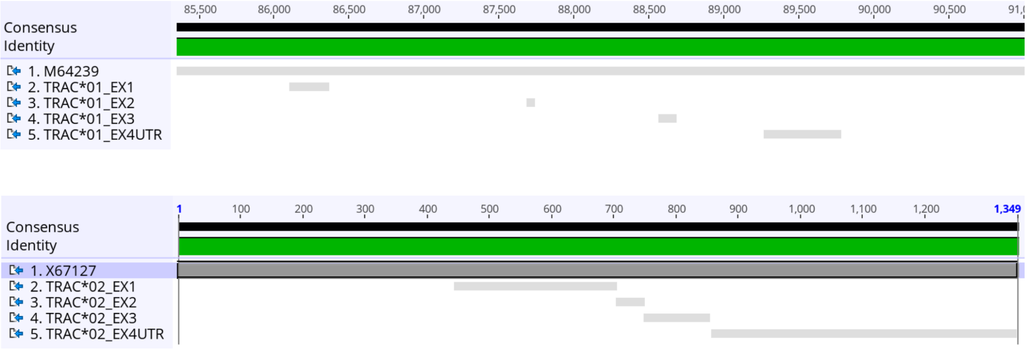


**Figure S23. Validation of genomic sequences of IMGT leader (L) and constant (C) region alleles against GRCm39, showing gDNA- and cDNA-derived alleles.**

(A) Target types present on the Tcrg locus: (i) Leader region of V-gene (Trgv1; the missing portion in TRGV1 is a leader intron) and (ii) Constant region of C-gene (Trgc3), both marked by green boxes.

(B) Alignments for different alleles of TRAC and their types: *TRAC*01* (M64239, genomic DNA) as split exons due to presence of introns and *TRAC*02* (X67127, cDNA) maps as one contiguous intron-less transcript.

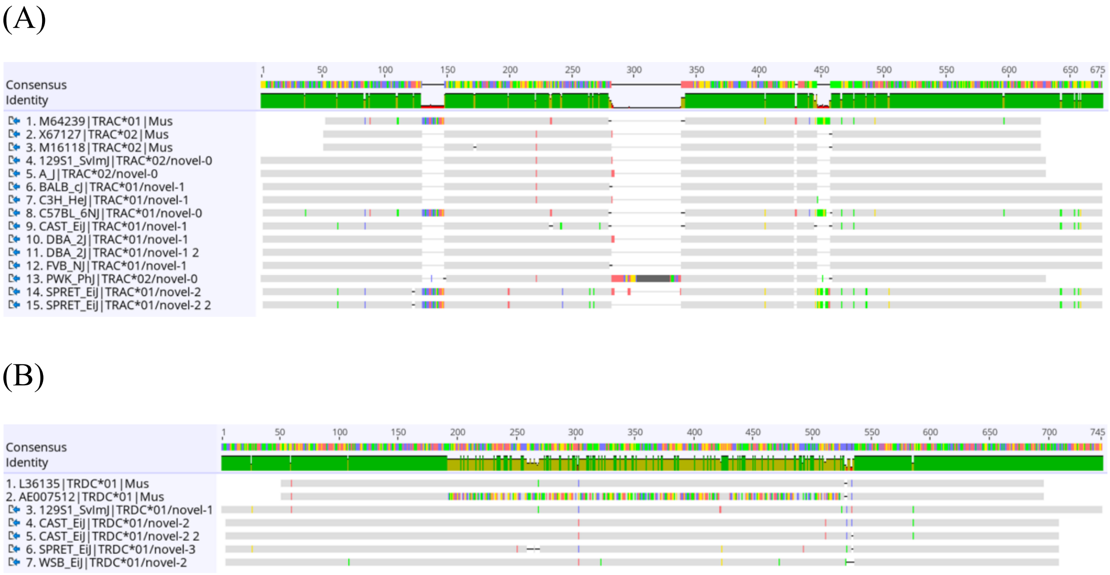


**Figure S24. Alignment of novel alleles of constant regions to confirm mapping to the same region prior to probe design**

Comparing the novel alleles of the TR C-REGION to their respective IMGT reference sequences, where the track showing the consensus identity was placed on top, served to verify that the novel alleles are located within the same segment of the constant gene; after confirmation, the novel alleles are then considered for probe design.

(A) TRAC: cites M64239 (TRAC*01) and X67127/M16118 (TRAC*02) along with new alleles discovered in several strains (such as 129S1/SvImJ, A/J, BALB/cJ, C3H/HeJ, C57BL/6NJ, CAST/EiJ, DBA/J, FVB/NJ, PWK/PhJ and SPRET/EiJ).

(B) TRDC: refers to L36135 and AE007512 (TRDC*01) along with novel alleles of 129S1/ SvImJ, CAST/EiJ, SPRET/EiJ and WSB/EiJ.

### Supplementary Tables

**Table S1. Exon structure of constant region genes for the mouse TR and IG loci**

| Category | Gene | Exon Count | Exons |
|---|---|---|---|
| **TRAC** | TRAC | 4 | EX1,EX2,EX3,EX4UTR |
| **TRBC** | TRBC1 | 5 | EX0,EX1,EX2,EX3,EX4 |
| | TRBC2 | 4 | EX1,EX2,EX3,EX4 |
| **TRDC** | TRDC | 4 | EX1,EX2,EX3,EX4UTR |
| **TRGC** | TRGC1 | 3 | EX1,EX2,EX3 |
| | TRGC2 | 3 | EX1,EX2,EX3 |
| | TRGC3 | 3 | EX1,EX2,EX3 |
| | TRGC4 | 4 | EX1,EX2A,EX2B,EX3 |

| Category | Gene | Exon Count | Exons |
|---|---|---|---|
| **IGHC** | IGHA | 4 | CH1,H-CH2,CH3-CHS,M |
| **IGHC** | IGHD | 7 | CH1,H,CH3,CHS,CHX,M1,M2 |
| **IGHC** | IGHE | 6 | CH1,CH2,CH3,CH4-CHS,M1,M2 |
| **IGHC** | IGHG1 | 6 | CH1,H,CH2,CH3-CHS, M1,M2 |
| | IGHG2A | 6 | CH1,H,CH2,CH3-CHS, M1,M2 |
| | IGHG2B | 6 | CH1,H,CH2,CH3-CHS, M1,M2 |
| | IGHG2C | 6 | CH1,H,CH2,CH3-CHS, M1,M2 |
| | IGHG3 | 6 | CH1,H,CH2,CH3-CHS, M1,M2 |
| **IGHC** | IGHM | 6 | CH1,CH2,CH3,CH4-CHS,M1,M2 |
| **IGKC** | IGKC | 1 | C-REGION |
| **IGLC** | IGLC1 | 1 | C-REGION |
| | IGLC2 | 1 | C-REGION |
| | IGLC3 | 1 | C-REGION |
| | IGLC4 | 1 | C-REGION |

Constant regions of the mouse T cell receptor (TR) loci that include the alpha (TRAC), beta (TRBC1 and TRBC2), delta (TRDC), and gamma (TRGC1-TRGC4) chains. For (IG) loci, including the heavy chain (IGHC: IGHA, IGHD, IGHE, IGHG1, IGHG2A, IGHG2B, IGHG2C, IGHG3, and IGHM), the kappa chain (IGKC), and the lambda chain (IGLC1-IGLC4). The number of exons and the exon composition for each gene are listed. The table was compiled and curated with reference to IMGT/GeneTables.

### Table S2. Genome assemblies of mouse strains (*Mus musculus* and *Mus spretus*)

| Strain | Accession | Scaffold | Category | Platform |
| --- | --- | --- | --- | --- |
| **129S1/SvImJ** | GCA_921998555.2 | 179 | Wellcome_MGP_v3 | Pacbio(2022) |
| | GCA_921998555.1 | 188 | Wellcome_MGP_v2 | Pacbio(2021) |
| | GCA_001624185.1 | 7,153 | Wellcome_MGP _v1 | Illumina(2016) |
| | GCA_052575565.1 | 37 | NICHD/NIH | PacBio Sequel; Oxford Nanopore PromethION(2021) |
| | GCA_029255695.1 | 2402 | JAX_ Diverse Mouse | PacBio Sequel II(2023) |
| **AKR/J** | GCA_922000895.2 | 194 | Wellcome_MGP_v3 | Pacbio(2022) |
| | GCA_922000895.1 | 222 | Wellcome_MGP_v2 | Pacbio(2021) |
| | GCA_001624295.1 | 5952 | Wellcome_MGP _v1 | Illumina(2016) |
| **A/J** | GCA_921998355.2 | 158 | Wellcome_MGP_v3 | Pacbio(2022) |
| | GCA_921998355.1 | 165 | Wellcome_MGP_v2 | Pacbio(2021) |
| | GCA_001624215.1 | 4687 | Wellcome_MGP _v1 | Illumina(2016) |
| | GCA_029255665.1 | 2320 | JAX_ Diverse Mouse | PacBio Sequel II(2023) |
| **B10.RIII** | GCA_030265425.1 | 41 | National Eye Institute | PacBio Sequel II; Bionano Saphyr; Illumina NovaSeq(2023) |
| **BALB/cJ** | GCA_921997145.2 | 209 | Wellcome_MGP_v3 | Pacbio(2022) |
| | GCA_921997145.1 | 214 | Wellcome_MGP_v2 | Pacbio(2021) |
| | GCA_001632525.1 | 3824 | Wellcome_MGP _v1 | Illumina(2016) |
| | GCA_029237485.1 | 1731 | JAX_ Diverse Mouse | PacBio Sequel II(2023) |
| **C3H/HeJ** | GCA_921997125.2 | 170 | Wellcome_MGP_v3 | Pacbio(2022) |
| | GCA_921997125.1 | 176 | Wellcome_MGP_v2 | Pacbio(2021) |
| | GCA_001632575.1 | 4068 | Wellcome_MGP _v1 | Illumina(2016) |
| | GCA_029237405.1 | 3331 | JAX_ Diverse Mouse | PacBio Sequel II(2023) |
| **CAST/EiJ** | GCA_921999005.2 | 146 | Wellcome_MGP_v3 | Pacbio(2022) |
| | GCA_921999005.1 | 151 | Wellcome_MGP_v2 | Pacbio(2021) |
| | GCA_001624445.1 | 2976 | Wellcome_MGP _v1 | Illumina(2016) |
| | GCA_029237265.1 | 1629 | JAX_ Diverse Mouse | PacBio Sequel |

| | | | | |
|---|---|---|---|---|
| | | | | II(2023) |
| | GCA_964188545.1 | 338 | Wellcome_MGP_T2T_v1 | Pacbio, ONT(2024) |
| **CBA/J** | GCA_921998905.2 | 142 | Wellcome_MGP_v3 | Pacbio(2022) |
| | GCA_921998905.1 | 146 | Wellcome_MGP_v2 | Pacbio(2021) |
| | GCA_001624475.1 | 5465 | Wellcome_MGP _v1 | Illumina(2016) |
| **DBA/2J** | GCA_921998315.2 | 351 | Wellcome_MGP_v3 | Pacbio(2022) |
| | GCA_921998315.1 | 353 | Wellcome_MGP_v2 | Pacbio(2021) |
| | GCA_001624505.1 | 4104 | Wellcome_MGP _v1 | Illumina(2016) |
| | GCA_029234015.1 | 1922 | JAX_ Diverse Mouse | PacBio Sequel II(2023) |
| **FVB/NJ** | GCA_921998635.2 | 375 | Wellcome_MGP_v3 | Pacbio(2022) |
| | GCA_921998635.1 | 384 | Wellcome_MGP_v2 | Pacbio(2021) |
| | GCA_001624535.1 | 5012 | Wellcome_MGP _v1 | Illumina(2016) |
| **LP/J** | GCA_947599735.1 | 427 | Wellcome_MGP_v3 | Pacbio(2022) |
| | GCA_001632615.1 | 3498 | Wellcome_MGP _v1 | Illumina(2016) |
| **NOD/SCID** | GCA_031763685.1 | 281 | JSR Life Sciences | PacBio Sequel; Bionano(2023) |
| **NOD/ShiLtJ** | GCA_921998325.2 | 167 | Wellcome_MGP_v3 | Pacbio(2022) |
| | GCA_921998325.1 | 176 | Wellcome_MGP _v2 | Pacbio(2021) |
| | GCA_001624675.1 | 5543 | Wellcome_MGP _v1 | Illumina(2016) |
| | GCA_029234005.1 | 3115 | JAX_ Diverse Mouse | PacBio Sequel II(2023) |
| **NZO/HiLtJ** | GCA_947593165.1 | 382 | Wellcome_MGP_v3 | Pacbio(2022) |
| | GCA_001624745.1 | 7021 | Wellcome_MGP _v1 | Illumina(2016) |
| | GCA_029233705.1 | 1910 | JAX_ Diverse Mouse | PacBio Sequel II(2023) |
| **PWK/PhJ** | GCA_921998335.2 | 208 | Wellcome_MGP_v3 | Pacbio(2022) |
| | GCA_921998335.1 | 211 | Wellcome_MGP _v2 | Pacbio(2021) |
| | GCA_001624775.1 | 3140 | Wellcome_MGP _v1 | Illumina(2016) |
| | GCA_029233695.1 | 2502 | JAX_ Diverse Mouse | PacBio Sequel II(2023) |
| **SPRET/EiJ** | GCA_921997135.2 | 138 | Wellcome_MGP _v3 | Pacbio(2022) |
| | GCA_921997135.1 | 194 | Wellcome_MGP _v2 | Pacbio(2021) |
| | GCA_001624865.1 | 5403 | Wellcome_MGP _v1 | Illumina(2016) |
| **WSB/EiJ** | GCA_921998345.2 | 231 | Wellcome_MGP _v3 | Pacbio(2022) |
| | GCA_921998345.1 | 250 | Wellcome_MGP _v2 | Pacbio(2021) |
| | GCA_001624835.1 | 2238 | Wellcome_MGP _v1 | Illumina(2016) |

| | | | | |
| --- | --- | --- | --- | --- |
| | GCA_029233295.1 | 2019 | JAX_ Diverse Mouse | PacBio Sequel II(2023) |
| **JF1/MsJ** | GCA_921999095.2 | 1398 | Wellcome_MGP _v3 | Pacbio(2022) |
| | GCA_921999095.1 | 1396 | Wellcome_MGP _v2 | Pacbio(2021) |
| **C57BL/6NJ** | GCA_921999865.2 | 207 | Wellcome_MGP _v3 | Pacbio(2022) |
| | GCA_921999865.1 | 220 | Wellcome_MGP _v2 | Pacbio(2021) |
| | GCA_001632555.1 | 3893 | Wellcome_MGP _v1 | Illumina(2016) |
| | GCA_029237415.1 | 4400 | JAX_ Diverse Mouse | PacBio Sequel II(2023) |
| **C57BL/6J** | GCA_052575535.1 | 38 | NICHD/NIH | PacBio Sequel; Oxford Nanopore PromethION(2021) |
| **C57BL/6J** | GCA_964188535.1 | 237 | Wellcome_MGP_T2T_v1 | Pacbio, ONT(2024) |
| **GRCm38/p6** | GCA_000001635.8 | 239 | GRC | Sanger Sequencing + Illumina(2017) |
| **GRCm39** | GCA_000001635.9 | 101 | GRC | PacBio RS II + Sequel II(2020) |
| **T2T.mhaESC.v1.0** | GCA_050437135.1 | 20 | Westlake University | PacBio Sequel; Oxford Nanopore PromethION(2025) |

Genome assemblies of the 18 *Mus musculus* strains and the *Mus spretus* strain SPRET/EiJ used to find TR and IG novel alleles. These include accession numbers for the assemblies, the total number of scaffolds, the name of the assembly project, and the sequencing platform (year of release). The assemblies were collected from the NCBI GenBank assembly database (accession numbers GCA).

**Table S3. Count of validated TR alleles across mouse strains (*Mus musculus* and *Mus spretus*)**

| Strain | Count | Strain | Count |
|---|---|---|---|
| **C57BL/6J** | 138 | **NZW** | 2 |
| **BALB/c** | 115 | **SJL** | 2 |
| **129/SvJ** | 91 | **A/J** | 1 |
| **B10.D2-H2dm1** | 62 | **B10.AxAKR** | 1 |
| **C57BL/6** | 41 | **B10.BR** | 1 |
| **B10.A** | 37 | **B10.S(9R)** | 1 |
| **NOD/SCID** | 13 | **BALB/cx129(F1)** | 1 |
| **DBA/2** | 11 | **BALB/cxC56BL/6(F1)** | 1 |
| **C57BL/10** | 9 | **BALB/cxC57BL/6(F1)** | 1 |
| **SWRxNZB(F1)** | 6 | **C3H** | 1 |
| **Std:ddY** | 6 | **C56BL/6xDBA/2(F1)** | 1 |
| **AKR** | 5 | **C57BL/6xDBA/2** | 1 |
| **C57BL/Ka** | 5 | **C57BL/6xDBA/2(F1)** | 1 |
| **L-I** | 4 | **CBA** | 1 |
| **SWR/J** | 4 | **CI27** | 1 |
| **B10.PL** | 2 | **CzechII** | 1 |
| **B10.S/9R** | 2 | **ER34** | 1 |
| **BALB/cJ** | 2 | **FVB/N** | 1 |
| **BALB/cnu/nu** | 2 | **PLxSJL(F1)** | 1 |
| **CBA/J** | 2 | **PWK** | 1 |
| **NOD** | 2 | **SJL/J** | 1 |

Strains of mouse that the validated TR alleles were derived from. The numbers represent the number of sequences in support of the validated alleles for each strain of *Mus musculus*. The information was extracted from IMGT/GENE-DB (program version 3.1.43, 13 October 2025).

**Table S4. Count of validated IG alleles across mouse strains (*Mus musculus* and *Mus spretus*)**

| Strain | Count | Strain | Count |
|---|---|---|---|
| **C57BL/6** | 348 | **CZECHII/Ei** | 2 |
| **DBA/2J** | 233 | **MAI** | 2 |
| **BALB/cJ** | 195 | **NZB** | 2 |
| **129/Sv** | 130 | **PERU** | 2 |
| **BALB/c** | 126 | **129/sv** | 1 |
| **C57BL/6J** | 84 | **129S1/SvImJ** | 1 |
| **C3H** | 31 | **CB.20** | 1 |
| **A/J** | 18 | **CE/J** | 1 |
| **MRL/lpr** | 8 | **I/St** | 1 |
| **C58** | 5 | **MOLF/Ei** | 1 |
| **MBK** | 4 | **MRL** | 1 |
| **AKR** | 3 | **NFS** | 1 |
| **BALB.K** | 3 | **NZB/BINJ** | 1 |
| **C57BL/10** | 3 | **O20/A** | 1 |
| **NOD/SCID** | 3 | **PERA** | 1 |
| **PWK** | 3 | **SJL** | 1 |
| **CAST/Ei** | 2 | **SK** | 1 |

Strains of mouse that the validated IG alleles were derived from. The numbers represent the number of sequences in support of the validated alleles for each strain of *Mus musculus*. The information was extracted from IMGT/GENE-DB (program version 3.1.43, 13 October 2025).

**Table S5. Number of novel TR alleles identified in reference genomes and across mouse strains.**

(A)

| Strain | TCRD | TCRJ | TCRV | Total |
| --- | --- | --- | --- | --- |
| **GRCm38.p6** | 0 | 1* | 0 | 1 |
| **GRCm39** | 0 | 0 | 0 | 0 |
| **T2T_mhaESC_v1.0** | 0 | 1 | 0 | 1 |

(B)

| Strain | TCRD | TCRJ | TCRV | Total |
| --- | --- | --- | --- | --- |
| **129S1/SvImJ** | 0 | 15 | 1 | 16 |
| **B10.RIII** | 0 | 0 | 0 | 0 |
| **BALB/cJ** | 0 | 15 | 0 | 15 |
| **C3H_HeJ** | 0 | 15 | 0 | 15 |
| **C57BL/6J** | 0 | 0 | 0 | 0 |
| **DBA/2J** | 0 | 14 | 68 | 82 |
| **JF1/Msf (J replaced)** | 1 | 5 | 77 | 83 |
| **NOD/SCID** | 0 | 14 | 30 | 44 |
| **NOD/ShiLtJ** | 0 | 14 | 22 | 36 |

(C)

| Strain | TCRD | TCRJ | TCRV | Total |
| --- | --- | --- | --- | --- |
| **129S1/SvImJ** | 0 | 15 | 10 | 25 |
| **AKR/J** | 0 | 15 | 13 | 28 |
| **A/J** | 0 | 15 | 6 | 21 |
| **BALB/cJ** | 0 | 15 | 11 | 26 |
| **C3H/HeJ** | 0 | 15 | 8 | 23 |
| **C57BL/6NJ** | 0 | 0 | 7 | 7 |
| **CAST/EiJ** | 1 | 23 | 82 | 106 |
| **CBA/J** | 0 | 15 | 10 | 25 |
| **DBA/2J** | 0 | 14 | 25 | 39 |
| **FVB/NJ** | 0 | 16 | 31 | 47 |
| **JF1/MsJ** | 1 | 5 | 77 | 83 |
| **LP/J** | 0 | 15 | 13 | 28 |
| **NOD/ShiLtJ** | 0 | 14 | 24 | 38 |
| **NZO/HiLtJ** | 0 | 15 | 17 | 32 |
| **PWK/PhJ** | 0 | 17 | 38 | 55 |

| | | | | |
|---|---|---|---|---|
| **SPRET/EiJ** | 0 | 44 | 101 | 145 |
| **WSB/EiJ** | 1 | 15 | 42 | 58 |

Novel TCR alleles found for different reference genomes and mouse strains. The numbers have been subdivided based on gene segments (TCRD, TCRJ, and TCRV), where the total number gives the summation of the three columns. This table consists of three sections: (A) three reference genome assemblies (GRCm38.p6, GRCm39, and T2T_mhaESC_v1.0); (B) nine different inbred strains that are frequently cited in the literature (NTUCM); and (C) seventeen Mouse Genomes Project reference strains (Wellcome Sanger Institute). Each row indicates one instance of an allele within a strain assembly (1,079 rows in total); those alleles which occur in more than one strain thus appear in more than one row. This data set includes 703 novel TR alleles: 538 found in the 18 *Mus musculus* strains (Figure 4) and 165 found only in the *Mus spretus* strain SPRET/EiJ.

**Table S6. Number of novel IG alleles identified in reference genomes and across mouse strains.**

(A)

| Strain | IGHV | IGKV | IGLV | Total |
|---|---|---|---|---|
| **GRCm38.p6** | 1* | 0 | 1+5* | 7 |
| **GRCm39** | 0 | 0 | 3 | 3 |
| **T2T_mhaESC_v1.0** | 0 | 0 | 4 | 4 |

(B)

| Strain | IGHV | IGKV | IGLV | Total |
|---|---|---|---|---|
| **129S1/SvImJ** | 1 | 0 | 55 | 56 |
| **B10.RIII** | 0 | 0 | 5 | 5 |
| **BALB/cJ** | 1 | 0 | 37 | 38 |
| **C3H/HeJ** | 3 | 0 | 153 | 156 |
| **C57BL/6J** | 0 | 0 | 3 | 3 |
| **DBA/2J** | 1 | 0 | 6 | 7 |
| **JF1/Msf (J replaced)** | 3 | 4 | 275 | 282 |
| **NOD/SCID** | 0 | 0 | 159 | 159 |
| **NOD/ShiLtJ** | 0 | 0 | 161 | 161 |

(C)

| Strain | IGHV | IGKV | IGLV | Total |
|---|---|---|---|---|
| **129S1/SvImJ** | 0 | 0 | 18 | 18 |
| **AKR/J** | 3 | 0 | 212 | 215 |
| **A/J** | 2 | 0 | 92 | 94 |
| **BALB/cJ** | 1 | 0 | 22 | 23 |
| **C3H/HeJ** | 3 | 0 | 127 | 130 |
| **C57BL/6NJ** | 0 | 0 | 20 | 20 |
| **CAST/EiJ** | 1 | 5 | 248 | 254 |
| **CBA/J** | 2 | 0 | 116 | 118 |
| **DBA/2J** | 1 | 0 | 18 | 19 |
| **FVB/NJ** | 3 | 0 | 92 | 95 |
| **JF1/MsJ** | 3 | 4 | 275 | 282 |
| **LP/J** | 0 | 0 | 13 | 13 |
| **NOD/ShiLtJ** | 0 | 0 | 127 | 127 |
| **NZO/HiLtJ** | 2 | 0 | 160 | 162 |
| **PWK/PhJ** | 2 | 3 | 225 | 230 |

| | | | | |
|---|---|---|---|---|
| **SPRET/EiJ** | 4 | 2 | 217 | 223 |
| **WSB/EiJ** | 2 | 3 | 127 | 132 |

Numbers of BCR alleles found in the reference genomes and mouse strains. This table shows the numbers sorted by the gene segments (IGHV, IGKV, and IGLV), while the Total column shows the sum of the numbers from all three gene segments. The table consists of three sections: (A) reference genome assemblies (GRCm38.p6, GRCm39, and T2T_mhaESC_v1.0); (B) nine commonly used inbred strains (NTUCM); (C) seventeen Mouse Genomes Project reference strains (Wellcome Sanger Institute). Each row indicates one instance of an allele within a strain assembly (2,976 rows in total); those alleles which occur in more than one strain thus appear in more than one row. This data set includes 2,231 novel IG alleles: 2,037 found in the 18 *Mus musculus* strains (Figure 4) and 194 found only in the *Mus spretus* strain SPRET/EiJ.

**Table S7. Number of novel TR L-PART1 alleles identified in reference genomes and across mouse strains.**

| Strain | TRAV | TRBV | TRGV | TRDV |
|---|---|---|---|---|
| **129S1/SvImJ** | 7 | 0 | 0 | 0 |
| **AKR/J** | 1 | 0 | 2 | 0 |
| **A/J** | 3 | 0 | 0 | 0 |
| **B10.RIII** | 1 | 0 | 0 | 1 |
| **BALB/cJ** | 1 | 0 | 0 | 0 |
| **C3H/HeJ** | 7 | 0 | 0 | 0 |
| **C57BL/6J** | 1 | 0 | 0 | 1 |
| **C57BL/6NJ** | 2 | 0 | 0 | 1 |
| **CAST/EiJ** | 8 | 11 | 2 | 1 |
| **CBA/J** | 1 | 0 | 0 | 0 |
| **DBA/2J** | 12 | 0 | 0 | 0 |
| **FVB/NJ** | 9 | 1 | 0 | 0 |
| **GRCm38/p6** | 2 | 0 | 0 | 1 |
| **GRCm39** | 1 | 0 | 0 | 1 |
| **JF1/MsJ** | 11 | 4 | 2 | 3 |
| **LP/J** | 1 | 0 | 2 | 0 |
| **NOD/SCID** | 8 | 0 | 0 | 0 |
| **NOD/ShiLtJ** | 10 | 0 | 0 | 0 |
| **NZO/HiLtJ** | 2 | 0 | 0 | 0 |
| **PWK/PhJ** | 6 | 6 | 3 | 0 |
| **SPRET/EiJ** | 30 | 9 | 4 | 2 |
| **T2T_mhaESC_v1_0** | 1 | 0 | 0 | 1 |
| **WSB/EiJ** | 12 | 5 | 0 | 0 |

Number of novel TR L-PART1 (leader peptide part 1) alleles found in reference genomes and in mouse strains. Numbers are organized according to gene region (TRAV, TRBV, TRGV, TRDV) for each of the mouse strains. The mouse strains used for this analysis are organized alphabetically and include both the reference genome versions (GRCm38.p6, GRCm39, T2T_mhaESC_v1.0).

**Table S8. Number of novel IG L-PART1 alleles identified in reference genomes and across mouse strains.**

| Strain | IGHV | IGKV | IGLV | Total |
|---|---|---|---|---|
| **129S1/SvImJ** | 31 | 12 | 0 | 43 |
| **AKR/J** | 46 | 38 | 0 | 84 |
| **A/J** | 42 | 11 | 0 | 53 |
| **B10.RIII** | 5 | 7 | 0 | 12 |
| **BALB/cJ** | 27 | 11 | 0 | 38 |
| **C3H/HeJ** | 48 | 12 | 0 | 60 |
| **C57BL/6J** | 4 | 7 | 0 | 11 |
| **C57BL/6NJ** | 16 | 11 | 0 | 27 |
| **CAST/EiJ** | 54 | 67 | 0 | 121 |
| **CBA/J** | 47 | 8 | 0 | 55 |
| **DBA/2J** | 9 | 11 | 0 | 20 |
| **FVB/NJ** | 28 | 5 | 0 | 33 |
| **GRCm38/p6** | 7 | 7 | 0 | 14 |
| **GRCm39** | 4 | 7 | 0 | 11 |
| **JF1/MsJ** | 27 | 52 | 0 | 79 |
| **LP/J** | 5 | 8 | 0 | 13 |
| **NOD/SCID** | 4 | 52 | 0 | 56 |
| **NOD/ShiLtJ** | 9 | 55 | 0 | 64 |
| **NZO/HiLtJ** | 51 | 26 | 0 | 77 |
| **PWK/PhJ** | 60 | 60 | 0 | 120 |
| **SPRET/EiJ** | 28 | 56 | 1 | 85 |
| **T2T_mhaESC_v1_0** | 4 | 10 | 0 | 14 |
| **WSB/EiJ** | 13 | 63 | 1 | 77 |

Number of novel IG L-PART1 (leader peptide part 1) alleles found among reference genome and mouse strains. This is done according to the number of gene segments for each strain. Strains are arranged alphabetically and comprise the reference genomes as well as the mouse strains used in this study (e.g. GRCm38.p6, GRCm39, T2T_mhaESC_v1.0).

**Table S9. Number of novel TR L-PART1+INTRON alleles identified in reference genomes and across mouse strains.**

| Strain | TRAV | TRBV | TRGV | TRDV |
|---|---|---|---|---|
| **129S1/SvImJ** | 28 | 5 | 1 | 0 |
| **AKR/J** | 14 | 5 | 6 | 0 |
| **A/J** | 23 | 6 | 1 | 0 |
| **B10.RIII** | 6 | 5 | 0 | 2 |
| **BALB/cJ** | 18 | 5 | 1 | 1 |
| **C3H/HeJ** | 24 | 5 | 0 | 0 |
| **C57BL/6J** | 9 | 4 | 0 | 2 |
| **C57BL/6NJ** | 34 | 5 | 0 | 2 |
| **CAST/EiJ** | 41 | 20 | 5 | 4 |
| **CBA/J** | 11 | 5 | 0 | 0 |
| **DBA/2J** | 58 | 5 | 1 | 0 |
| **FVB/NJ** | 34 | 5 | 1 | 0 |
| **GRCm38/p6** | 11 | 4 | 0 | 2 |
| **GRCm39** | 7 | 4 | 0 | 2 |
| **JF1/MsJ** | 44 | 17 | 6 | 4 |
| **LP/J** | 12 | 5 | 6 | 0 |
| **NOD/SCID** | 33 | 4 | 0 | 0 |
| **NOD/ShiLtJ** | 41 | 5 | 0 | 0 |
| **NZO/HiLtJ** | 20 | 5 | 0 | 0 |
| **PWK/PhJ** | 29 | 19 | 6 | 0 |
| **SPRET/EiJ** | 60 | 20 | 6 | 4 |
| **T2T_mhaESC_v1_0** | 8 | 4 | 0 | 2 |
| **WSB/EiJ** | 47 | 15 | 1 | 1 |

Number of novel TR L-PART1+INTRON (leader peptide part 1 plus intron) alleles discovered in reference genomes and mouse strains, categorized according to gene region (TRAV, TRBV, TRGV, and TRDV). Wild-derived strains tended to have the largest number of novel alleles, with the *Mus spretus* strain SPRET/EiJ having the largest number of TRAV alleles (60), followed by DBA/2J (58), WSB/EiJ (47), and JF1/MsJ (44), as well as the highest number of TRBV alleles (20 each). On the other hand, the reference genome assembly had relatively low numbers of novel alleles, due to its close association with the conventional C57BL/6 reference strain.

**Table S10. Number of novel IG L-PART1+INTRON alleles identified in reference genomes and across mouse strains.**

| Strain | IGHV | IGKV | IGLV | Total |
|---|---|---|---|---|
| **129S1/SvImJ** | 66 | 45 | 1 | 112 |
| **AKR/J** | 130 | 92 | 1 | 223 |
| **A/J** | 127 | 42 | 1 | 170 |
| **B10.RIII** | 14 | 32 | 1 | 47 |
| **BALB/cJ** | 61 | 43 | 1 | 105 |
| **C3H/HeJ** | 133 | 47 | 1 | 181 |
| **C57BL/6J** | 12 | 31 | 1 | 44 |
| **C57BL/6NJ** | 44 | 47 | 1 | 92 |
| **CAST/EiJ** | 144 | 129 | 2 | 275 |
| **CBA/J** | 131 | 37 | 1 | 169 |
| **DBA/2J** | 28 | 45 | 1 | 74 |
| **FVB/NJ** | 126 | 40 | 1 | 167 |
| **GRCm38/p6** | 12 | 30 | 1 | 43 |
| **GRCm39** | 11 | 30 | 1 | 42 |
| **JF1/MsJ** | 72 | 109 | 1 | 182 |
| **LP/J** | 14 | 40 | 1 | 55 |
| **NOD/SCID** | 12 | 109 | 1 | 122 |
| **NOD/ShiLtJ** | 28 | 110 | 1 | 139 |
| **NZO/HiLtJ** | 137 | 68 | 1 | 206 |
| **PWK/PhJ** | 148 | 129 | 1 | 278 |
| **SPRET/EiJ** | 92 | 120 | 2 | 214 |
| **T2T_mhaESC_v1_0** | 12 | 32 | 1 | 45 |
| **WSB/EiJ** | 45 | 120 | 3 | 168 |

Number of novel IG L-PART1+INTRON (leader peptide part 1 plus intron) alleles found in reference genomes and mouse strains, classified according to the gene segment (IGHV, IGKV, and IGLV), with the Total column showing the summation of the number of alleles across the three segments. Novel alleles were most abundant in PWK/PhJ (274 alleles in total), AKR/J (223 alleles), NZO/HiLtJ (200 alleles), SPRET/EiJ (*Mus spretus*; 191 alleles), and JF1/MsJ (182 alleles), with most novel alleles being from the IGHV and IGKV segments but very few from IGLV (usually between 0–2 alleles per strain).

**Table S11. Number of novel TR C-REGION exon alleles identified in reference genomes and across mouse strains.**

| Strain | TRAC | TRBC | TRGC | TRDC |
| --- | --- | --- | --- | --- |
| **129S1/SvImJ** | 0 | 1 | 0 | 0 |
| **AKR/J** | 0 | 2 | 7 | 0 |
| **A/J** | 0 | 0 | 0 | 0 |
| **B10.RIII** | 0 | 0 | 0 | 0 |
| **BALB/cJ** | 0 | 1 | 0 | 0 |
| **C3H/HeJ** | 0 | 0 | 0 | 0 |
| **C57BL/6J** | 0 | 0 | 0 | 0 |
| **C57BL/6NJ** | 0 | 1 | 0 | 0 |
| **CAST/EiJ** | 0 | 2 | 7 | 1 |
| **CBA/J** | 0 | 1 | 0 | 0 |
| **DBA/2J** | 0 | 0 | 1 | 0 |
| **FVB/NJ** | 0 | 1 | 0 | 0 |
| **GRCm38/p6** | 0 | 0 | 0 | 0 |
| **GRCm39** | 0 | 0 | 0 | 0 |
| **JF1/MsJ** | 0 | 2 | 6 | 0 |
| **LP/J** | 0 | 0 | 7 | 0 |
| **NOD/SCID** | 0 | 0 | 0 | 0 |
| **NOD/ShiLtJ** | 0 | 0 | 0 | 0 |
| **NZO/HiLtJ** | 0 | 1 | 1 | 0 |
| **PWK/PhJ** | 0 | 2 | 7 | 0 |
| **SPRET/EiJ** | 1 | 4 | 9 | 1 |
| **T2T_mhaESC_v1_0** | 0 | 0 | 0 | 0 |
| **WSB/EiJ** | 0 | 1 | 1 | 1 |

Number of novel TR C-REGION exon alleles found in reference genome sequences and mouse strains according to gene segments (TRAC, TRBC, TRGC, and TRDC). The mouse strains are alphabetically ordered and comprise reference genome sequence assemblies (GRCm38.p6, GRCm39, and T2T_mhaESC_v1.0), along with individual mouse strains investigated in this work. There were 7 alleles for TRGC segment in AKR/J, CAST/EiJ, LP/J, PWK/PhJ, and 9 in the *Mus spretus* strain SPRET/EiJ, where the maximum number of TRBC alleles could be observed as well.

**Table S12. Number of novel IG C-REGION exon alleles identified in reference genomes and across mouse strains.**

| Strain | IGHC | IGKC | IGLC | Total |
| --- | --- | --- | --- | --- |
| **129S1/SvImJ** | 0 | 1 | 0 | 1 |
| **AKR/J** | 8 | 1 | 0 | 9 |
| **A/J** | 12 | 1 | 0 | 13 |
| **B10.RIII** | 0 | 1 | 0 | 1 |
| **BALB/cJ** | 0 | 1 | 0 | 1 |
| **C3H/HeJ** | 3 | 1 | 0 | 4 |
| **C57BL/6J** | 0 | 1 | 0 | 1 |
| **C57BL/6NJ** | 0 | 1 | 0 | 1 |
| **CAST/EiJ** | 21 | 1 | 3 | 25 |
| **CBA/J** | 3 | 1 | 0 | 4 |
| **DBA/2J** | 0 | 1 | 0 | 1 |
| **FVB/NJ** | 7 | 1 | 1 | 9 |
| **GRCm38/p6** | 0 | 1 | 1 | 2 |
| **GRCm39** | 0 | 1 | 0 | 1 |
| **JF1/MsJ** | 14 | 1 | 2 | 17 |
| **LP/J** | 0 | 1 | 0 | 1 |
| **NOD/SCID** | 0 | 1 | 0 | 1 |
| **NOD/ShiLtJ** | 0 | 1 | 0 | 1 |
| **NZO/HiLtJ** | 8 | 1 | 0 | 9 |
| **PWK/PhJ** | 22 | 1 | 3 | 26 |
| **SPRET/EiJ** | 24 | 1 | 2 | 27 |
| **T2T_mhaESC_v1_0** | 0 | 1 | 0 | 1 |
| **WSB/EiJ** | 15 | 1 | 2 | 18 |

Number of novel IG C-REGION (constant region) exon alleles in the reference genomes and mouse strains, segregated according to the gene segment (IGHC, IGKC, and IGLC). The list of strains includes alphabetical order listing of reference genome assemblies (GRCm38.p6, GRCm39, and T2T_mhaESC_v1.0) and specific mouse strains used in this work. Novel alleles were almost exclusively derived from IGHC segment and were abundant only among wild derived and divergent strains. Most strains had only one IGKC novel allele, while IGLC novel alleles were extremely rare.
